# Fastest known bacterium powers emergent collective motility with internal respiratory membranes

**DOI:** 10.64898/2026.11.30.770408

**Authors:** George A. Schaible, Erik Beahrs, Dinesh Natesan, Gitta Szabó, Fridtjof Brauns, Tyler Lee, Jean-Pierre Elise, Danielle M. Jorgens, Ousmane Kodio, Olivier Gros, Tanja Woyke, Jean-Marie Volland

## Abstract

Most swimming bacteria move at 0.01 to 0.1 mm per second. We report the cultivation and characterization of *Candidatus* Thiovulum citatum ST-3, a sulfur-oxidizing bacterium that averages 1.2 mm per second and peaks near 1.9 mm per second, making it the fastest swimming bacterium yet described. ST-3 is the first *Thiovulum* sustained in enrichment culture on defined media since the organism was first described more than 240 years ago. Cells integrate aerotaxis, negative phototaxis, and gravitaxis, allowing populations to self-organize into complex collective structures that reshape the local oxic-anoxic interface and increase access to oxygen. Despite a compact 2.0 Mbp genome, ST-3 builds intracytoplasmic membranes that carry ATP synthase and expand its respiratory surface nearly fivefold, making it functionally convergent with mitochondrial cristae.

**One-sentence summary:** A newly cultivated sulfur bacterium with a small genome swims at 1.2 mm per second and builds mitochondria-like membranes.

## Introduction

Bacterial motility in aqueous environments occurs at low Reynolds numbers, where viscous forces dominate over inertia and cells must continuously propel themselves to move (*1*). These physical constraints shape bacterial dispersal across diverse ecosystems, from the colonization of blood and urine by motile pathogens (*2*) to migration through sediments and the water column (*3*). Most flagellated bacteria swim at speeds below 100 µm s^-1^ (*4*), limited in part by the hydrodynamic demands of flagellar propulsion and the amount of energy available to power it. Because the flagellar motor is driven by ions flowing down the electrochemical gradient across the cytoplasmic membrane (*5*), bacteria that sustain much higher swimming speeds must pump ions back across that membrane at a far greater rate. Such high speeds are exceptional among bacteria, and how the cells that achieve them sustain the required rate of ion pumping remains an open question.

Among the fastest swimming bacteria is the sulfur-oxidizing *Thiovulum*, a member of the phylum Campylobacterota (Note S1). The previously described *Thiovulum majus* was measured swimming at average speeds of up to 615 µm s^-1^, roughly ten times the maximum speed of *Escherichia coli* and faster than any measured archaeon (*6, 7*), making it the fastest known bacterium at that time. In addition to its swimming speed, *Thiovulum* is unusual in its ultrastructure. Early transmission electron microscopy of *Thiovulum* species revealed intracytoplasmic membranes (ICM) along with flagella distributed across the cell surface (*8–10*). Similar ICM systems in other bacteria serve defined bioenergetic roles such as housing the anammox reaction in Planctomycetota (*11*), photosynthesis in purple bacteria (*12*), and both photosynthetic and respiratory electron transport in cyanobacterial thylakoids (*13*). Yet in *Thiovulum* species, neither the molecular composition nor the physiological function of these membranes has been determined in the more than six decades since their initial description. Because the energy cost of flagellar propulsion increases quadratically with swimming speed, a tenfold increase in speed demands roughly a hundredfold increase in propulsive power (*14*). The uncharacterized internal membranes of *Thiovulum* may increase the surface area available for respiration and therefore represent a plausible but untested means of pumping ions at a rate beyond what the cell envelope alone could sustain, which could help explain how *Thiovulum* powers its ultrafast motility.

In nature, *Thiovulum* is found at oxic-anoxic interfaces above sulfidic sediments, where oxygen and sulfide overlap in a zone only about 50 µm thick (*15*). There, cells collect near 4 percent of atmospheric oxygen saturation and steer along oxygen gradients by adjusting a helical swimming path (*16, 17*). To date, oxygen is the only cue shown to influence *Thiovulum* swimming behavior. Light and gravity also provide directional cues in these vertically stratified habitats, but directed responses to light have been documented in only a few bacteria that do not use light for energy (*18, 19*), and orientation to gravity mainly in eukaryotic microorganisms (*20*). Whether either of these cues influences *Thiovulum* swimming behavior has remained unknown. At high cell densities, populations of *Thiovulum* cells self-organize into macroscopic structures called ‘veils’, in which cells tethered to a surface by mucus threads generate advective water flow that reshapes local chemical gradients (*21, 22*). Untethered and freely swimming cells were thought unable to generate such flow, because each cell moves only the water within about one body length of itself, and neighboring cells swimming in random directions cancel rather than reinforce one another (*21*). Whether untethered populations can organize collective structures at all, and if so by what means and at what scale, has remained unknown.

Since its first description in 1786, *Thiovulum* has drawn the interest of microbiologists and physicists for its unusual cell biology, exceptional swimming speed, and distinctive collective behavior (*23*), yet investigation of these properties has been hindered by the failure of repeated attempts to cultivate the organism in defined media (Note S1). Here we describe the first enrichment in defined medium of *Candidatus* Thiovulum citatum ST-3, a sulfur-oxidizing bacterium named for its exceptional swimming speed. ST-3 sustains average swimming speeds above 1.2 mm s^-1^, establishing it as the fastest swimming bacterium described to date. Combining electron microscopy and expansion microscopy with targeted immunostaining, we resolve a compartmentalized and polarized internal cell structure in which extensive ICM forms a folded respiratory surface populated with ATP synthase, indicating that these membranes are bioenergetically active. At the population scale, ST-3 cells integrate aerotaxis toward a preferred oxygen concentration, negative phototaxis away from light, and gravitaxis resulting from a bottom-heavy distribution of cellular mass. The population of cells self-organize into dynamic veils and plumes at oxic-anoxic interfaces where these collective structures fold the interface itself, enlarging its area and potentially increasing the access of the population to oxygen. ST-3 shows that a compact bacterial genome of 2.0 Mbp can support structural, energetic, and behavioral complexity previously thought to require large genomes and organelles, extending the recognized limits of cellular complexity in bacteria.

## Results and Discussion

### *Candidatus* Thiovulum citatum ST-3 is the fastest known bacterium

*Candidatus* Thiovulum citatum ST-3 was enriched from sulfidic marine sediments of the University of California, Santa Barbara campus lagoon (Fig. S1) using a four-step strategy exploiting its swimming speed, aerotaxis, and gravitaxis to separate it from the surrounding sediment community (Fig. S2, S3, Note S2). A genome-guided artificial seawater medium has sustained ST-3 for nearly two years as a stable, non-axenic enrichment with six co-occurring bacterial species, in which ST-3 accounts for 11 percent of genome copies in metagenomic reads (Note S2, Table S1). The same strain has remained present throughout cultivation, verified by a species-specific fluorescence *in situ* hybridization probe (Note S2, Fig. S4), making this the first sustained *Thiovulum* enrichment culture on defined media since the organism was first described more than 240 years ago (*23*). Cells were also revived after cryopreservation, providing a route to long-term storage of an organism that has otherwise resisted cultivation for centuries. PacBio HiFi sequencing resolved a single circular chromosome of 2.0 Mbp encoding 1,938 genes (Fig. S5, Table S2) and placed ST-3 within the genus *Thiovulum*, closest to a single-cell genome assembly from Elkhorn Slough, California (*24*), with which it shares 99.2 percent average nucleotide identity (Fig. S6 and S7). We propose the name *Candidatus* Thiovulum citatum for this species, from the Latin *citatus*, meaning swift. ST-3 cells are ovoid and contain intracellular sulfur granules that give its veils their white appearance (Fig. S8, S9). The availability of ST-3 in culture now provides direct experimental access to its ultrastructure and behavior across scales.

To quantify the swimming performance of ST-3, we recorded the trajectories of individual cells using video microscopy. Cells sustained an average swimming speed of 1,209 µm s^-1^ with a median of 1,219 µm s^-1^ (n = 277 tracks) and an individual track reaching a maximum speed of 1,861 µm s^-1^ (Fig. 1, S10, Table S3, Video S1). For an ovoid cell averaging 13 µm in length (Fig. S11), these speeds correspond to roughly 93 body lengths per second on average and approach 143 body lengths per second at peak, far exceeding the roughly 30 body lengths per second of *E. coli* (*7*). In absolute terms, the average and peak speeds of ST-3 surpass both the highest mean speed of 615 µm s^-1^ reported for *T. majus* (*6*) and 1,000 µm s⁻¹ reported for *Candidatus* Ovobacter propellens, a putative bacterium for which no molecular data are available to confirm its classification (*25*). This establishes ST-3, to our knowledge, as the fastest swimming bacterium yet described.

**Fig. 1.**
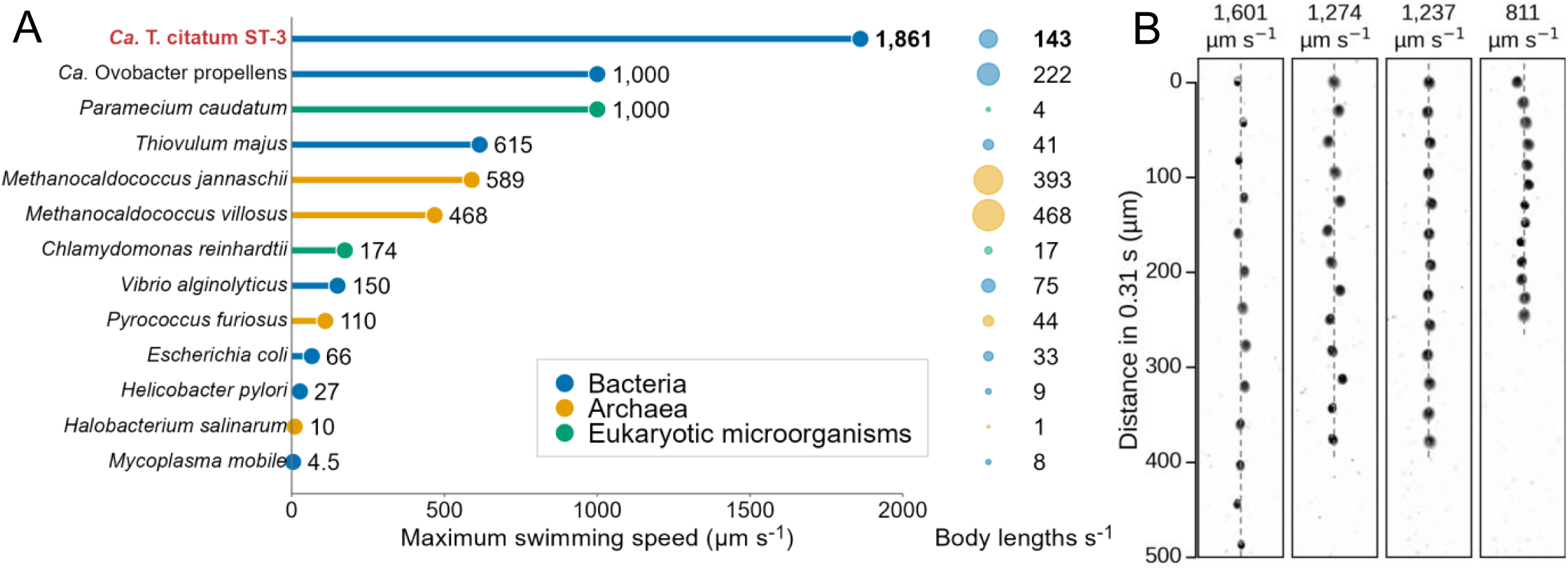
Swimming speed of *Ca*. T. citatum ST-3 relative to other motile microorganisms. (**A**) Maximum reported swimming speeds of ST-3 (this study, red) and of representative bacteria, archaea, and eukaryotic microorganisms, colored by group. The value for ST-3 is the fastest instantaneous speed recorded in a single track (Table S3, Video S1). Bubbles at right show body lengths per second, with area proportional to the value. Sources for speeds in Materials and Methods. (**B**) Successive positions of four swimming ST-3 cells, each shown as 13 consecutive video frames 25.5 ms apart (0.31 s). Columns are aligned for the first position of each cell. Values above the columns are the mean speed over the frames shown. Each cells helical movement can be observed as its deviation from the vertical dashed line. The fastest cell (1,601 µm s^-1^) is from the track that yielded the 1,861 µm s^-1^ in (**A**).

ST-3 swims along helical trajectories (Fig. 1B), as previously observed in *T. majus*, which adjusts its velocity by changing the pitch, radius, and tangential speed of the helix (*16*). Rather than reorienting through discrete runs and tumbles, *Thiovulum* steers continuously by bending its helical path toward or away from a stimulus, a form of navigation termed helical klinotaxis (*17*). To our knowledge, *Thiovulum* remains the only bacterial example of helical klinotaxis, a navigation strategy observed predominantly in eukaryotic microorganisms (*3, 17, 26*).

The genome offers little explanation for the speed of ST-3. Annotation indicates a conventional flagellar gene complement, comprising the structural, motor, and chemotaxis arrays with no additional motility genes that might distinguish ST-3 from other motile Campylobacterota (Table S4), as was inferred from a single-cell genome of an uncultivated *Thiovulum* (*24*). These genes are dispersed around the chromosome rather than clustered in a single locus. The genome encodes MotA and MotB stator proteins together with the proton-translocating complex I (Nuo) and lacks the sodium-translocating equivalents (Table S4), indicating a proton-driven motor that draws on the same proton motive force used for ATP synthesis. This is notable, since many fast-swimming bacteria achieve high speeds with sodium-driven motors that rotate several times faster than proton-driven ones (*3*), including the giant symbiont *Candidatus* Epulopiscium viviparus, which swims at approximately 600 µm s^-1^ (*27*). Because a proton-driven motor is powered by the flow of protons across the membrane (*5*), the speed ST-3 can sustain depends on how rapidly respiration replaces the protons its flagellar motors consume. The motors also compete for these protons with ATP synthesis, so the total demand on the proton supply is high. An enlarged respiratory membrane would provide the proton-pumping capacity to meet this demand.

### Internal membranes expand the respiratory surface nearly fivefold

To test whether ST-3 maintains the expanded respiratory surface its motility appears to demand, we examined the cell using electron microscopy, expansion microscopy with targeted immunostaining, redox activity staining of live cells, and quantitative measurement of membrane surface area. Scanning electron microscopy (SEM) showed ovoid cells with flagella distributed across most of the surface and sparse or absent at the cell poles (Fig. 2A, Fig. S8). Transmission electron microscopy (TEM) revealed an extensive system of ICM occupying much of the cell interior (Fig. 2B), with chemosensory arrays along both the cell envelope and the ICM (Fig. S12). The cell is polarized, with dense sulfur granules clustered at one pole, here termed apical, and the ICM concentrated at the opposite basal pole. At higher magnification these membranes form invaginations and folds continuous with the inner membrane, an expansion of a single membrane into a complex internal geometry rather than a separate compartment (Fig. 2C). ICM were first observed in *Thiovulum* more than six decades ago (*8, 10*), but their three-dimensional architecture, molecular composition, and function were never determined.

**Fig. 2.**
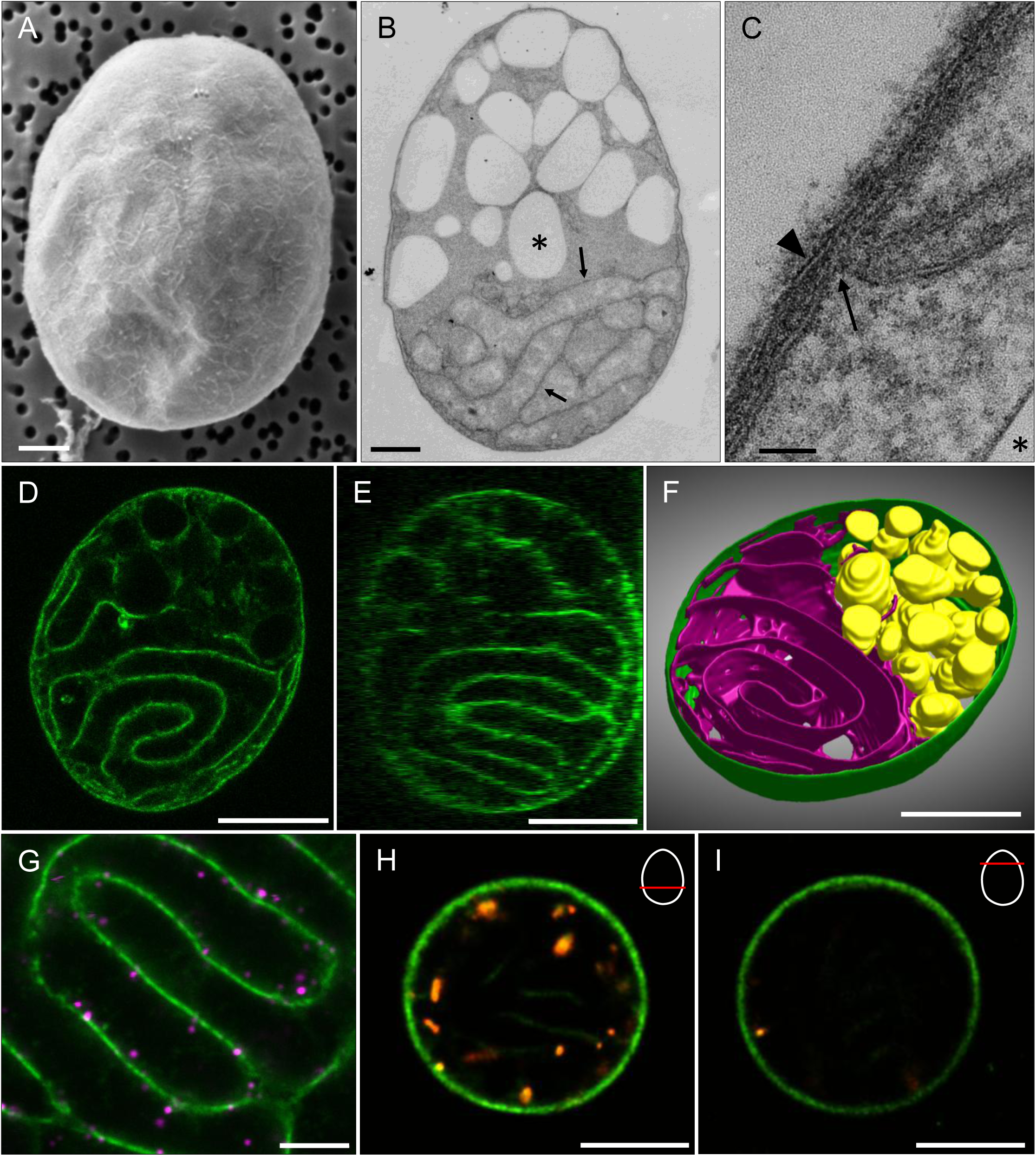
Ultrastructural organization of *Ca*. T. citatum ST-3. (**A**) Scanning electron micrograph of a cell with flagella across its surface. (**B**) Transmission electron micrograph of a 70 nm thin section, with sulfur granules (asterisk) at the apical pole and most of the intracytoplasmic membrane (ICM, arrows) at the opposite basal pole. (**C**) Thin section showing invagination of the inner membrane into the cytoplasm (arrow) beside a sulfur granule (asterisk), with the outer membrane (arrowhead) marked. (**D**) Expansion microscopy of a cell stained with the membrane dye FM 1-43FX. Voids at the apical pole are interpreted as sulfur granules. (**E**) Orthogonal view and (**F**) three-dimensional reconstruction of the same cell, showing envelope (green), ICM (magenta), and sulfur granules (yellow). (**G**) Immunolabeling of the F_1_F_o_ ATP synthase β subunit (magenta) on the ICM (green) of an expanded cell. (**H** and **I**) Reduction of the redox dye CTC (orange), reporting respiratory activity in unexpanded cells, with optical sections through the basal (**H**) and apical (**I**) poles, as marked on the schematics. Activity is concentrated at the basal pole. Green, membrane stain. Scale bars, 1 µm (**A** and **B**), 50 nm (**C**), 20 µm (**D** to **F**), 5 µm (**G** to **I**).

We resolved the three-dimensional architecture of the ICM using a hybrid expansion microscopy protocol that combines elements of Magnify and U-ExM protocols (*28, 29*). Cells stained with the membrane dye FM 1-43FX revealed an extensive network of folds and invaginations distributed throughout the cytoplasm (Fig. 2D, E), and three-dimensional reconstruction resolved the cell into three spatially distinct components, the outer envelope, the ICM, and the sulfur granules (observed as large areas devoid of dye), with the membranes filling much of the cell interior and the granules confined to the apical pole (Fig. 2F). The reconstruction showed that the ICM increases the total membrane area of the cell approximately 4.8-fold relative to the cell envelope alone, and approximately 5.7-fold in a dividing cell (Table S5, Fig. S13). For an average non-dividing cell modeled as a prolate ellipsoid 13 µm long and 11 µm wide (Fig. S11), with an envelope of roughly 430 µm^2^, a 4.8-fold increase corresponds to a total membrane area of approximately 2,000 µm^2^.

To determine whether these membranes are bioenergetically active, we applied the same expansion protocol with immunostaining against the beta subunit of F_1_F_o_ ATP synthase. ATP synthase localized in a dense, punctate distribution across the ICM (Fig. 2G, S14, and S15), in a pattern like those reported for *Bacillus subtilis* and *E. coli* (*30, 31*), indicating that these internal membranes carry the machinery for oxidative phosphorylation. We then tested for respiratory activity in live cells using the redox dye CTC (5-cyano-2,3-ditolyl tetrazolium chloride), whose reduction marks sites of respiratory electron transport. In live, unexpanded cells, CTC reduction was concentrated at the basal pole occupied by the ICM and was largely absent from the apical pole occupied by the sulfur granules (Fig. 2H, I, and Fig. S16), localizing respiratory activity to the ICM-rich pole of the cell. Ribosomes, labeled with an antibody against RpsB, were distributed throughout the cytoplasm and also observed along the ICM (Fig. S17). In unexpanded cells, the DNA was likewise found throughout the cytoplasm and confined between the layers of ICM (Fig. S18). Transcription and translation are therefore distributed across the cell rather than segregated from the respiratory membrane, so proteins destined for the ICM can be made in place rather than imported, as most must be in mitochondria. The ICM therefore partitions the cytoplasm, which holds the ribosomes and DNA, while itself forming a bioenergetic surface.

ICM serving specialized functions have been described in several bacterial lineages, including the anammoxosome of Planctomycetota (*32, 33*), the photosynthetic membranes of purple bacteria (*12, 34*), and cristae-like membranes in sulfate-reducing Desulfobacterota (*35*). Similarly, *Geobacter sulfurreducens* has been shown to expand its ICM in response to thermodynamically limiting conditions during anaerobic extracellular respiration, suggesting the development of ICM can occur on relatively short time scales (*36*). In nitrogen-fixing *Azotobacter vinelandii*, the area of ICM relative to the cytoplasmic membrane rises from about one half to three as oxygen supply increases, although the function of these membranes was not established (*37*). The closest parallel to ST-3 is the giant surgeonfish symbiont *Ca*. E. viviparus, in which high expression of ATP synthase and other integral membrane proteins has been proposed to drive growth of an extensive internal membrane system by a mechanism analogous to cristae formation (*27*). In *Ca*. T. citatum ST-3, ATP synthase and respiratory activity localize *in situ* to an ICM that enlarges the membrane surface nearly fivefold (Fig. 3), consistent with a membrane devoted to the general machinery of aerobic oxidative phosphorylation rather than to a single specialized process such as anaerobic ammonium oxidation or photosynthesis. The degree of enlargement is comparable to that of the mitochondrial inner membrane. The ICM of ST-3 alone carries nearly four times the area of the cell envelope (Table S5), and cristae carry roughly three times the area of the enclosing outer membrane in a modeled mitochondrion (*38*). Taken together, the ICM of ST-3 is functionally convergent with cristae in both respiratory function and surface amplification.

**Fig. 3.**
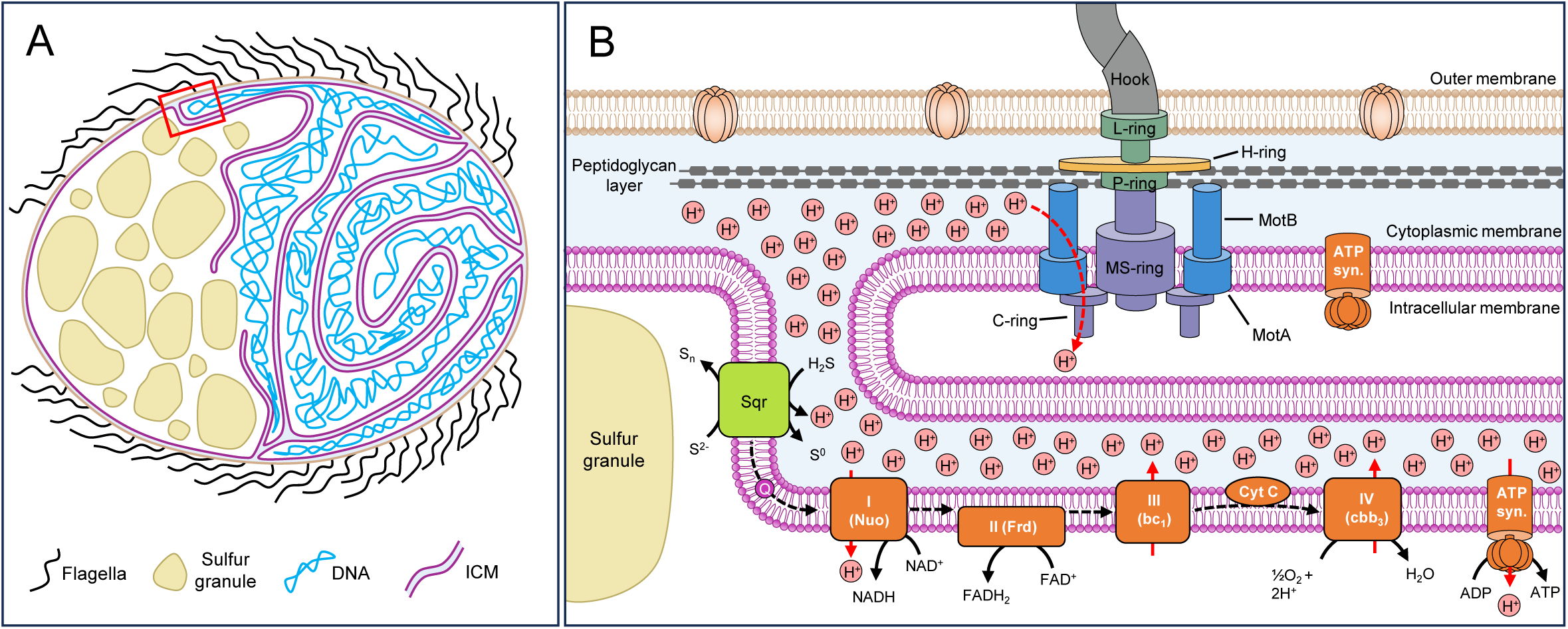
Bioenergetic organization of *Ca*. Thiovulum citatum ST-3. (**A**) Whole-cell schematic. Sulfur granules occupy one pole, and the intracytoplasmic membrane (ICM) and nucleoid (DNA) fill the interior toward the opposite pole. (**B**) Enlarged region of red box in (**A**) showing cell envelope, flagellar motor, and ICM. The ICM is continuous with the cytoplasmic membrane and enlarges the surface available for the respiratory chain. Sulfide:quinone oxidoreductase (Sqr) feeds electrons from sulfide into the chain, the bc_1_ and cbb_3_ complexes pump protons across the membrane, and the resulting proton motive force drives both ATP synthase and the flagellar motor, coupling respiration directly to motility. Arrows: red, protons; black, energy-conserving reactions.

### Increase in respiratory surface area supports ultrafast motility

To determine the power required to sustain swimming at 1.2 mm s^-1^, we estimated the cost of propulsion. At the low Reynolds numbers characteristic of ST-3 (Re approximately 0.015), viscous forces dominate and mechanical power scales quadratically with speed (*14*). The power needed to propel a cell of this size through seawater at 1.2 mm s^-1^ against Stokes drag is approximately 170 fW (Table S6). A self-propelled cell dissipates more than this power, because it must generate the propelling flow with its own surface, and for a near-spherical body the minimum dissipation is about twice the towing power, or roughly 340 fW (*39*). The metabolic cost is higher still, because a rotating flagellum converts only a small fraction of the work done by its motor into forward motion, about 2 percent in *E. coli* (*40*). At propulsion efficiencies of 2 to 10 percent, the flagellar motors of ST-3 must deliver 1.7 to 8.5 pW, more than the entire power budget of an average bacterial cell (*41*).

This power is delivered by an unusually large number of motors. Filaments 19 to 23 nm thick and 1 to 2 µm long, consistent with flagella, are visible on the cell surface in TEM and SEM images (Fig. S19). SEM counts give an average of 7 flagella per µm^2^ on dehydrated cells, whose surface area is about one third that of hydrated cells (Fig. S20, Table S7), corresponding to approximately 900 flagella per cell, or about 2 per µm^2^ of hydrated surface (Fig. S21). Each motor must therefore supply roughly 2 to 9 fW. An *E. coli* motor delivers at most about 1 fW, as estimated from its measured torque (*42*), and the high-torque motors of other Campylobacterota generate about three times that torque (*43*). At the upper efficiency of 10 percent, ST-3 would need between 600 and 1,700 motors. The approximately 900 flagella observed fall within this range, indicating that the large flagellar complement is likely needed to reach the observed speeds.

The metabolism of ST-3 supplies far more power than swimming consumes. ST-3 is a sulfur-based chemolithoautotroph whose genome encodes a complete reductive tricarboxylic acid (TCA) cycle and the oxidation of sulfide to sulfite (Note S3, Table S4, Fig. S22). Its enlarged respiratory membrane uses the electrons from sulfide to pump the protons that drive both ATP synthesis and motility (Fig. 3). To estimate the power available, we used an oxygen uptake rate of 2.6 x 10^-16^ mol per cell per second, estimated from the oxygen gradient above a veil of *Thiovulum* cells of similar size (*15*). Coupled to the oxidation of sulfide to sulfite, this uptake corresponds to approximately 90 pW per cell and an electron flux of roughly 6 x 10^8^ per second through the respiratory chain (Table S6). Because the rate depends on the density of cells in the veil, which was reported as a tenfold range (*15*), the available power lies between 45 and 450 pW (Table S6). Swimming accounts for only 2 to 9 percent of the power available. This output is more than 100-fold that of an average bacterial cell (Table 1), yet per unit of cell mass, close to 0.1 W per gram or 0.1 pW per µm^3^, it is typical of both bacteria and protists (*41*).

**Table 1.** Energy budget of *Ca*. T. citatum ST-3 compared with the average bacterium and average protist. Reference cells from Lane and Martin (2010). ST-3 values from Tables S5 and S6, at the central estimate of oxygen uptake. Single genome copy assumed for all three cells, which is an upper bound for ST-3. *Mitochondrial cristae alone relative to the outer membrane (Mannella et al., 2013); *E. coli* (Schavemaker and Lynch, 2022); *Paramecium* (Katsu-Kimura et al., 2009).

| Quantity | ST-3 | Average bacterium | Average protist |
|---|---|---|---|
| Metabolic power per cell (pW) | 90 | 0.49 | 2,290 |
| Power per gram of cell (W g<sup>-1</sup>) | 0.1 | 0.19 | 0.06 |
| Power per gene (fW) | 47 | 0.1 | 115 |
| Respiratory membrane area relative to cell envelope | 4.8 | 1 | ~3* |
| Percent power for swimming | 2 to 9 | 5 (*E. coli*) | 70 (*Paramecium*) |

Sustaining this rate in a large cell places a heavy demand on its membrane. Because the ratio of envelope area to cell volume falls with increasing size, a large cell must carry a far greater flux across each unit of envelope than a small bacterium to maintain the same mass-specific metabolic rate. With a volume of approximately 820 µm^3^ and an envelope of 430 µm^2^ (Table S6), ST-3 has a ratio of cell envelope to volume of about 0.5 µm^-1^, roughly an order of magnitude below that of a bacterium 1 to 2 µm in size. The ICM relieves this constraint. Distributed across the approximately 2,000 µm^2^ of envelope and ICM combined, the electron flux implied by the oxygen uptake is about 3 x 10^5^ electrons per µm^2^ per second, whereas the envelope alone would need to carry nearly five times that density. An enlarged respiratory membrane therefore allows a large bacterium to sustain a metabolic rate per unit of mass typical of much smaller cells.

ST-3 achieves this without the genomic cost of organelles. To house a respiratory surface as large as that of ST-3, a eukaryote would distribute it across many mitochondria, organelles whose assembly and function depend on roughly a thousand proteins, nearly all encoded in the nucleus (*44*). ST-3 instead elaborates a single membrane. In terms of power per gene, the proposed limit on genome complexity in bacteria (*41*), the estimate of 90 pW shared among 1,938 genes gives approximately 47 fW per gene, several hundred times the 0.1 fW of an average bacterium and within threefold of the 115 fW of an average protist. This value assumes a single genome copy and is an upper bound, because power per gene falls in proportion to ploidy and large bacteria are often highly polyploid (*41, 45, 46*). The ploidy of ST-3 is not yet known, so whether the enlarged membrane also raises the energy available to each gene remains to be determined.

### Collective motility drives emergent self-organization of ST-3 at oxic-anoxic interfaces

Bacterial collective motility is typically confined to surfaces, where coordinated groups move by flagellar swarming or pilus-driven twitching under cell-to-cell control (*47, 48*). The collective behavior of ST-3 is different, occurring not on a surface but within the water column, where coordinated movement resembles the flocking of animal groups such as bird murmurations and fish schools (*49*). In laboratory microcosms of reduced sulfidic sediment overlaid with oxygenated seawater, ST-3 populations self-organized into dynamic veils within minutes of homogenization (Video S2). These veils were untethered and reorganized continuously as the oxic-anoxic interface shifted, with coordinated movement persisting over the entire lifetime of a culture (8 days). ST-3 veils remained mobile throughout, and we found no evidence of the mucus threads by which *Thiovulum* cells anchor themselves in the stationary veils described previously (*21, 22*). To resolve the three-dimensional structure of the veil, we imaged whole cultures with a custom light-sheet macro-scope, using the redox indicator resazurin to mark the oxic-anoxic boundary (Fig. 4, Video S3). The veils of live ST-3 cultures had on average about three times the area of a flat surface spanning the same footprint (n = 3, Table S8). Two controls without veils, the co-occurring bacteria alone and killed ST-3, gave areas close to that of a flat surface, indicating that the excess area in live cultures reflects the folded veil rather than a segmentation artifact (Fig. S23, Table S8). This folding enlarges the area of contact between the population and oxygenated water roughly threefold, which may increase oxygen supply relative to a flat interface, although the flux was not measured. How folding of the oxic-anoxic interface arises from the interplay of collective swimming with oxygen transport and uptake remains to be determined.

**Fig. 4.**
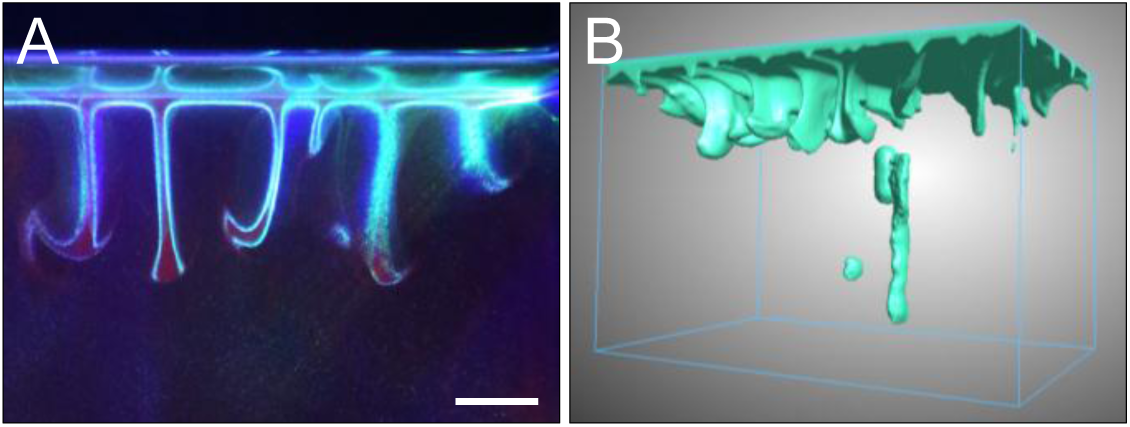
Emergent self-organization of *Ca*. T. citatum ST-3 at oxic-anoxic interfaces. (**A**) Single light-sheet plane through the surface of a culture, with cells illuminated by the scanning laser (bright lines) and oxidized resazurin marking oxic water (pink). Cells form a continuous layer beneath the air-water interface with descending plumes extending into the anoxic zone. Scale bar, 10 mm. (**B**) Three-dimensional reconstruction of the same incubation, segmented within the crop box used for surface-area measurement (blue outline, 60 x 100 x 60 mm).

Maintaining such a structure requires each cell to stay within a boundary that shifts continuously. Three cues, oxygen, light, and gravity, influence where cells position themselves. ST-3 responds to the first by aerotaxis. When oxygen was scavenged from fully oxygenated medium with sodium dithionite, homogeneously distributed cells gathered at the newly formed oxic-anoxic boundaries within seconds (Video S4), showing that the oxygen gradient itself triggers a collective behavior. Cells also localized at the oxic-anoxic boundary in established cultures (Video S5, S6). To test whether the veil determines the position of this boundary, an oxygen microsensor was placed 1 mm below the air-water interface and held stationary while the veil moved past it (n = 7 recordings). Oxygen rose whenever the veil vacated the region around the probe and fell below 10 percent atmospheric saturation within one minute of its return (Fig. 5A to C, Video S7, S8), into the range of low oxygen tensions preferred by *T. majus* (*16, 50*). Because oxygen diffuses across 1 mm of water within minutes, such low concentrations can persist only where oxygen is being consumed. The veil therefore establishes the oxic-anoxic boundary wherever it moves. Furthermore, in a separate experiment, the average swimming speed of ST-3 fell from 1,012 µm s^-1^ in air-saturated medium to 679 µm s^-1^ after oxygen was removed (Fig. S24, Table S9), similar to the slower swimming of *T. majus* under anoxia (*16*) and consistent with a lower proton motive force when respiration lacks its electron acceptor. Aerotaxis therefore positions cells where the electron acceptor supporting their motility is available.

**Fig. 5.**
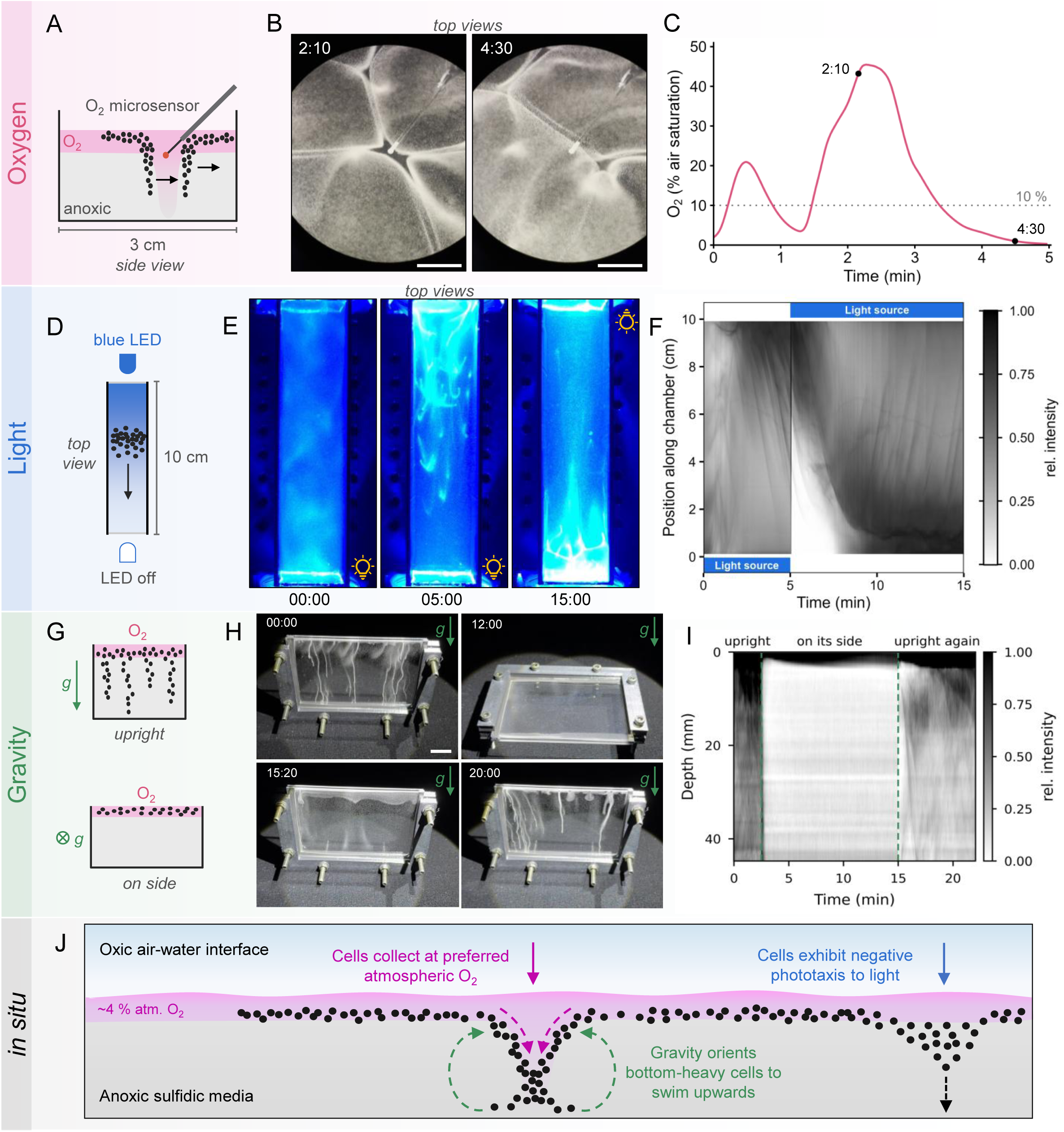
Three environmental cues position *Ca*. T. citatum ST-3 at the oxic-anoxic interface. (**A**) Side view of a culture with an oxygen microsensor 1 mm below the surface (pink, oxic water; dots, cells). (**B**) Top views (Video S7) with the veil away from the sensor (2 min : 10 sec) and covering it (4:30). (**C**) Oxygen at the sensor; dots mark frames in (**B**). (**D**) Top view of the chamber, with a 458 nm LED at each end. (**E**) Top views (Video S9) with one LED lit (0 and 5 min), then the opposite LED (15 min). (**F**) Kymograph of scattered light along the chamber, showing cells moving away from the active LED (blue bars). (**G**) Chamber with a 1 mm gap and one open edge admitting oxygen (pink). (**H**) Frames from Video S12 with the chamber upright (0:00), on its side (12:00), upright again (15:20), and with plumes re-formed (20:00). Green arrows, gravity. (**I**) Kymograph of scattered light against depth for the same recording. In (**F**) and (**I**), relative intensity tracks cell density from 0 (background) to 1 (densest cells). (**J**) Model of cells in situ; colors match the row labels. Scale bars, 0.5 mm (**B**), 1 cm (**G**).

The second response ST-3 shows is to light. The genome encodes a BLUF-domain photoreceptor (Fig. S25, Table S4), a flavin-binding module with peak sensitivity in the blue (*51*). Cells in a 10 cm horizontal chamber illuminated with blue light (458 nm) from one end redistributed toward the opposite end, and reversing the source drove the population back across the chamber, showing that the response is directional (Fig. 5D to F, S26, Video S9). Phototaxis is well known in haloarchaea, which also use light for energy (*52*), but light avoidance has been reported in few bacteria that do not harvest light, among them non-magnetotactic multicellular prokaryotes (*18*) and the sulfide-oxidizing *Beggiatoa* (*19*). In ST-3 it likely provides a redundant cue for avoiding highly oxygenated surface waters and may track the diel oxygen pulses generated by photosynthesis at the sediment surface.

The third influence on ST-3 behavior is gravity. Dense populations regularly formed descending plumes through the water column, which give the veil its folded geometry (Fig. 4). Such bioconvection has been noted before in swarming *Thiovulum* cells (*6, 10*), has been characterized for this culture in Hele-Shaw chambers (*53*), and resembles that seen in suspensions of bottom-heavy swimming microorganisms (*54*). To test whether the plumes depend on gravity or on the oxygen gradient alone, we uncoupled the direction of oxygen diffusion from the direction of gravity using a thin glass chamber that could be oriented with the two either parallel or perpendicular (Fig. 5G). In the upright orientation, with oxygen diffusing downward from an open top, cells accumulated beneath the surface, and the resulting layer, denser than the surrounding medium, drove downwelling plumes (Fig. 5H, Video S10). With the chamber on its side, cells still accumulated at the opening where oxygen entered, showing that aerotaxis was unaffected, but plumes did not form (Fig. 5H, I, Video S11). Returning the chamber to vertical restored them (Fig. 5H, I, Video S12). The plumes, and with them the folding of the interface, therefore depend on the orientation of the accumulated cell layer relative to gravity rather than on the chemical gradient alone. Such convection requires only that cells denser than the medium gather at the top of the fluid (*55*), so it shows that the plumes depend on gravity, not that individual cells respond to it. The polarized architecture of the cell suggests that they do. The dense sulfur granules clustered at one pole are expected to displace the center of mass from the center of buoyancy, generating a gravitational torque that would orient swimming cells through the same passive mechanism described for gravitactic eukaryotic microorganisms (*20, 56*), without a dedicated gravity sensor. Such gravitaxis would complement aerotaxis rather than duplicate it, since a cell far from the oxic interface has no gradient to follow, whereas a gravitational bias supplies a direction independent of the chemical field.

Together, the responses of individual cells to oxygen, light, and gravity organize ST-3 populations into dynamic collective structures that reshape the gradients the cells are responding to (Fig. 5J). This organization is likely achieved without quorum sensing. The genome encodes luxS, which generates 4,5-dihydroxy-2,3-pentanedione, the precursor of autoinducer 2 (AI-2), but no homolog of the canonical AI-2 receptors LuxP and LsrB, no AI-2 transporter or response regulator, and no acyl-homoserine lactone synthase or receptor (Table S4). LuxS also catalyzes a step in the activated methyl cycle, so its presence alone does not indicate a signaling capacity (*57*). The collective behavior is therefore consistent with independent responses of individual cells to shared physical and chemical boundaries. Because each cell consumes the oxygen to which the others respond, the population shapes the boundaries that organize it, a form of coordination through a shared environment termed stigmergy (*58*).

The dynamics of ST-3 extend well beyond the scale of a culture. When introduced into a vertical seawater aquarium over half a meter tall, ST-3 formed descending plumes throughout the entire water column (Fig. S27), showing that cells 13 µm long can organize structures more than four orders of magnitude larger than themselves. Comparable scales are reached in nature, where veils of *Thiovulum* cover several square meters of sulfidic mangrove sediment (*59*) and bioconvection by a purple sulfur bacterium living at a similar oxic-anoxic interface mixes water layers 0.3 to 1.2 m thick in a stratified lake (*60*).

## Concluding remarks

*Candidatus* Thiovulum citatum ST-3 is the first *Thiovulum* sustained in enrichment culture on defined media since the organism was first described more than 240 years ago (*23*), and it is the fastest swimming bacterium described to date. Although the flagellar genes of ST-3 are conventional (Table S4), the cell houses an extensive ICM network that carries ATP synthase and respiratory activity and expands the bioenergetic membrane to nearly five times the area of the cell envelope, an architecture functionally convergent with mitochondrial cristae. This capacity matters for motility. Swimming at the speed of ST-3 requires more power than an average bacterium produces in total (*41*), yet it accounts for only a small share of the respiration that the expanded membrane supports (Table S6). We hypothesize that motility in turn supports metabolism by enabling rapid positioning within favorable oxygen and sulfide gradients, which overlap only within a zone tens of micrometers thick. Motility may also ease a constraint that this architecture imposes. All of the oxygen and sulfide consumed by the internal membranes must first diffuse to the cell surface, and a cell of this size respiring at the rate estimated for *Thiovulum* is close to diffusion limitation at low oxygen concentrations (*15*). Swimming at 1.2 mm s^-1^ is expected to raise this diffusive supply by half or more (*3, 61*). Within the cell, stacked membranes confine ribosomes and DNA to narrow layers of cytoplasm, lengthening diffusion paths in a cell where mixing by diffusion is already more than a hundred times slower than in a bacterium 1 µm in size. At the population scale, the responses of individual cells to oxygen, light, and gravity produce dynamic veils and bioconvective plumes that fold the oxic-anoxic interface to about three times the area of a flat boundary and organize structures more than four orders of magnitude larger than a cell, without apparent cell-to-cell signaling. *Thiovulum* lineages are recovered from coastal and shelf metagenomes across the globe (Fig. S28), indicating that the genus is widespread in sulfidic coastal habitats. Other bacteria with traits once thought exclusive to eukaryotes carry far larger genomes, such as the 9.5 Mbp of *Candidatus* Uabimicrobium amorphum, which has a highly invaginated cytoplasmic membrane and engulfs prey by a phagocytosis-like process (*62*), and the 6 to 9 Mbp of multicellular magnetotactic bacteria, whose life cycle lacks a unicellular stage and whose cells are metabolically differentiated (*63*). By contrast, within the constraints of a 2.0 Mbp genome and standard bacterial molecular components, ST-3 sustains motility, bioenergetic output, and collective behavior that are exceptional among bacteria. The availability of ST-3 in culture now enables direct investigation of the mechanisms underlying these properties, from the regulation of intracytoplasmic membrane biogenesis and genome copy number to the sensory integration that produces collective dynamics across scales.

## Acknowledgments

We would like to thank Holly Muller and Félix Mikus for advisement on developing the initial expansion microscopy protocol. We would also like to thank Ranjana Raghavan for help with initial aerotaxis and phototaxis experiments. We would like to thank Sung Soo Kim for use of the spectrometer used in the phototaxis experiments. Dinesh Natesan was supported by the Kinship Foundation. The work (proposal: 10.46936/10.25585/60001074) conducted by the U.S. Department of Energy Joint Genome Institute (https://ror.org/04xm1d337), a DOE Office of Science User Facility, is supported by the Office of Science of the U.S. Department of Energy operated under Contract No. DE-AC02-05CH11231.

