## Supplementary material for "Fastest known bacterium powers emergent collective motility with internal respiratory membranes": Fig. S1 to S30

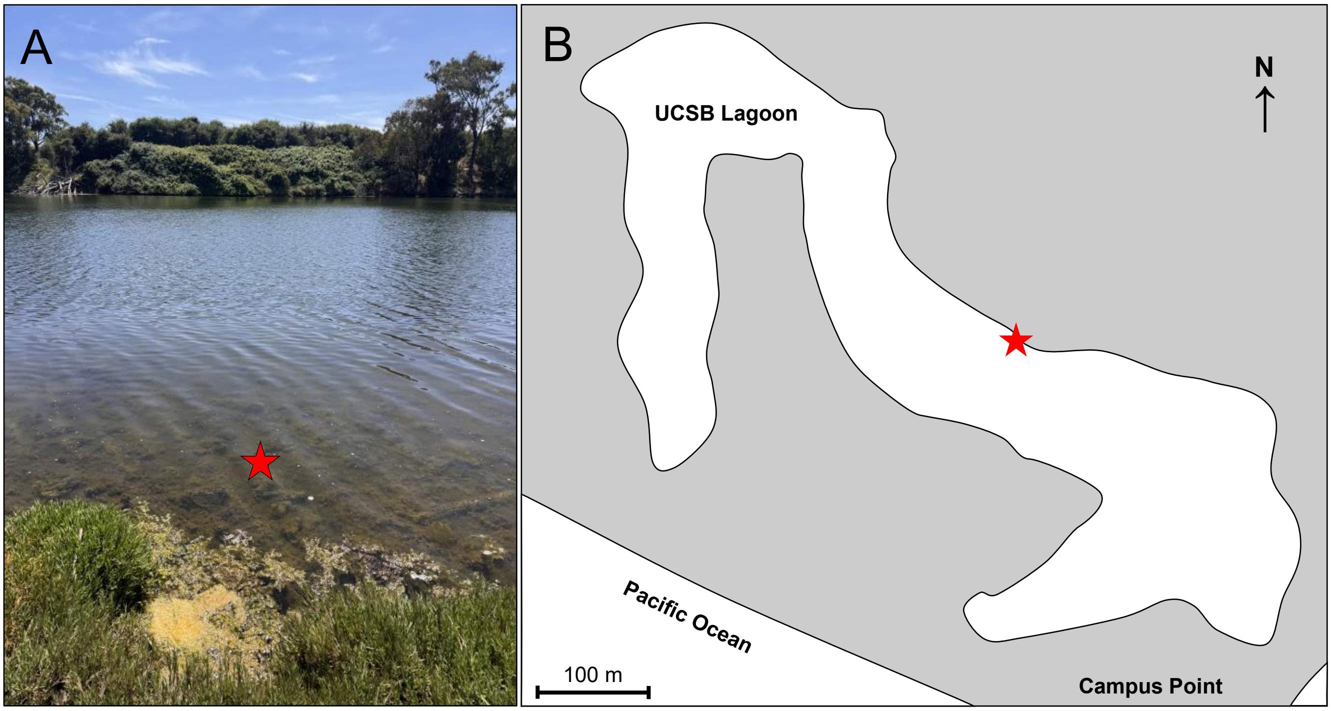


**Fig. S1.** Sampling sites for *Thiovulum* strains ST-3. (**A**) Photograph and (**B**) map of the ST-3 collection site at the University of California, Santa Barbara campus lagoon, with the sampling location marked by a red star and open water shown in white.

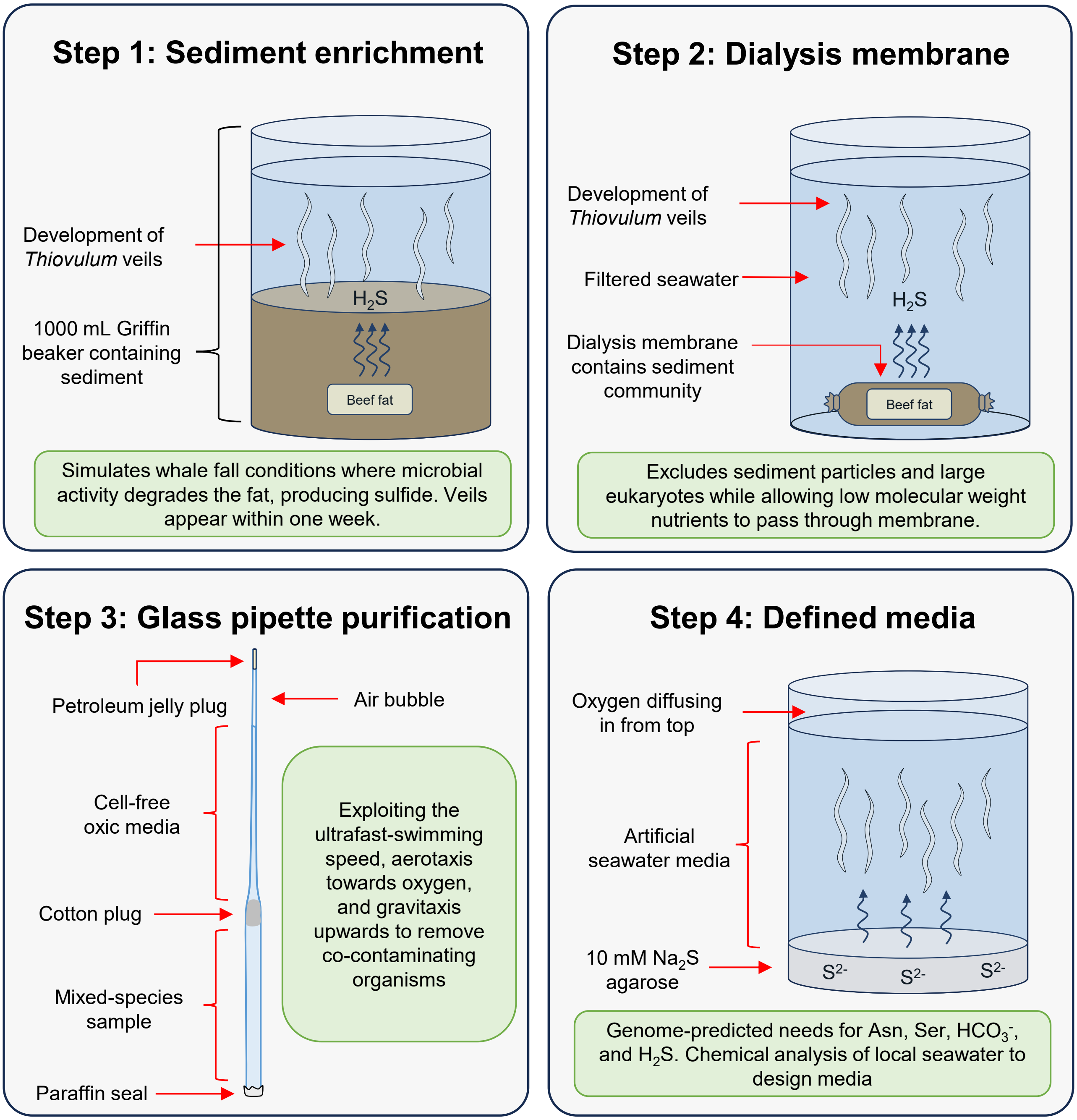



**Fig. S2.** Four-stage isolation and cultivation strategy for *Ca*. Thiovulum citatum ST-3. (**Step 1**) Sediment enrichment in a Griffin beaker with beef fat submerged in sediment to simulate whale fall conditions. Microbial degradation of fat produced sulfide, and *Thiovulum* veils appeared within one week. (**Step 2**) Sediment and beef fat enclosed in dialysis membrane bags, excluding particles and large eukaryotes while permitting diffusion of low molecular weight metabolites. (**Step 3**) Glass pipette purification exploiting the fast swimming speed, aerotaxis, and gravitaxis of *Thiovulum* to separate it from slower or non-motile contaminants through a cotton plug barrier (see Fig. S3). (**Step 4**) Cultivation in fully defined artificial seawater medium formulated from genome-predicted auxotrophies (Asn and Ser) and chemical analysis of local seawater (ICP-OES, Table S10). Opposing oxygen and sulfide gradients were established by overlaying defined medium on a 10 mM $Na_2S$ agarose plug. Later incubations used 20 mM $Na_2S$ agarose plugs.

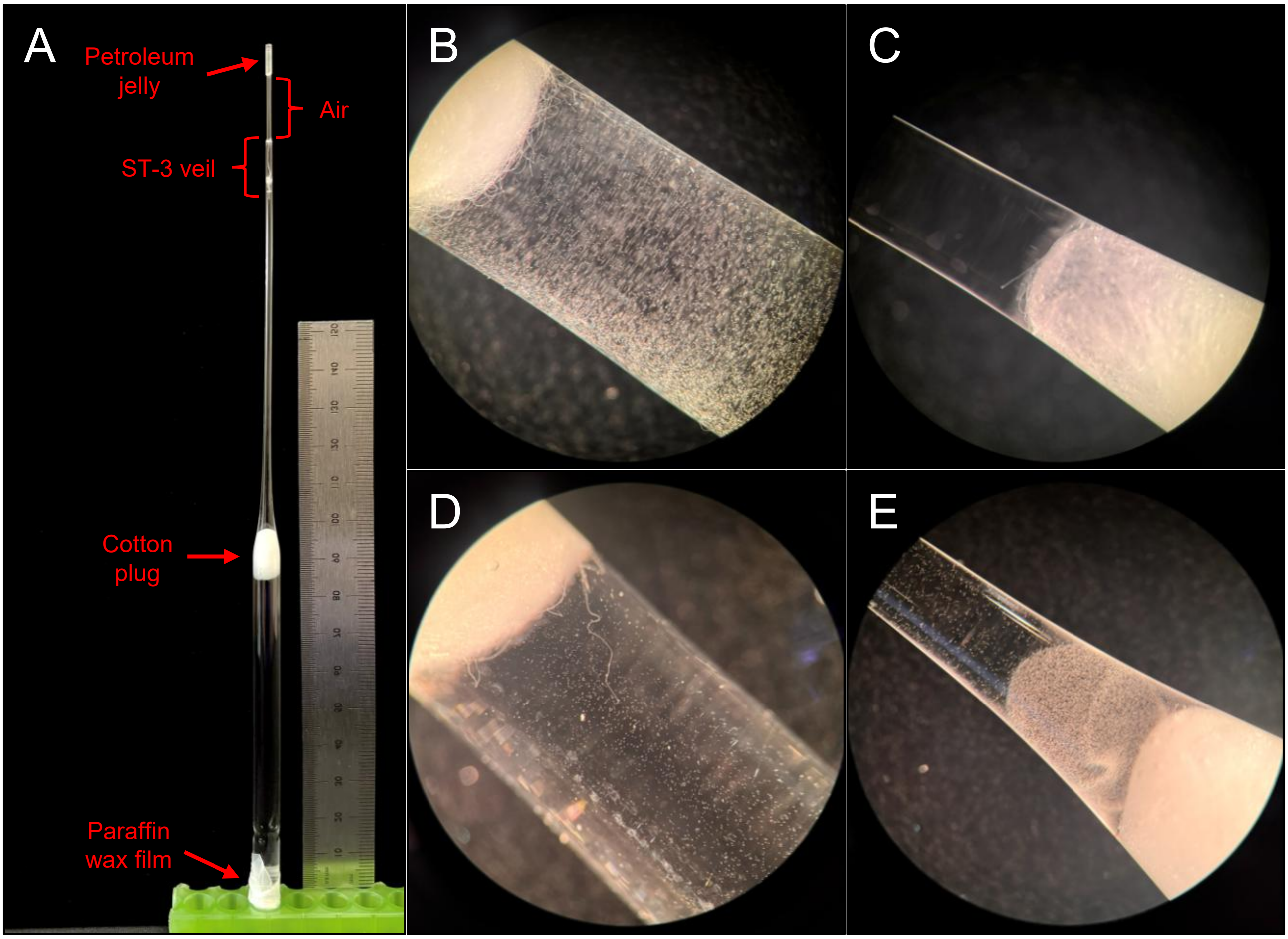


**Fig. S3.** Exploitation of *Ca*. Thiovulum citatum ST-3 swimming speed, aerotaxis, and gravitaxis to free enrichment of contaminating organisms. (**A**) Set up of glass Pasteur pipette for enrichment of ST-3. Culture containing cells and contaminants are placed in the wide end of the pipette below the cotton plug while sterile media is placed above. The pipette is incubated in a upright position for thirty minutes, allowing cells to navigate through the cotton plug to the air-water interface. The pipette is then carefully scored and broken to recover the purified fraction of cells. (**B**) ST-3 cells below the cotton plug and the sterile media (**C**) above the cotton plug at time zero of incubation. (**D**) Observation of fewer ST-3 cells bellow the cotton plug and migration of cells (**E**) above the cotton plug after fifteen minutes of incubation.

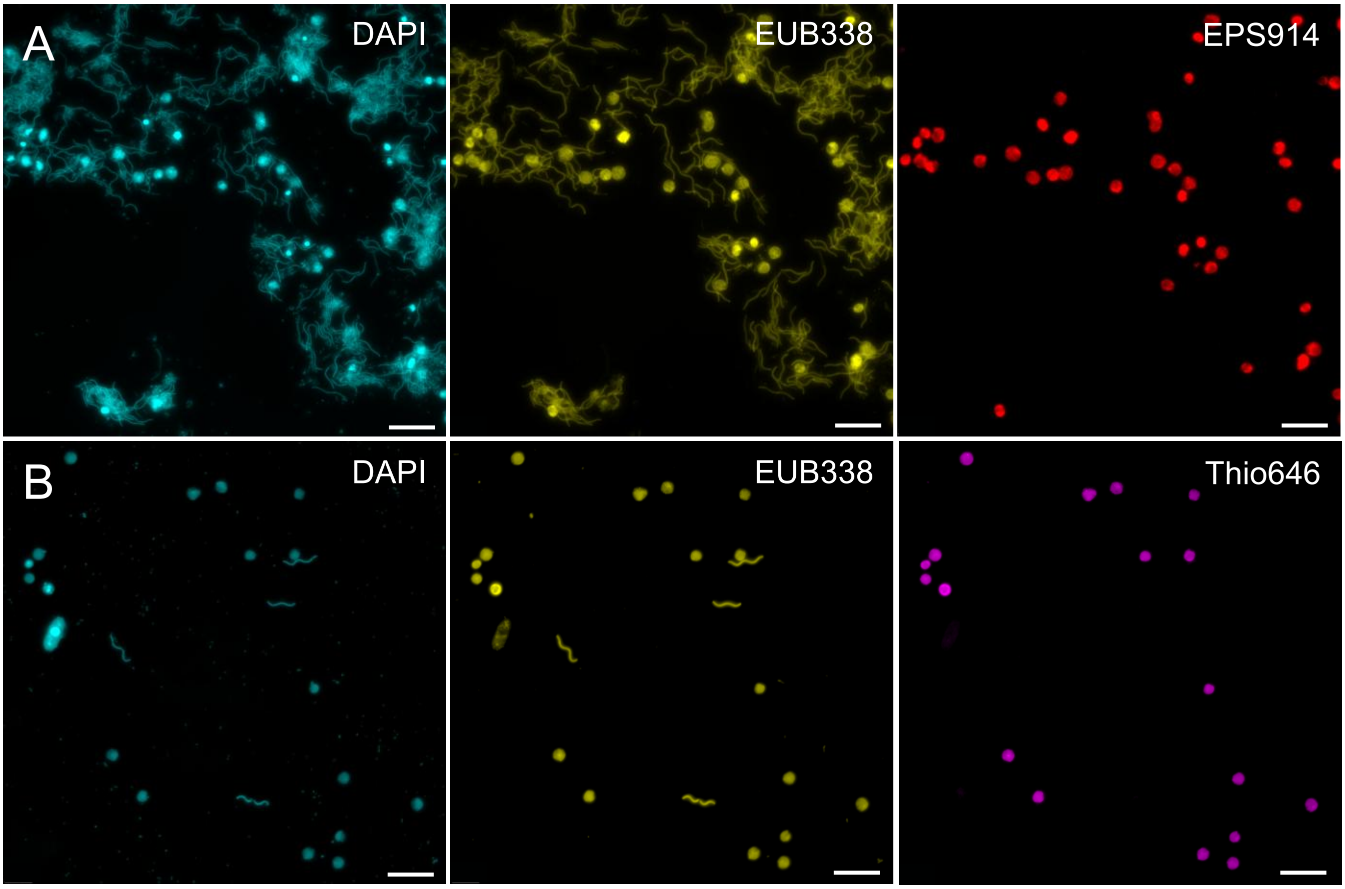


**Fig. S4.** Fluorescence *in situ* hybridization of *Ca*. Thiovulum citatum ST-3 recovered from bulk sediment enrichments. Two samples from the same enrichment are shown. (**A**) Left, all cells stained with DAPI (cyan). Center, bacteria detected with the general bacterial probe EUB338 (yellow). Right, Campylobacterota detected with the probe EPS914 (red). (**B**) Left, DAPI. Center, EUB338. Right, ST-3 cells detected with Thio646-ST (magenta), a species-specific probe designed in this study. The large bright coccoid cells labeled by both EPS914 and Thio646 correspond to the dominant *Thiovulum* morphotype, and the filamentous and vibrioid cells labeled by EUB338 alone are co-occurring bacteria. Scale bars, 30 µm.

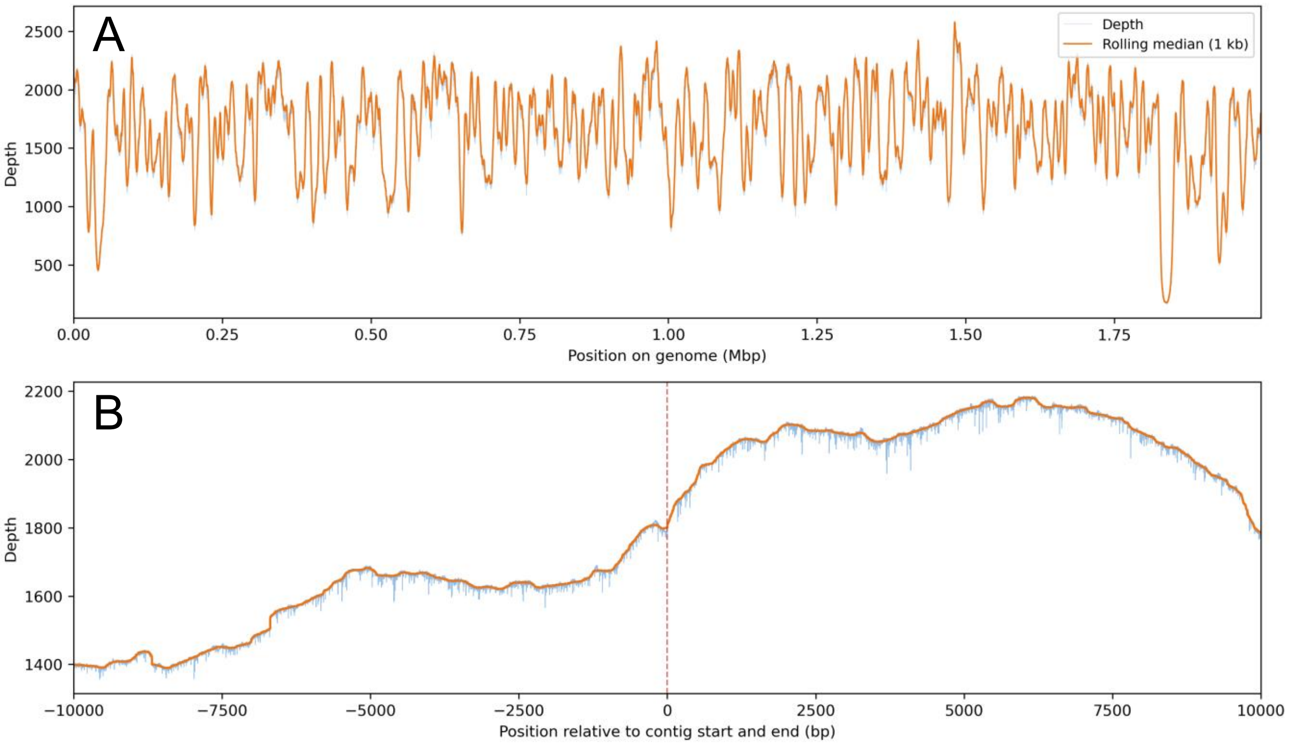


**Fig. S5.** Verification of genome circularity for *Ca*. Thiovulum citatum ST-3. (A) Genome-wide sequencing coverage across the 1,996,246-bp chromosome, showing per-base HiFi read depth (blue) and a 1-kb rolling median (orange). Mean genome-wide coverage was approximately 1,700x. (B) Coverage across the circular junction, plotted relative to the computationally defined contig start and end. Position 0 (dashed red line) marks the boundary between the last and first base of the linear contig representation, with the genome rotated to begin upstream of a 16S rRNA gene (see Methods). Continuous, uninterrupted coverage across this junction confirms closure into a single circular replicon. A total of 1,853 HiFi reads bridged the contig termini at maximum mapping quality, with primary and supplementary alignment segments tiling each read completely.

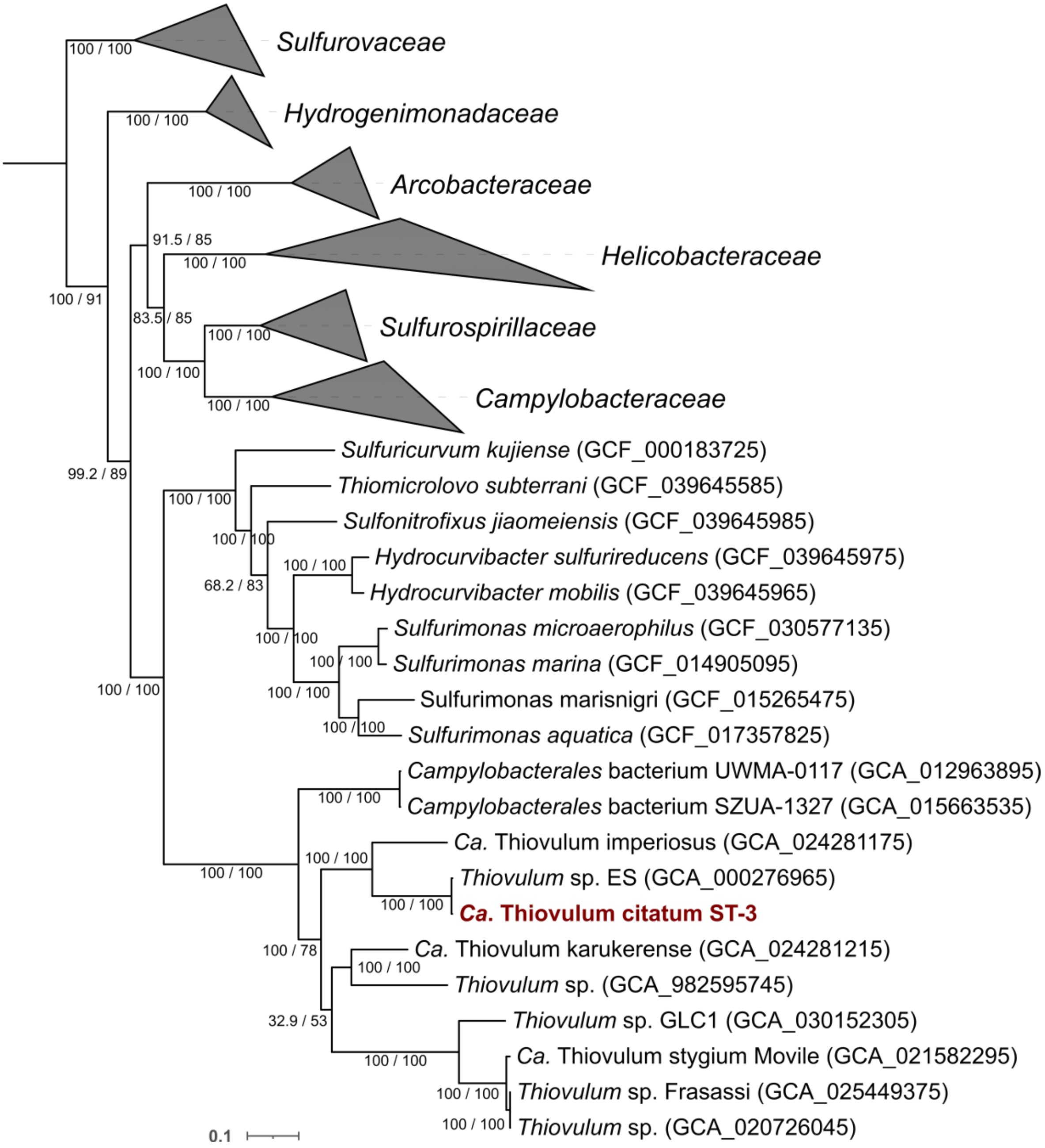



**Fig. S6.** Phylogenetic analysis of publicly available genomes and MAGs generated in this study. Maximum-likelihood tree inferred with IQ-TREE under the LG+F+I+R6 model from a concatenated alignment of 56 near-universal single-copy marker proteins (see Methods). SH-aLRT and ultrafast boostrap support values are shown.

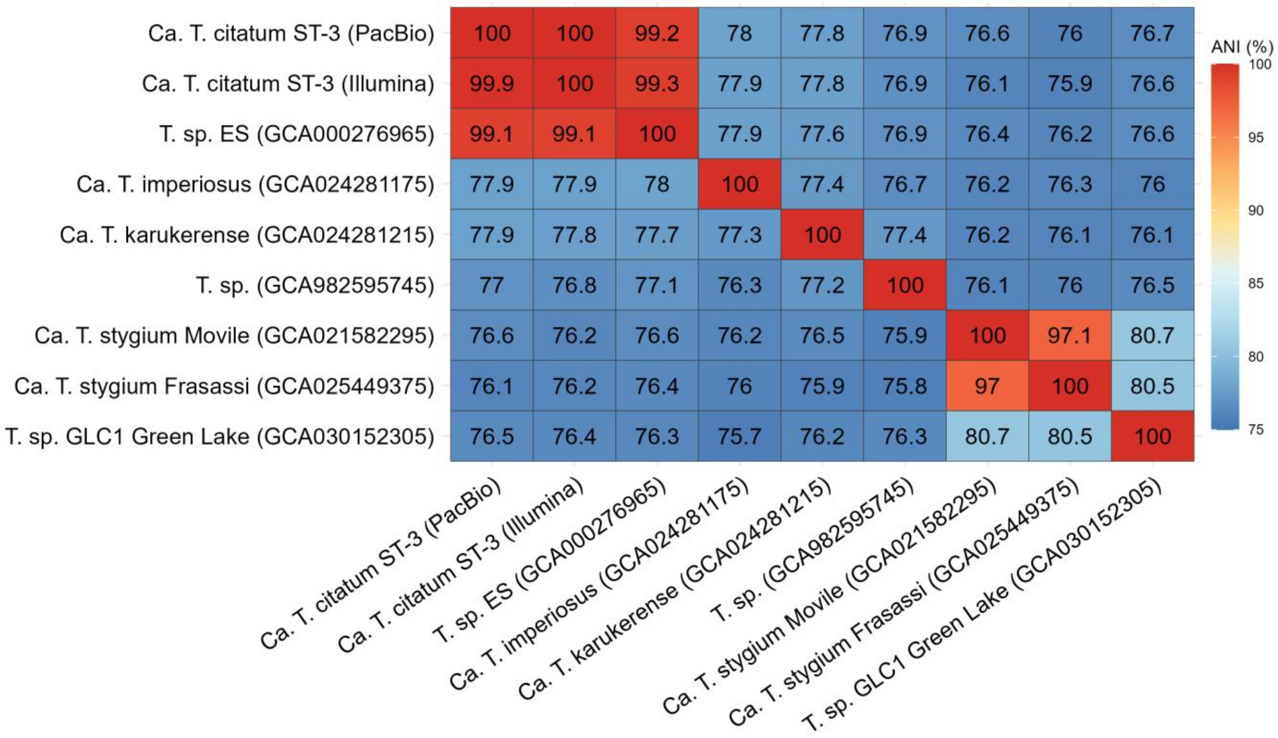


**Fig. S7.** Pairwise average nucleotide identity (ANI) among *Thiovulum* genomes and metagenome-assembled genomes. ANI was computed with FastANI (see Methods). Cell color indicates ANI from low (blue) to high (red), with values printed in each cell. Clusters of high intragroup identity correspond to distinct species-level groupings, with the 95 percent species threshold separating the major blocks.

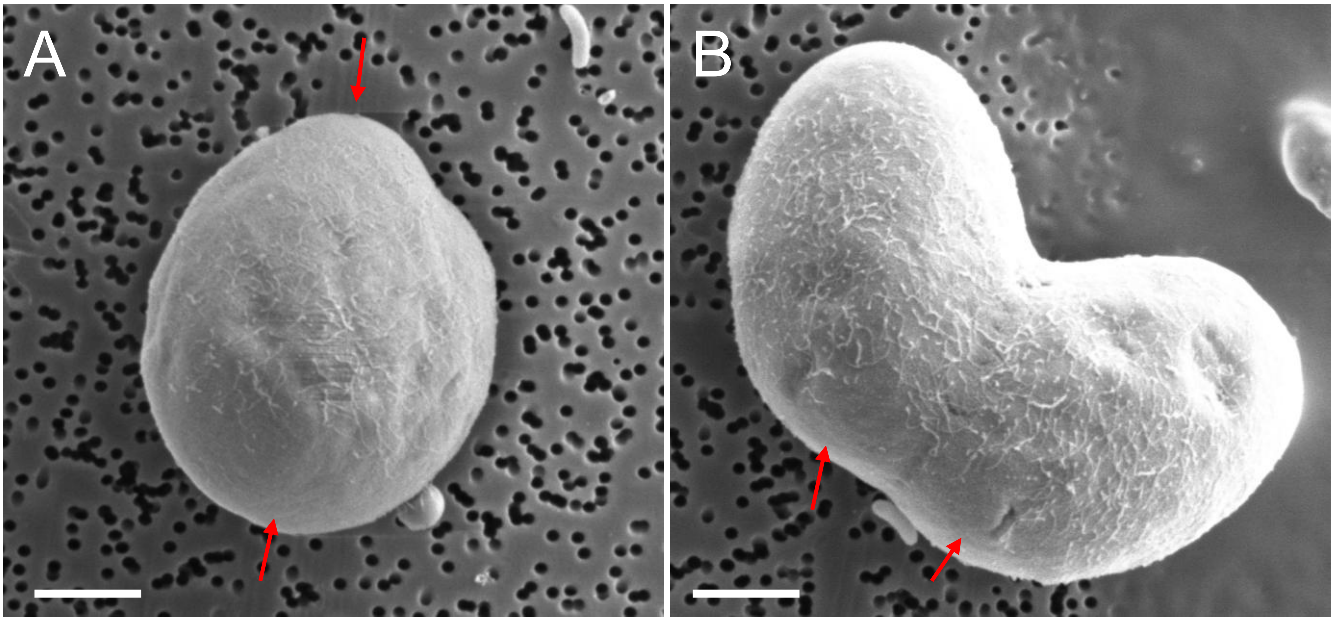


**Fig. S8**. Surface morphology and flagellar distribution of *Ca.* Thiovulum citatum (strain ST-3). Scanning electron micrographs of an interphase cell (**A**) and a dividing cell (**B**), showing flagella distributed across most of the cell surface. Flagella are sparse or absent at the cell poles (red arrows). Scale bars, 2 µm.

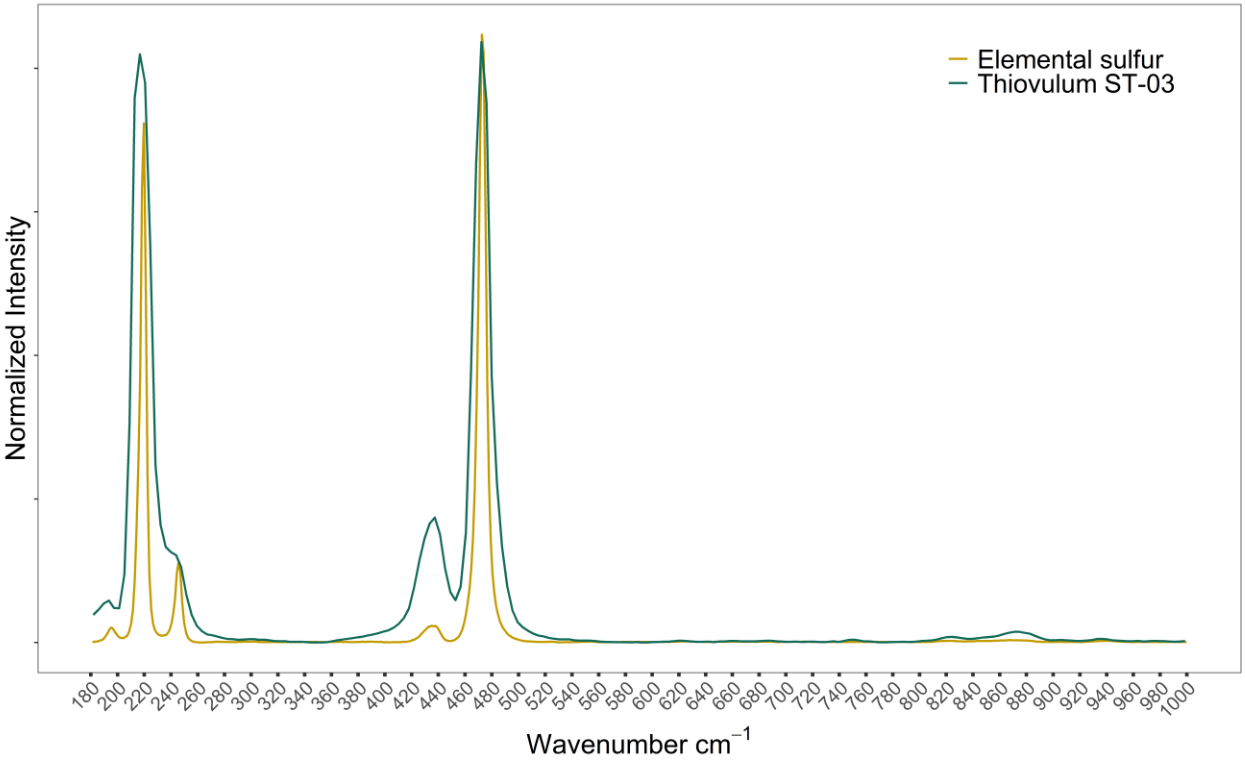


**Fig. S9.** Raman spectroscopy of *Ca*. Thiovulum citatum ST-3 cells confirming intracellular elemental sulfur. Raman spectra of an individual ST-03 cell (teal) compared to an elemental sulfur reference standard from the RRUFF database (RRUFF ID R040135) (yellow). The elemental sulfur standard displays characteristic peaks at 154, 220, 246, and 473 $cm^{-1}$. The Thiovulum spectrum shares prominent peaks at 217 and 472 $cm^{-1}$, with an additional peak at 437 $cm^{-1}$, confirming the presence of intracellular sulfur granules. Additional broad features in the *Thiovulum* spectrum at higher wavenumbers likely reflect contributions from cellular biomass.

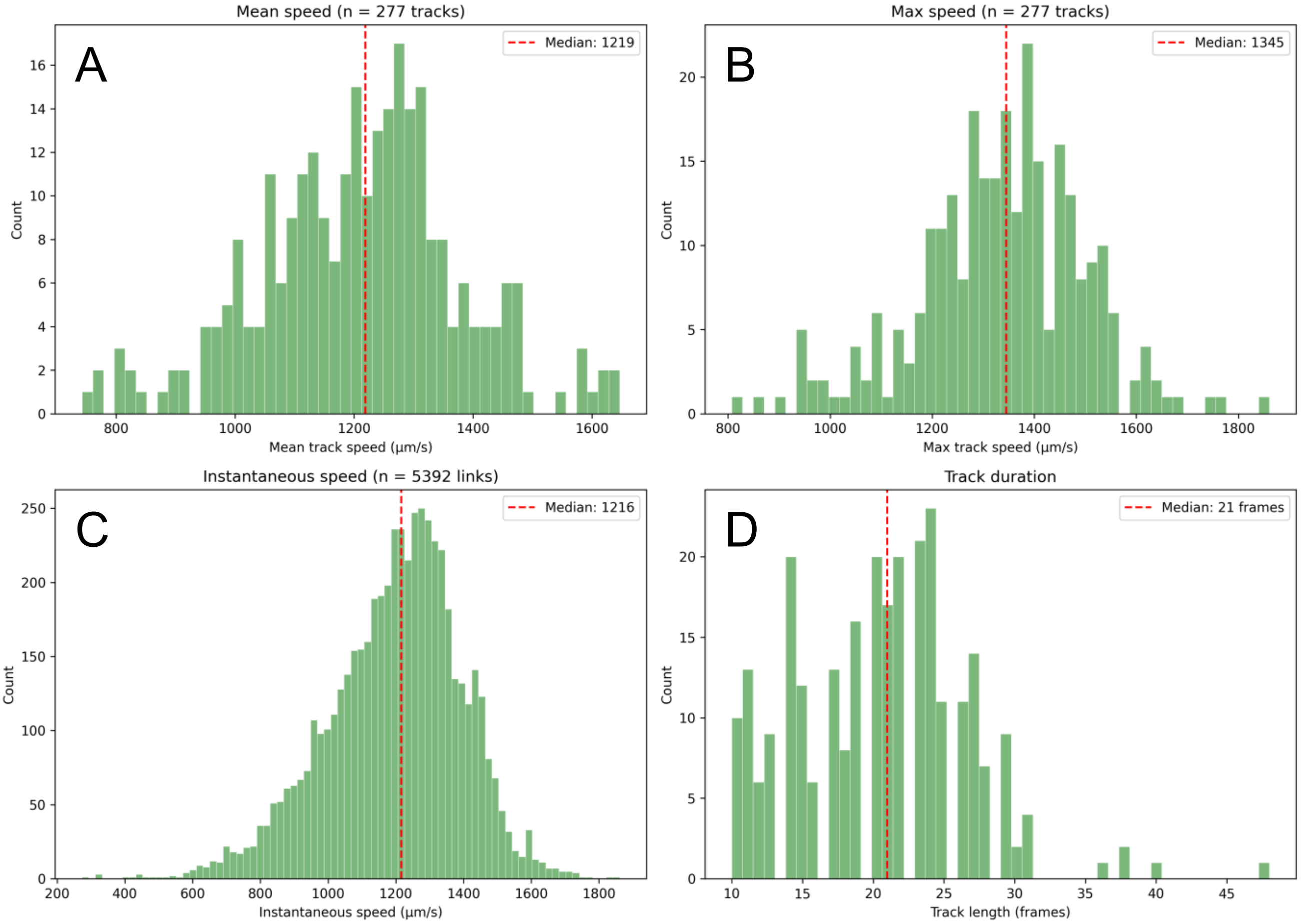


**Fig. S10.** Swimming speed of *Ca.* Thiovulum citatum ST-3. (**A**) Distribution of mean swimming speed per track, with a median of 1,219 $\mu m\ s^{-1}$ (red dashed line). (**B**) Distribution of the maximum instantaneous speed reached within each track, with a median of 1,345 $\mu m\ s^{-1}$ (red dashed line) and a highest recorded value of 1,861 $\mu m\ s^{-1}$ . (**C**) Distribution of instantaneous speeds measured between consecutive frames and pooled across all tracks (n = 5,392 frame-to-frame displacements), with a median of 1,216 $\mu m\ s^{-1}$ (red dashed line). (**D**) Distribution of track durations, with a median of 21 frames. Cells were imaged at 44 frames per second and tracked as described in Methods. The twenty fastest tracks are listed in Table S3.

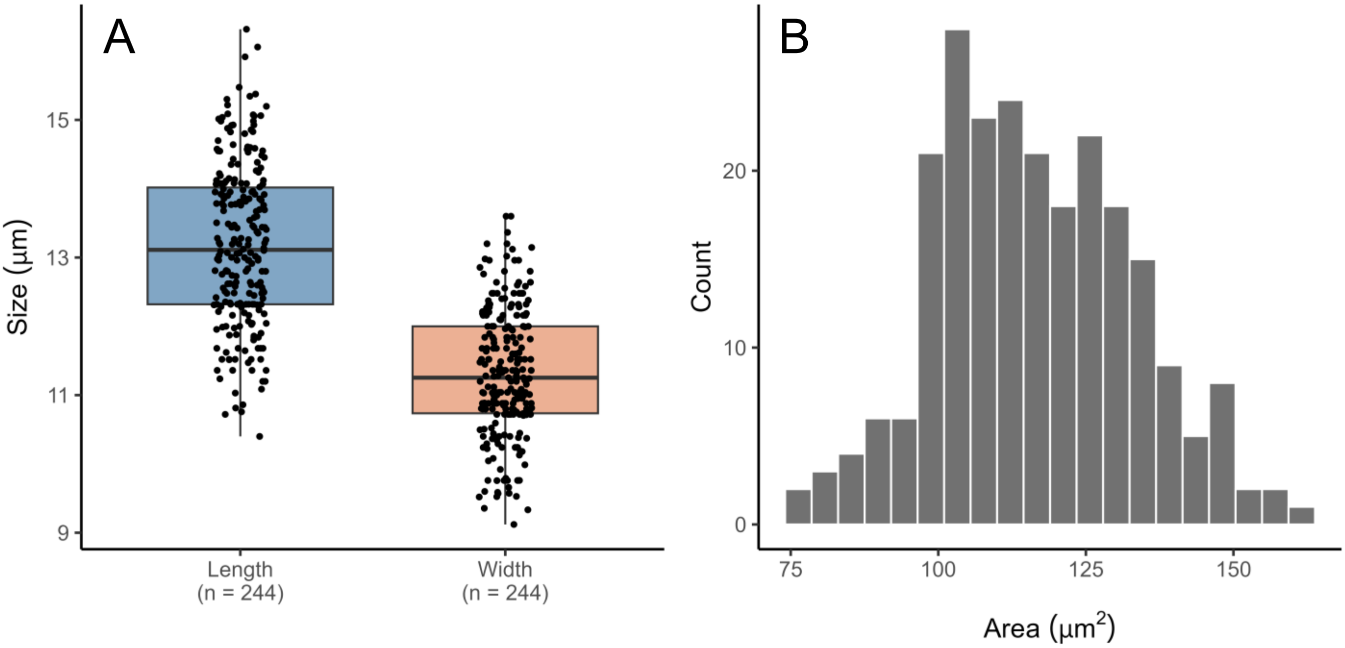



**Fig. S11.** Cell size measurements of *Ca*. Thiovulum citatum ST-3 using differential interference contrast microscopy on hydrated cells. Box plots show the distribution of cell length (Feret diameter) and width (MinFeret diameter) in µm, with individual measurements overlaid (left). Cells were elongated, with a median length of 13 µm compared to a median width of 11 µm. The distribution of cell area (right), calculated from freehand cell traces in Fiji, was approximately normally distributed with a mean near 110 $µm^2$ (n = 244 cells).

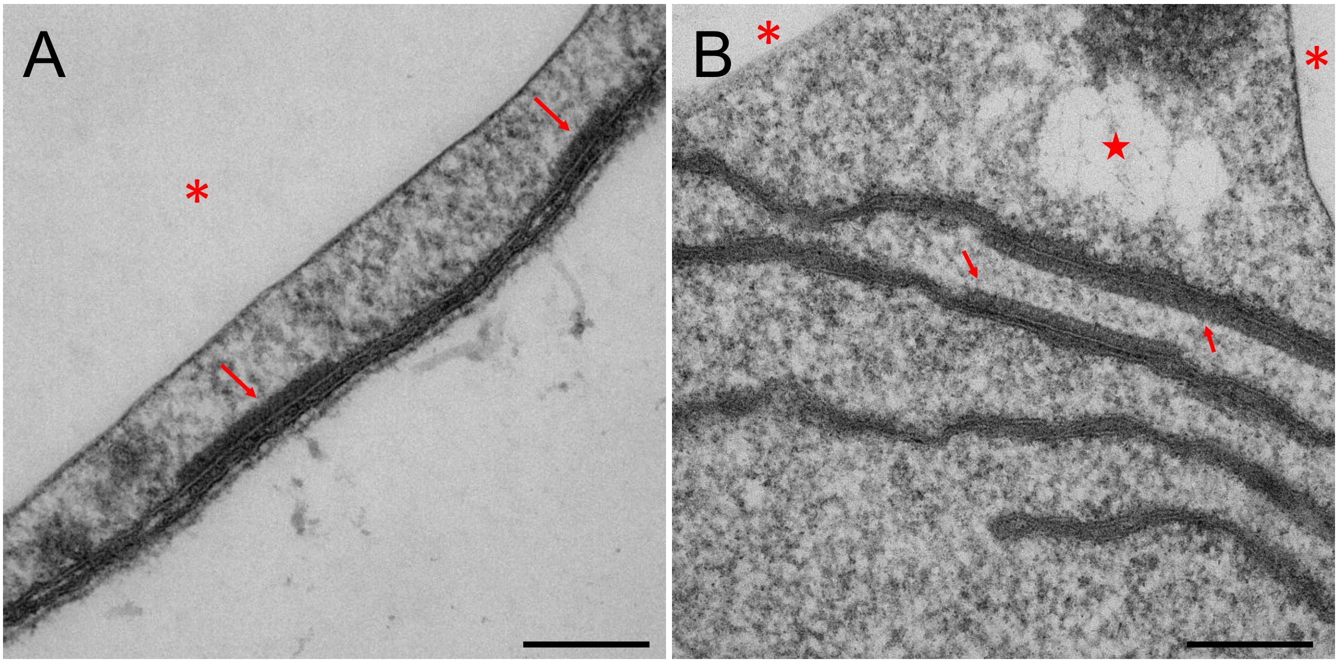



**Fig. S12.** Transmission electron microscopy of thin-sectioned *Ca.* Thiovulum citatum ST-3. (**A**) Cell periphery showing the envelope, a chemosensory array (arrows), and a sulfur granule (asterisk). (**B**) Cell interior showing layered intracytoplasmic membranes, a chemosensory array (arrows), chromosomal fibrils (star), and sulfur granules (asterisks). Scale bars, 200 nm.

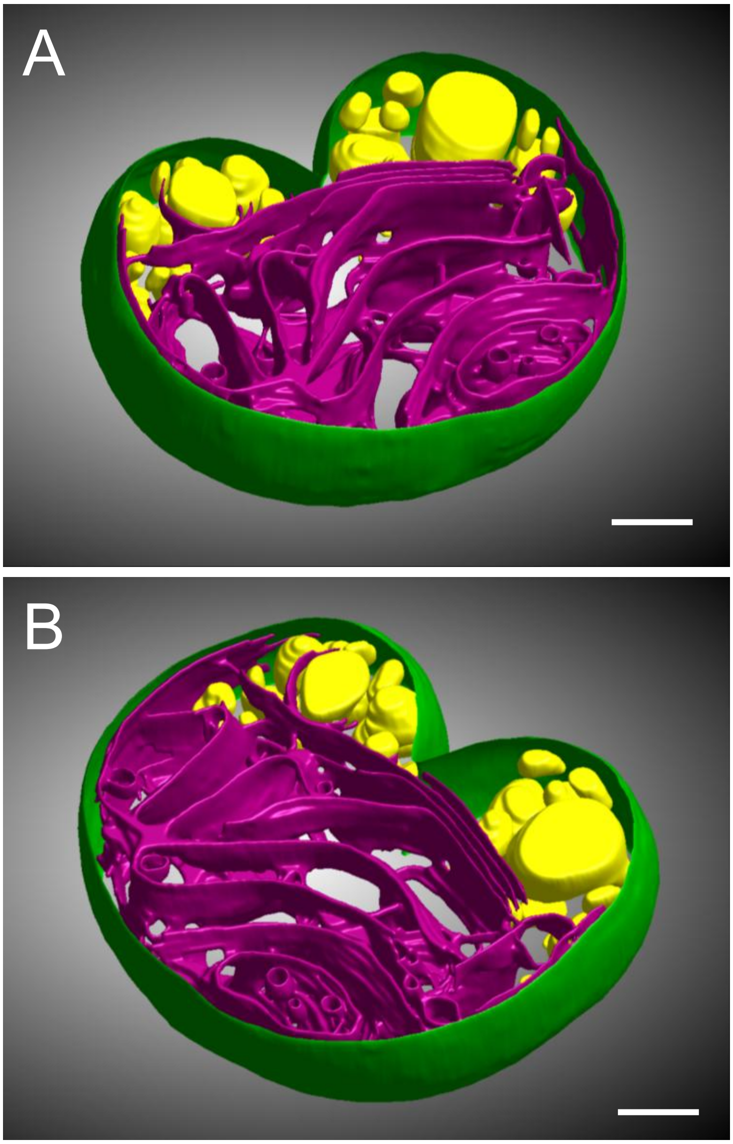


**Fig. S13.** Three-dimensional reconstruction of a dividing *Ca.* Thiovulum citatum ST-3 cell from expansion microscopy, shown as a cutaway to reveal the cell interior, with the cell envelope (green), intracytoplasmic membranes (magenta), and sulfur granules (yellow). (**A** and **B**) Two views of the same reconstruction, rotated approximately 90 degrees about the vertical axis. The constriction of the envelope marks the division site, and intracytoplasmic membranes are present in both developing daughter compartments. Surface area measured from this reconstruction corresponds to a 5.7-fold increase in total membrane relative to the cell envelope alone (Table S5). Scale bars, 10 µm.

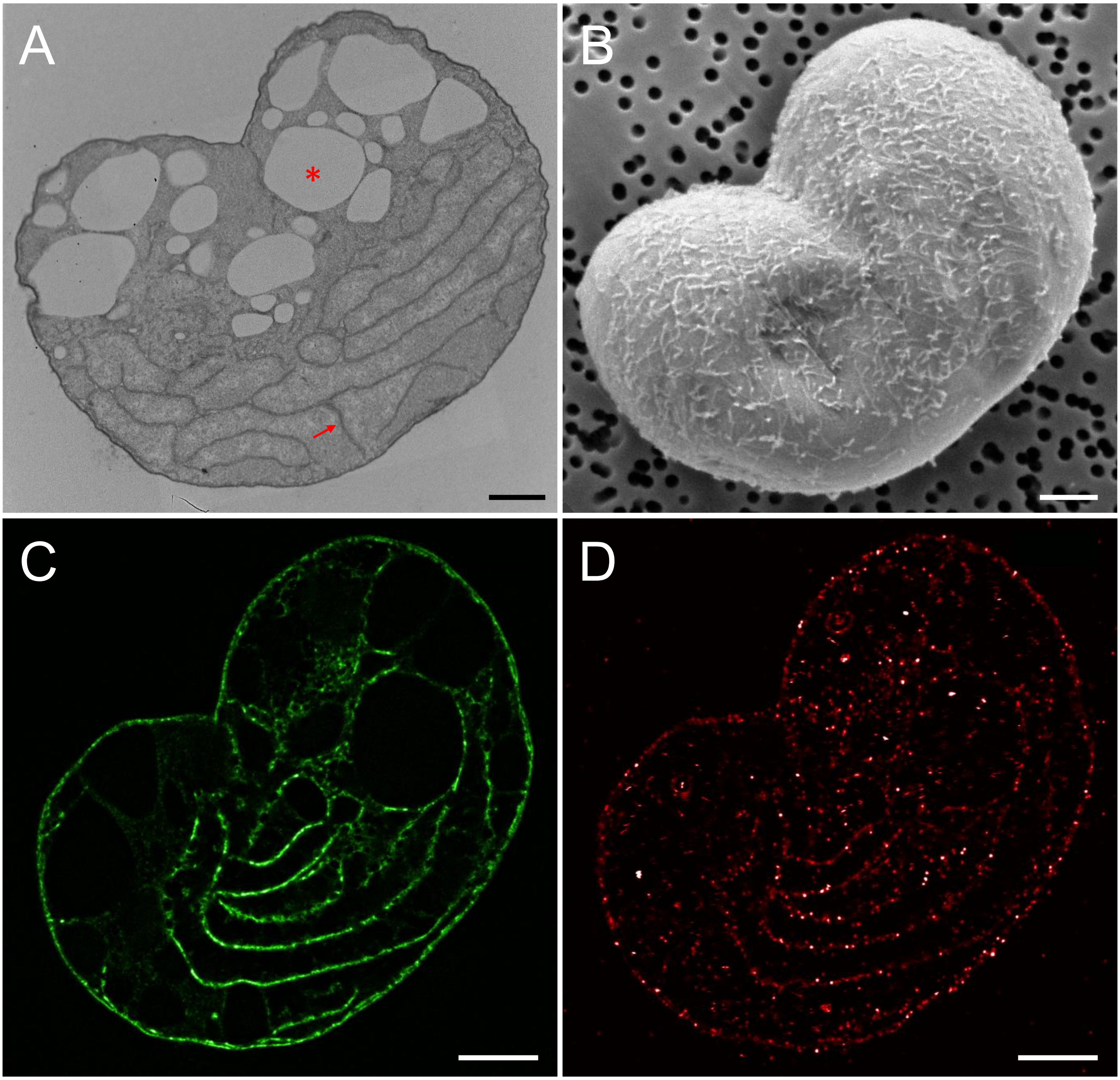


**Fig. S14**. Ultrastructure and ATP synthase localization in a dividing cell of *Ca.* Thiovulum citatum ST-3. (**A**) Transmission electron micrograph of a 70 nm thin section through a dividing cell, showing sulfur granules (asterisk) and the extensive intracytoplasmic membrane network (arrow). (**B**) Scanning electron micrograph of a dividing cell, with flagella distributed across the surface, showing the constriction of the asymmetric division. (**C**) Expansion microscopy of a dividing cell stained with the membrane dye FM 1-43 FX, resolving the intracytoplasmic membrane network. (**D**) Immunolabeling of the $F_1F_o$ ATP synthase β subunit in the same expanded cell as in (**C**), showing ATP synthase distributed across the intracytoplasmic membranes. Scale bars, 1 µm (**A**, **B**) and 10 µm (**C**, **D**).

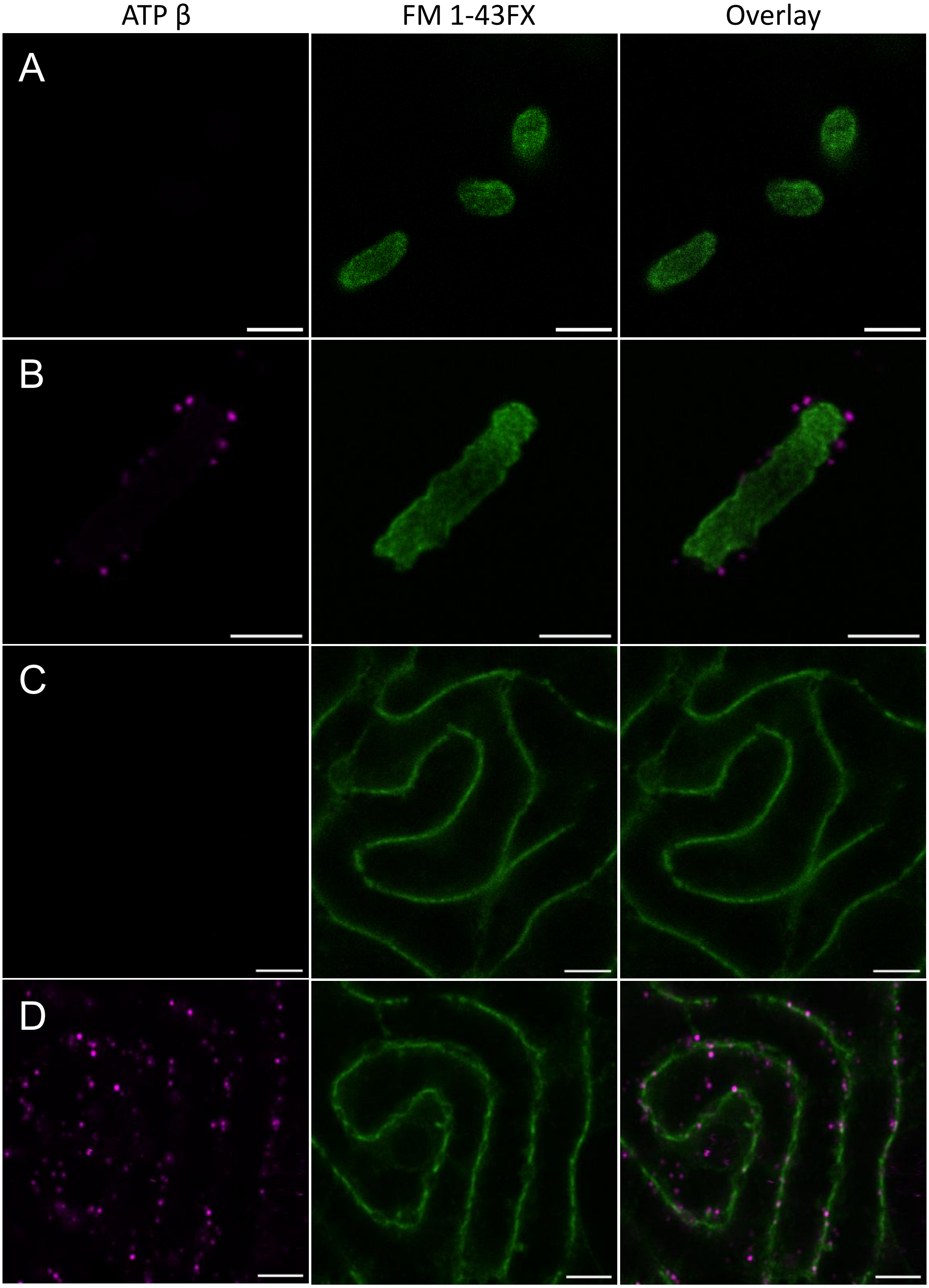



**Fig. S15.** Confocal microscopy of antibody controls for expansion microscopy immunostaining of $F_1F_o$ ATP synthase. Cells were labeled with an antibody against the ATP synthase beta subunit (magenta) and with the membrane dye FM 1-43FX (green). (**A**) Three *E. coli* cells incubated with secondary antibody only. (**B**) A single *E. coli* cell incubated with primary and secondary antibodies, showing punctate signal at the cell periphery. (**C**) *Ca*. T. citatum ST-3 incubated with secondary antibody only. (**D**) ST-3 incubated with primary and secondary antibodies, showing punctate signal associated with the intracytoplasmic membranes. Absence of signal in (**A**) and (**C**) indicates that labeling in (**B**) and (**D**) is primary antibody dependent. Exposure time and display thresholds were held constant within each pair of control and stained samples. Scale bars, 5 µm.

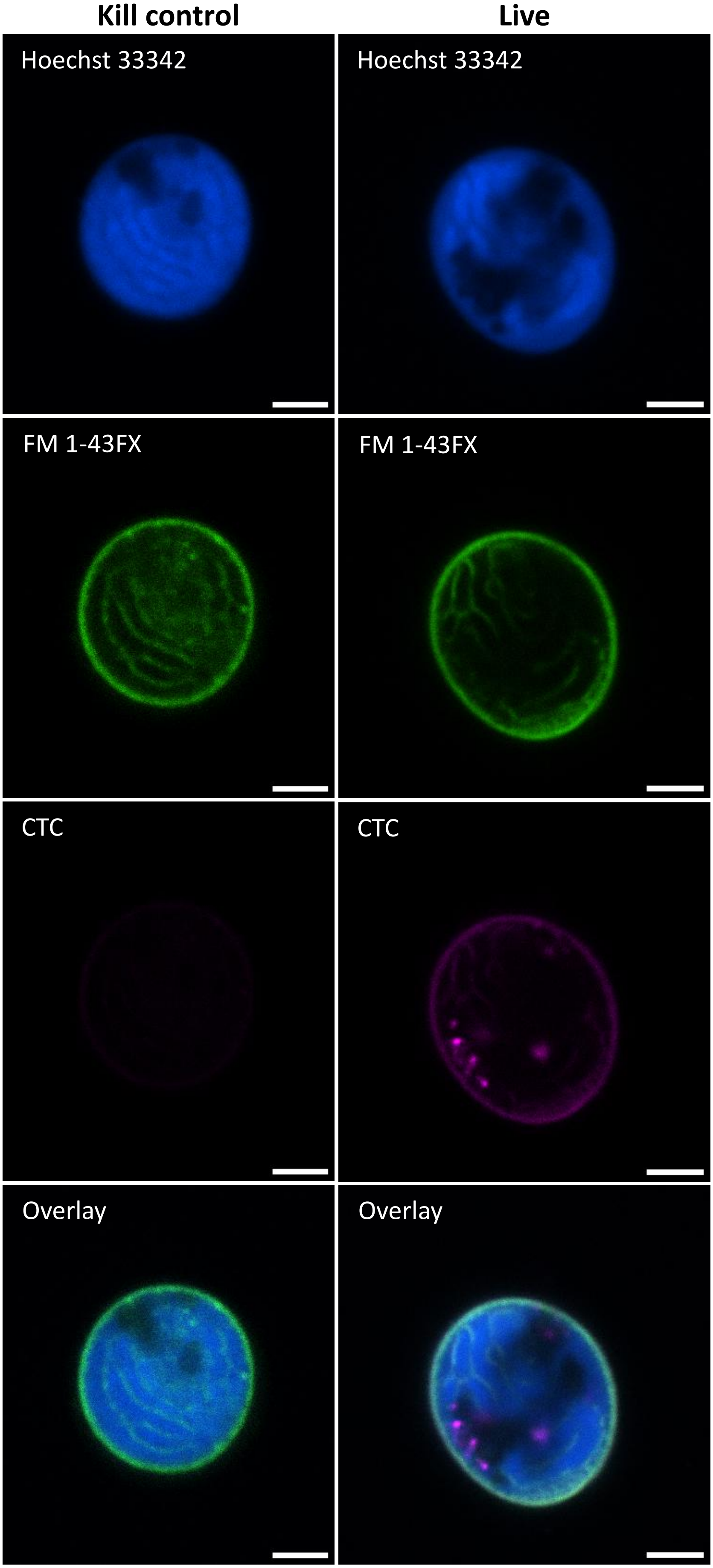


**Fig. S16.** Respiratory activity in *Ca*. T. citatum ST-3 detected with CTC redox dye. Cells were incubated with CTC (0.1 mM for 30 minutes) and counterstained with DNA dye Hoechst 33342 (blue) and membrane dye FM 1-43FX (green). Reduction of CTC to fluorescent formazan (magenta) reports active electron transport. (Left column) Kill control, prepared by incubating cells with 1% PFA (w/v) for 20 minutes, showing no detectable CTC signal. (Right column) Untreated cells, showing punctate and membrane-associated CTC signal within the cell interior. Acquisition settings and display thresholds were held constant between the control and untreated samples. Scale bars, 3 µm.

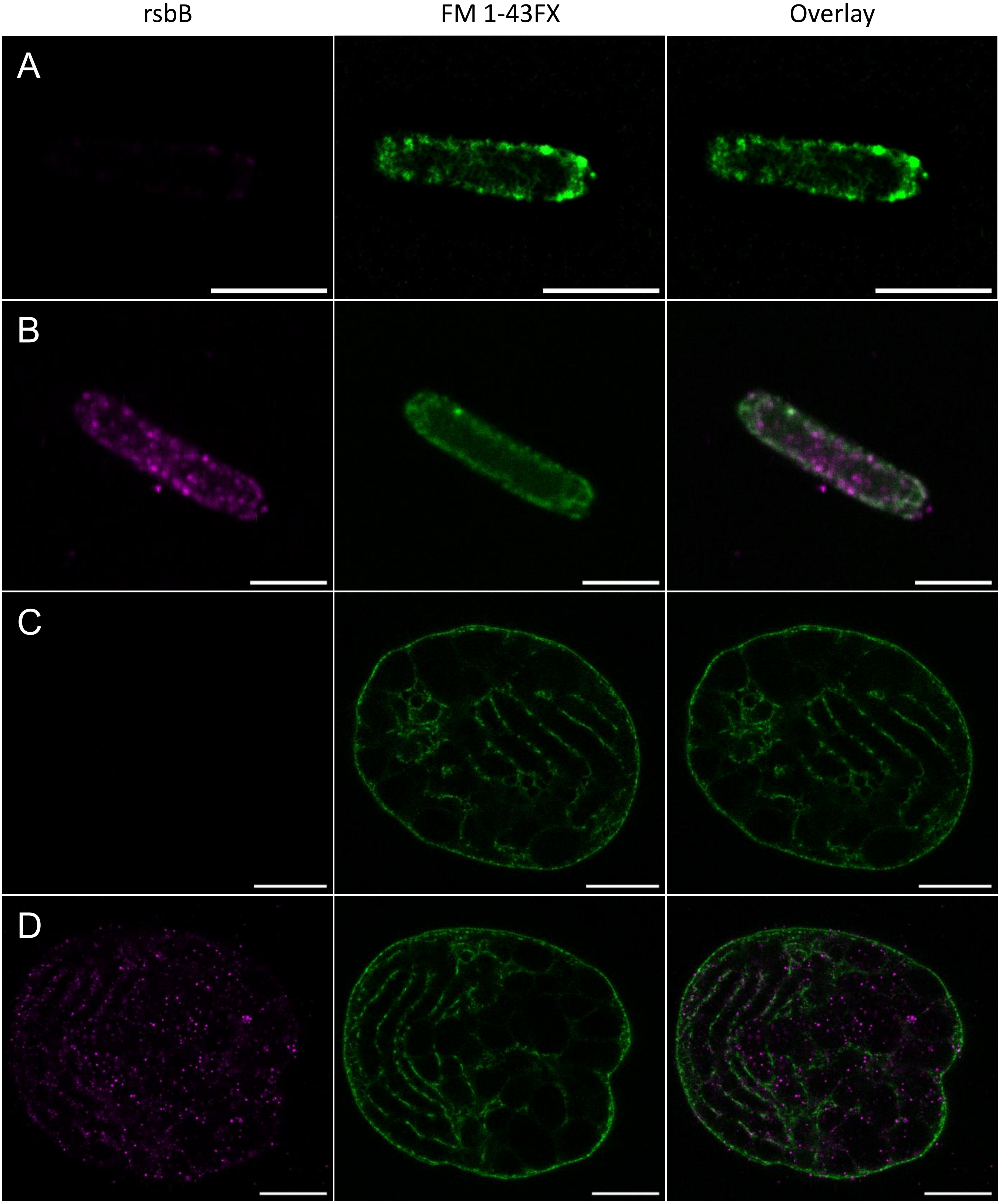


**Fig. S17.** Confocal microscopy on expansion microscopy with immunohistochemistry staining of ribosomes using RsbB (magenta) and cell membranes (green). (**A**) Shows *E. coli* stained only with secondary antibody. (**B**) Shows *E. coli* incubated with both primary and secondary antibodies. (**C**) The negative control for ST-3 incubated only with the secondary antibody. (**D**) Thiovulum incubated with both primary and secondary antibodies. (**A**) and (**B**) scale bars are 5 µm. (**C**) and (**D**) scale bars are 20 µm. Exposure times and intensity threshold was held constant for set of controls.

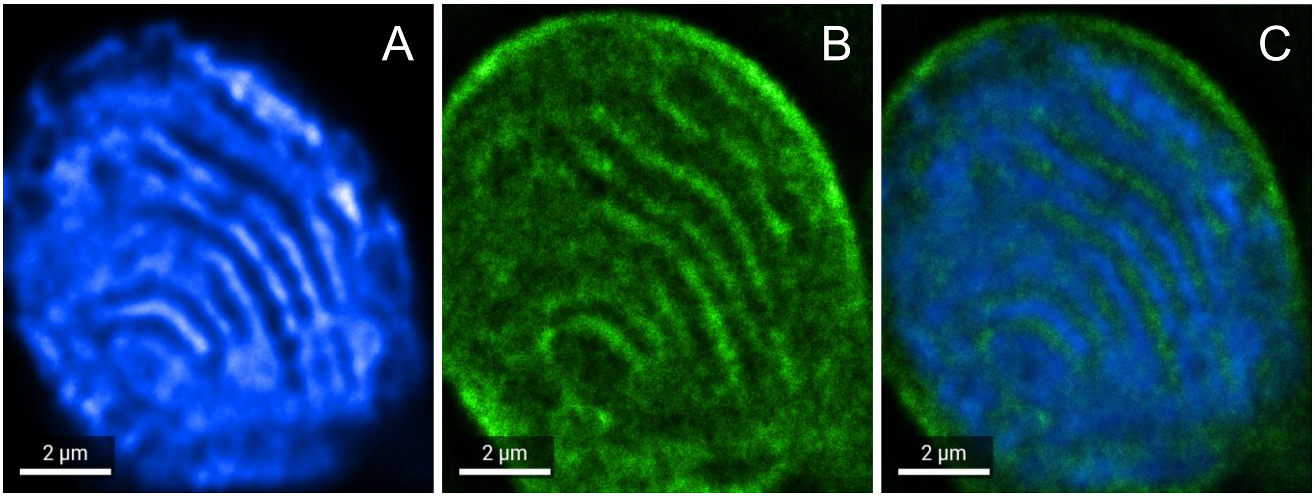


**Fig. S18.** Nucleoid DNA and intracytoplasmic membranes in live *Ca*. T. citatum ST-3. Cells were stained with Hoechst 33342 (**A**) and the membrane dye FM 1-43FX (**B**) and imaged by confocal microscopy. (**C**) Overlay showing DNA separated by ICM throughout the cell interior.

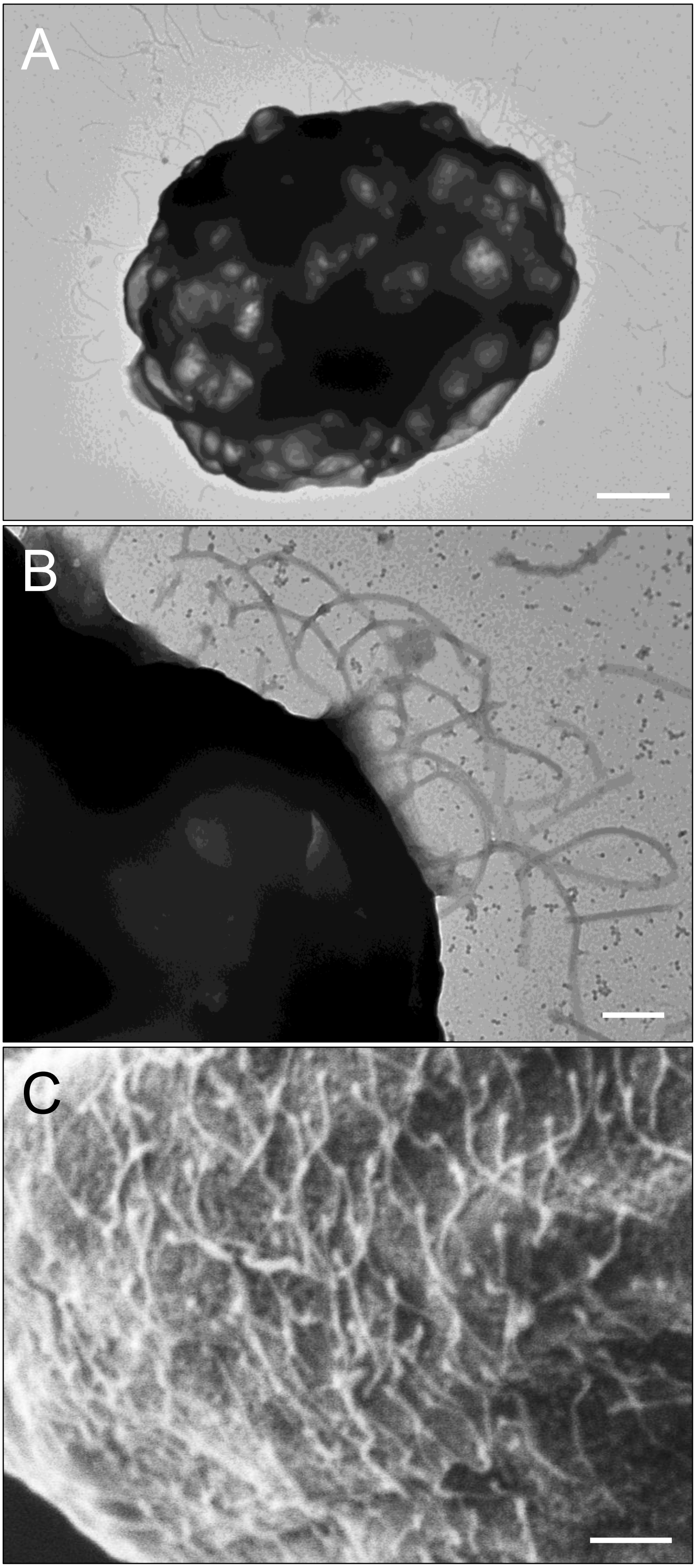


**Fig. S19.** Flagella of *Ca.* Thiovulum citatum ST-3. (**A, B**) Negative-stain transmission electron micrographs of ST-3, showing numerous flagella emerging from the cell surface. Individual flagella measure 19 to 23 nm in diameter and 1 to 2 µm in length, identifying them as flagella rather than type IV pili. (**C**) Scanning electron micrograph of the cell surface showing the dense flagellar coat over a portion of the cell. Scale bars, 1 µm (**A**), 200 nm (**B**), 500 nm (**C**).

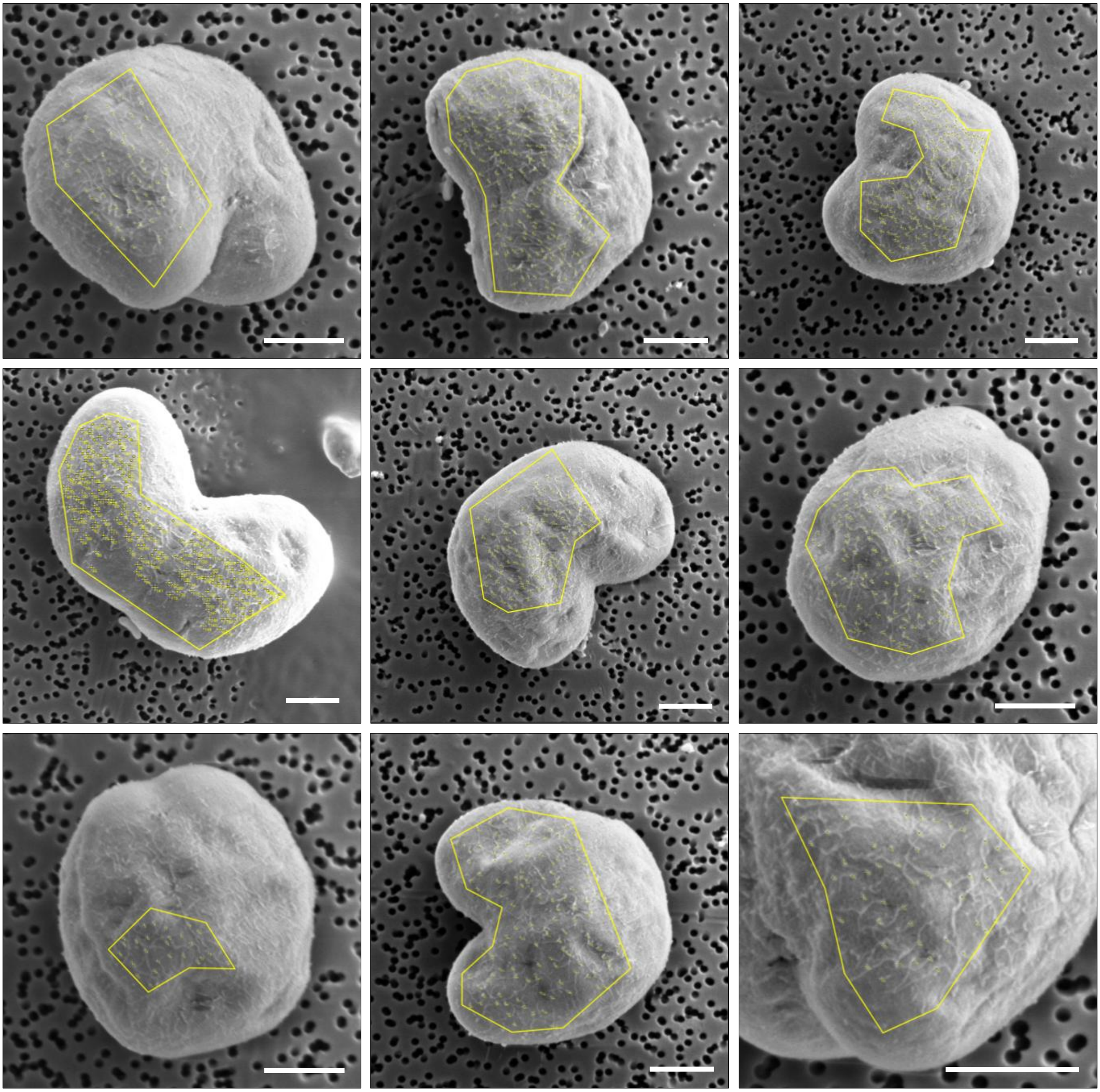

**Fig. S20.** Flagella counts from scanning electron micrographs of *Ca*. T. citatum ST-3. Nine cells, including single and dividing cells, are shown. Yellow outlines mark the regions of interest within which flagella were counted and yellow points mark individual flagella. Regions were restricted to portions of the cell surface where flagella could be clearly observed with limited deformation to the surface. Densities ranged from 4.8 to 9.6 flagella per $\mu m^2$ across the nine cells, with a mean of 7.1 ± 1.7 (mean ± SD). Counts and region areas for each cell are given in Table S7. Scale bars, 2 µm.

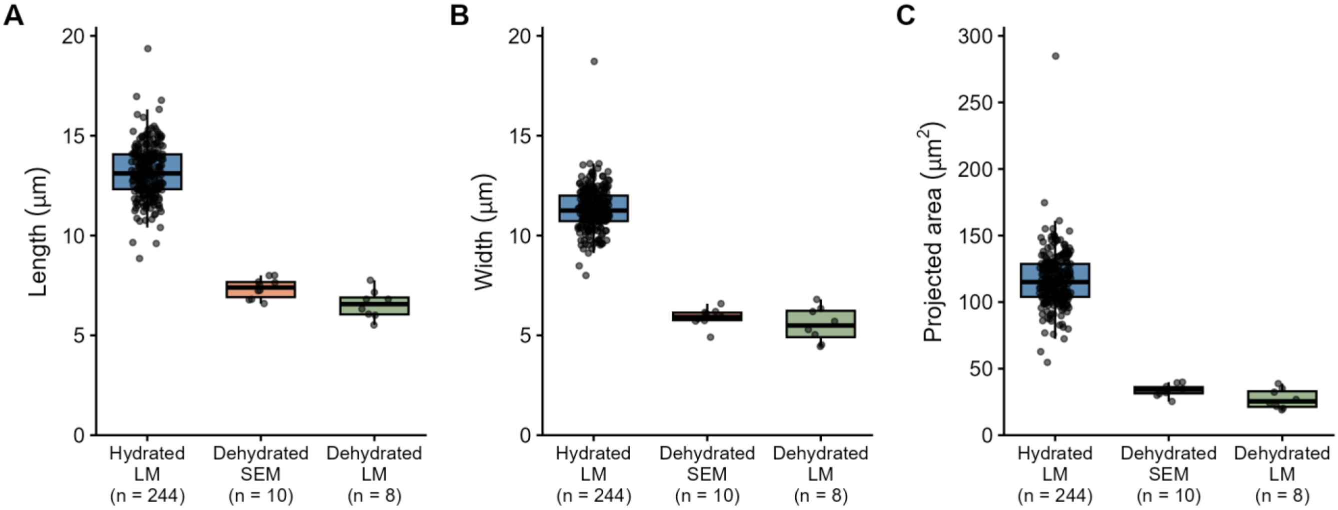


**Fig. S21.** Cell shrinkage during preparation for scanning electron microscopy. Length (A), width (B), and projected area (C) of *Ca*. Thiovulum citatum ST-3 cells measured on hydrated cells by light microscopy (LM, n = 244), on fixed and HMDS-dried cells by SEM (n = 10), and on cells from the same SEM preparation imaged by LM (n = 8). Length and width are the maximum and minimum Feret diameters. Boxes show the interquartile range and median, whiskers extend to 1.5 times the interquartile range, and points are individual cells. Preparation for SEM halved the median length (13.1 to 7.4 μm) and width (11.3 to 5.9 μm) and reduced projected area to 30 percent of the hydrated value. Cells from the SEM preparation were equally small when imaged by LM, so the shrinkage reflects sample preparation rather than the imaging method. Flagellar density measured by SEM was therefore converted to a per-cell count using dehydrated cell dimensions (Table S7).

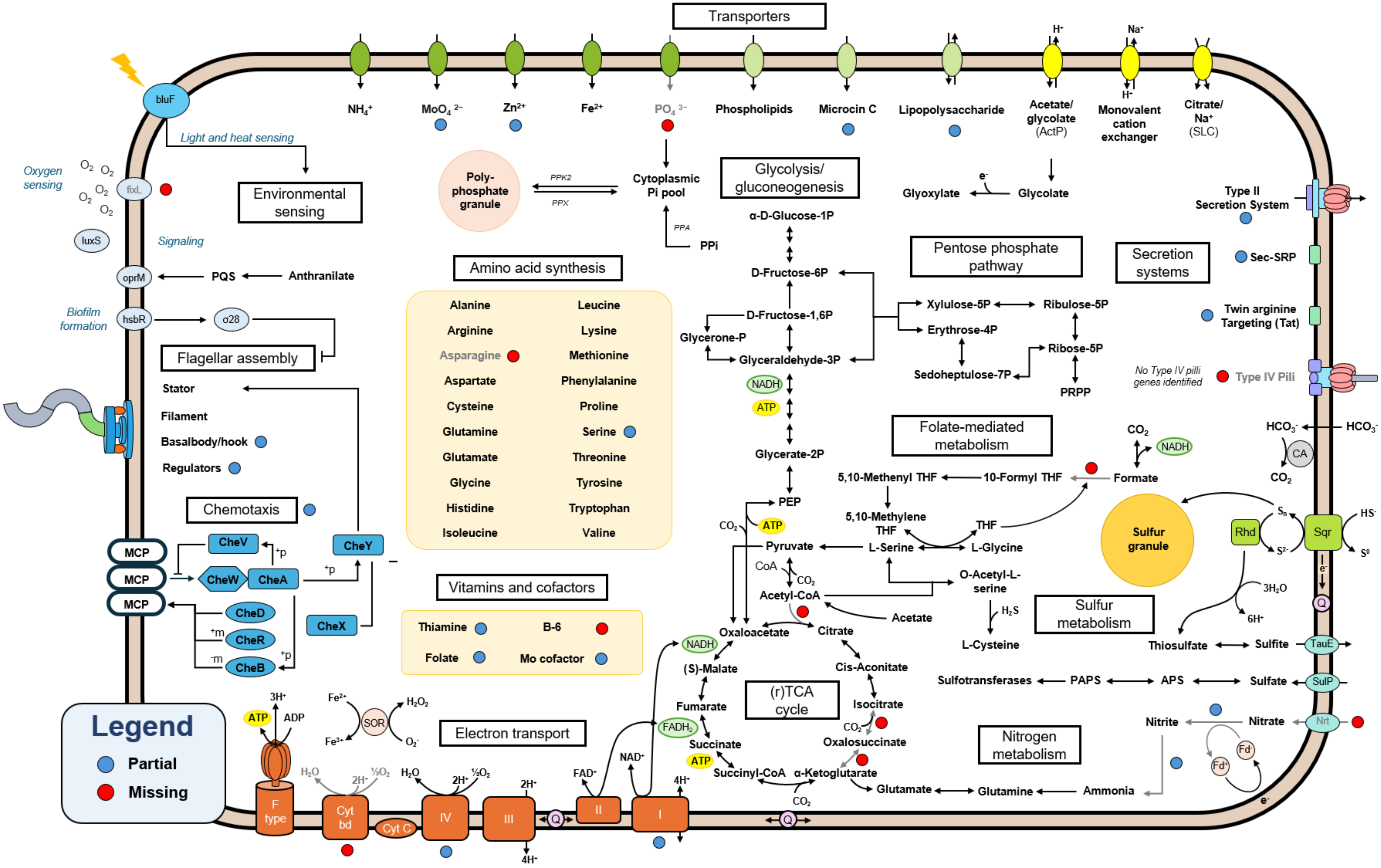


**Fig. S22.** Metabolic potential of *Ca*. T. citatum ST-3. Circles indicate partial presence (blue) or missing (red) genes. A full list of genes used to construct this figure can be found in Table S4.

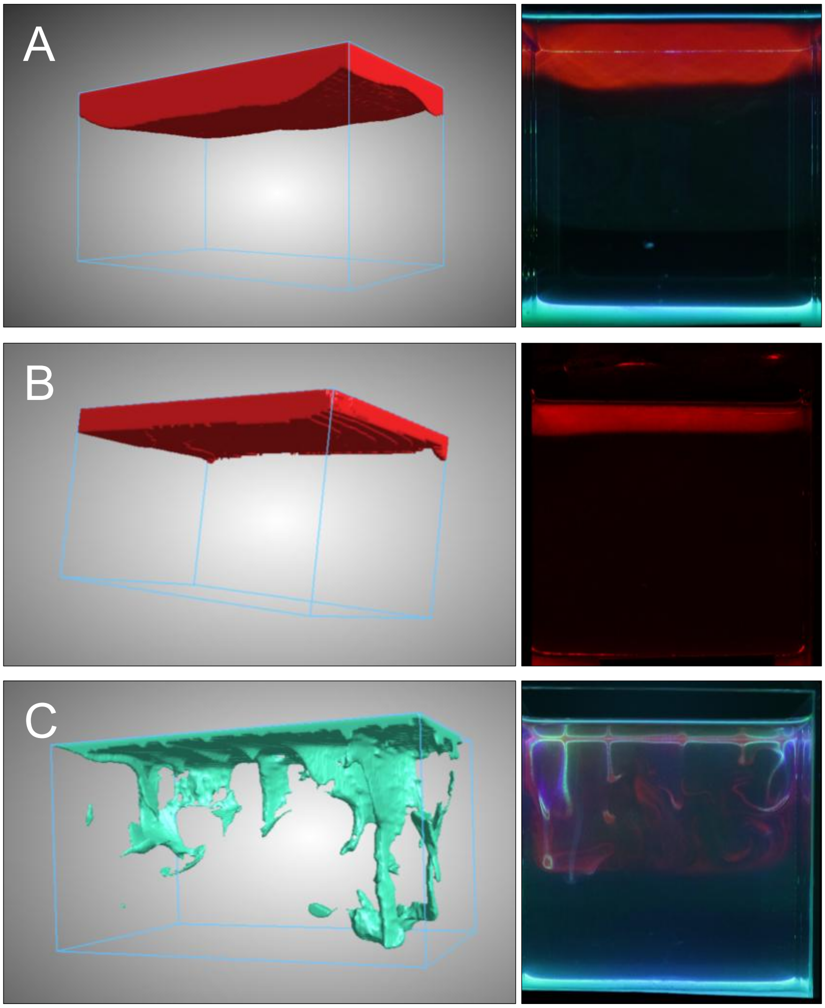


**Fig. S23.** Light-sheet reconstructions of the oxic-anoxic interface in *Ca.* Thiovulum citatum ST-3 cultures and controls. Left, segmented surfaces within the crop box used for surface-area measurement (blue outline, 60 mm depth by 100 mm width by 60 mm height). Right, corresponding raw light-sheet images, in which oxidized resazurin (pink/red) marks oxic water and the reduced dye is colorless. (**A**) Biotic control lacking ST-3. (**B**) Killed ST-3 culture. (**C**) Live ST-3 culture. The interface in both controls is nearly flat, whereas the live culture forms a continuous folded sheet with numerous descending plumes extending into the anoxic zone. Surface areas and values normalized to the flat footprint of the crop box are given in Table S8.

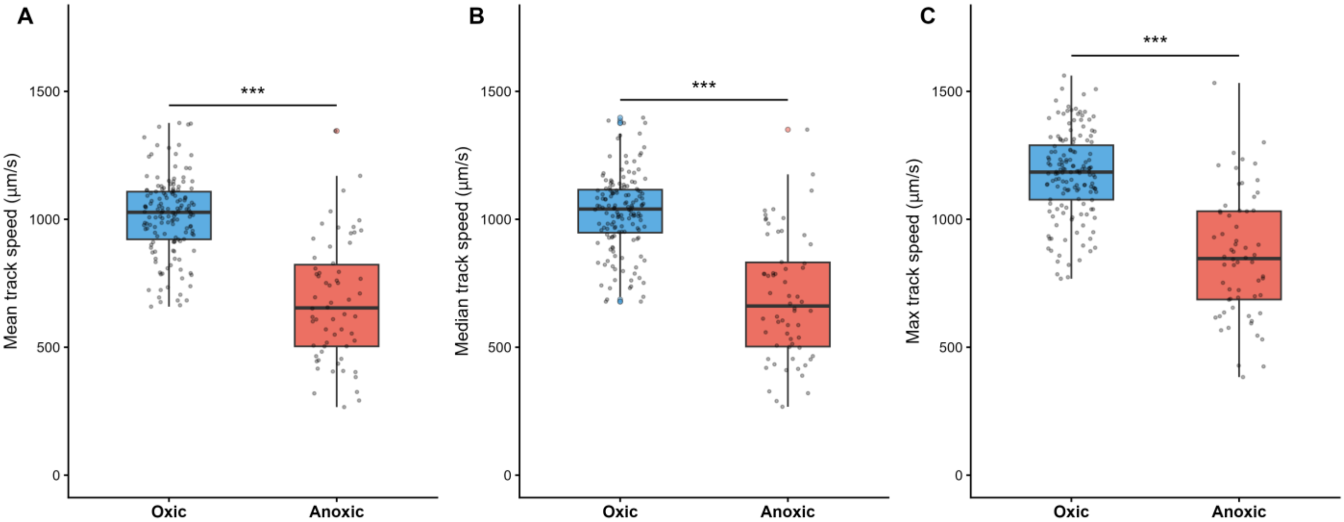


**Fig. S24.** Swimming speeds of *Ca*. T. citatum ST-3 under oxic and anoxic conditions. (**A**) Mean track speed, (**B**) median track speed, and (**C**) maximum track speed for individual cell trajectories under oxic and anoxic conditions (Table S9). Oxic n = 148 tracks, anoxic n = 62 tracks. Mean track speed under oxic conditions was 1,012 $\mu m\ s^{-1}$ compared with 679 $\mu m\ s^{-1}$ under anoxic conditions ($p = 4.6 \times 10^{-18}$). Median track speed was 1,027 $\mu m\ s^{-1}$ oxic versus 654 $\mu m\ s^{-1}$ anoxic ($p = 1.2 \times 10^{-17}$). Maximum track speed was 1,562 $\mu m\ s^{-1}$ oxic versus 1,533 $\mu m\ s^{-1}$ anoxic ($p = 7.2 \times 10^{-16}$). Asterisks indicate significant differences (Wilcoxon rank-sum test, *** $p < 0.001$).

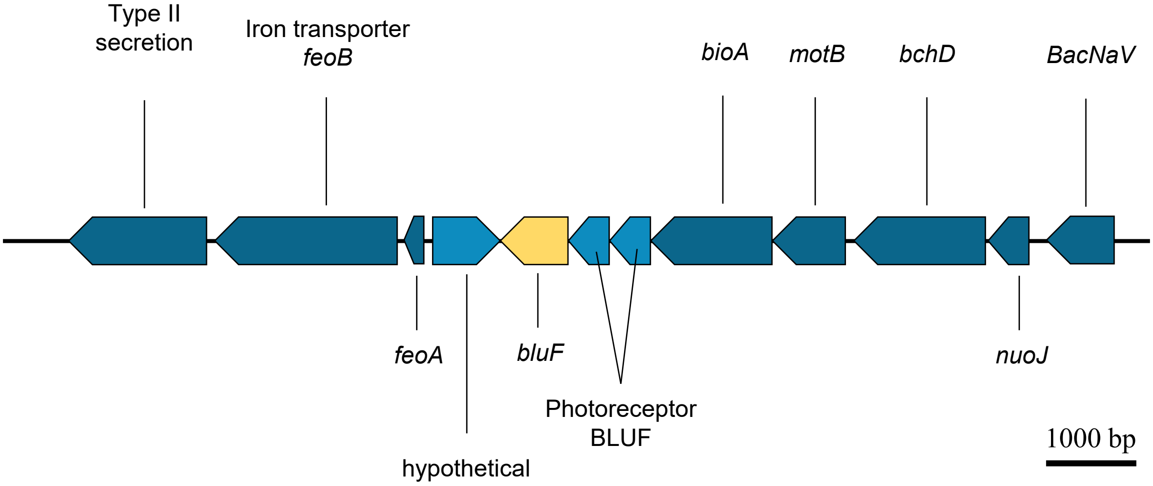



**Fig. S25.** Genomic organization of the bluF locus in *Ca*. T. citatum ST-3. Arrows indicate predicted open reading frames and their transcriptional orientation. The bluF gene (yellow) encodes a BLUF-domain (sensor of blue light using FAD) photoreceptor. Neighboring genes include a type II secretion system component, the ferrous iron transport genes feoA and feoB, a hypothetical protein, bioA (biotin biosynthesis), motB (flagellar motor), bchD (magnesium chelatase subunit), nuoJ (NADH:ubiquinone oxidoreductase), and BacNaV (bacterial voltage-gated sodium channel). The proximity of bluF to genes involved in iron acquisition, motility, and energy metabolism suggests a potential role for blue light sensing in coordinating physiological responses in *Thiovulum*. Gene map drawn to scale, scale bar is 1000 bp.

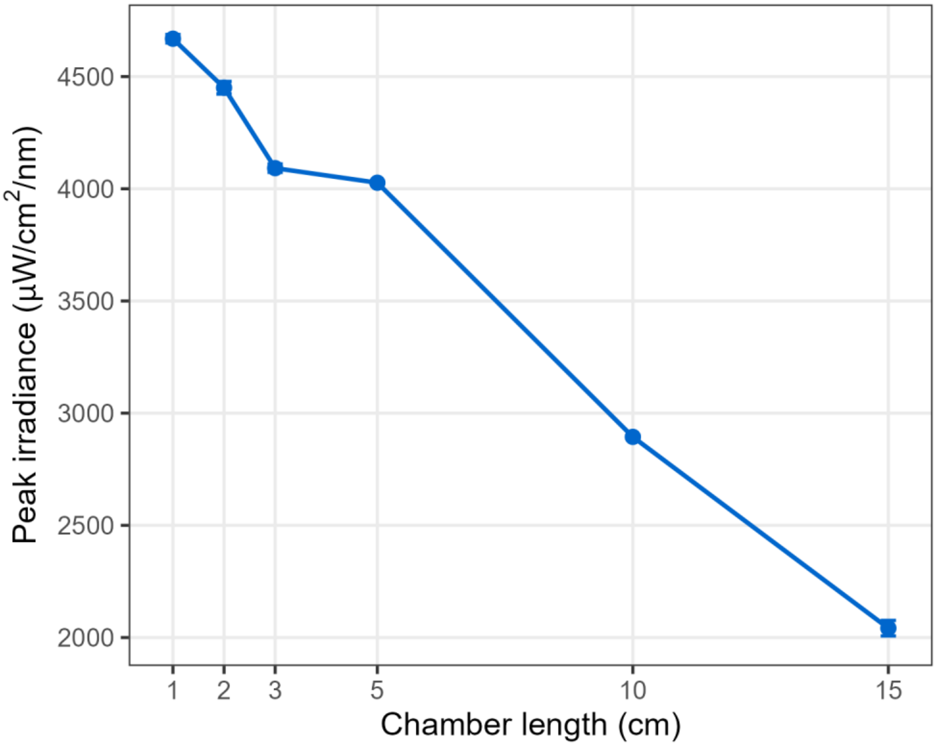


**Fig. S26.** Decrease of blue light intensity through the culture medium as observed in Video S9. Peak irradiance was measured at the far end of 3D-printed black PLA chambers of 1, 2, 3, 5, 10, and 15 cm length filled with sterile artificial seawater medium. Irradiance declined with increasing path length through absorption and scattering by the medium, from 4,669 $\mu W/cm^2/nm$ at 1 cm to 2,042 $\mu W/cm^2/nm$ at 15 cm. Peak emission was at 458 nm at every chamber length. At the 10 cm chamber length used for the phototaxis assays (Video S9), peak irradiance was 2,894 $\mu W/cm^2/nm$. Because *Ca*. T. citatum ST-3 swims in the opposite direction of the light source and this profiles shows decreasing intensity with increasing length, we can infer that ST-3 is indeed negatively phototactic.

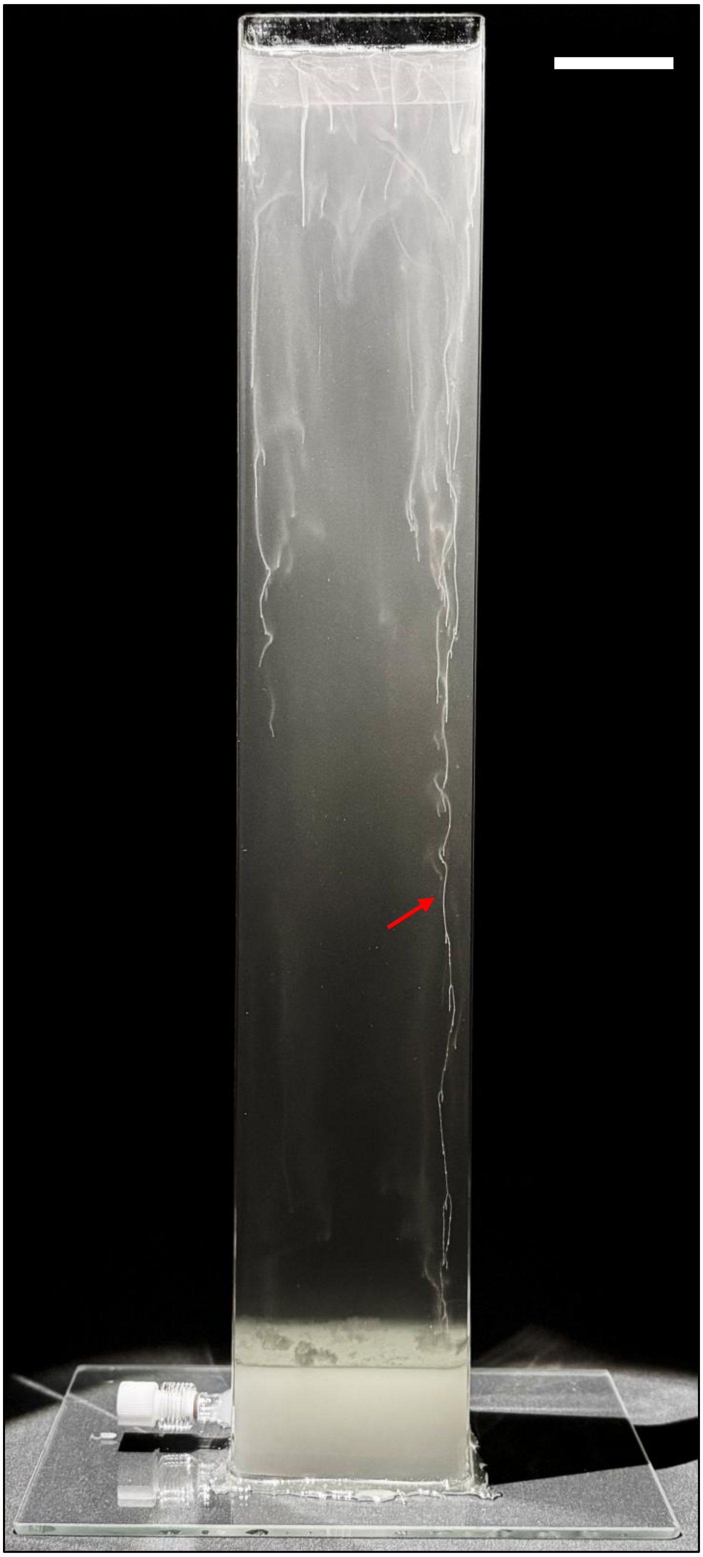

**Fig. S27.** Meter-scale bioconvection driven by *Ca*. T. citatum ST-3 in a tower aquarium with artificial media and 100 mM sulfide agarose plug. Bioconvective plumes extend over 0.57 m of the 0.62 m tower length (red arrow), demonstrating that collective swimming generates organized fluid transport at scales far exceeding individual cell size. In natural environments, this behavior may enable *Thiovulum* populations to draw oxygenated water downward into anoxic zones across centimeter-to-meter distances. Scale bar is 5 cm

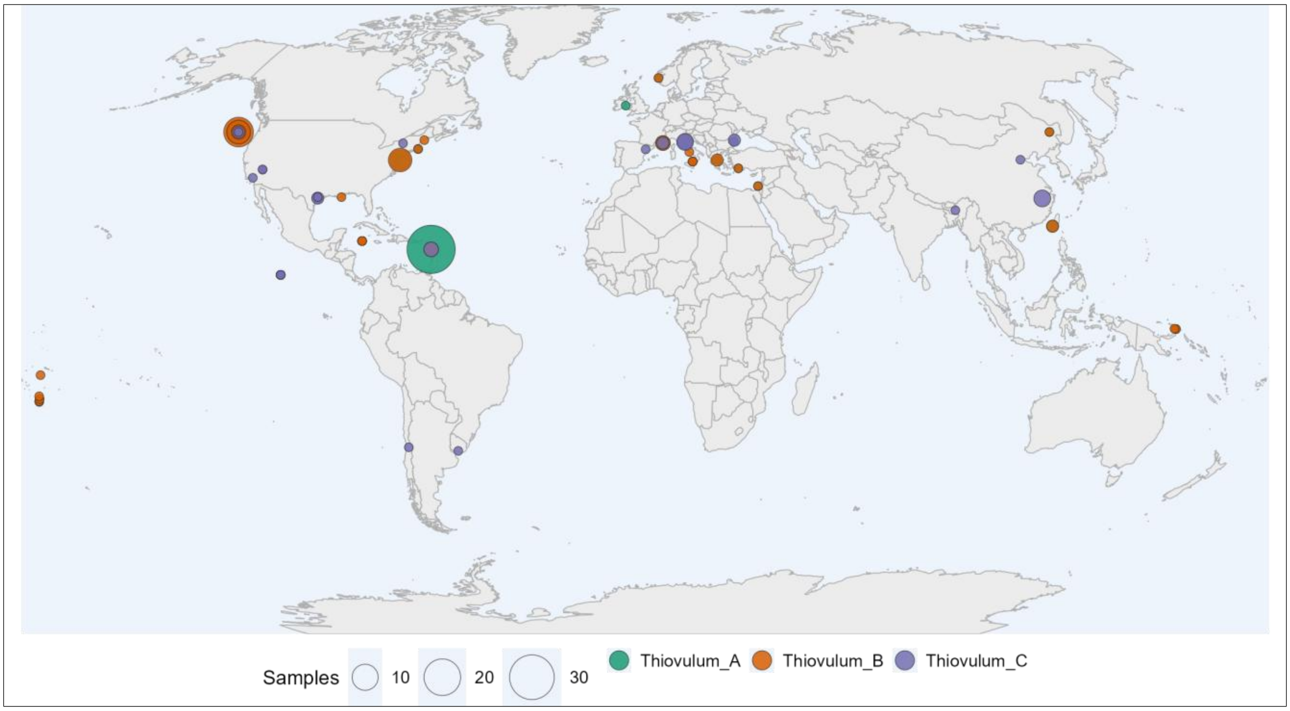


**Fig. S28.** Global distribution of *Thiovulum* lineages in publicly available metagenomes. Detections of the three GTDB genus-level clades were retrieved from Sandpiper (Woodcroft et al., 2026) and plotted at the sampling coordinates reported in the associated SRA and BioSample metadata. Point size scales with the number of metagenomes in which the clade was detected at each site. Of 204 total detections, 198 carried coordinates and are shown here (Thiovulum_A, n = 73; Thiovulum_B, n = 83; Thiovulum_C, n = 42).

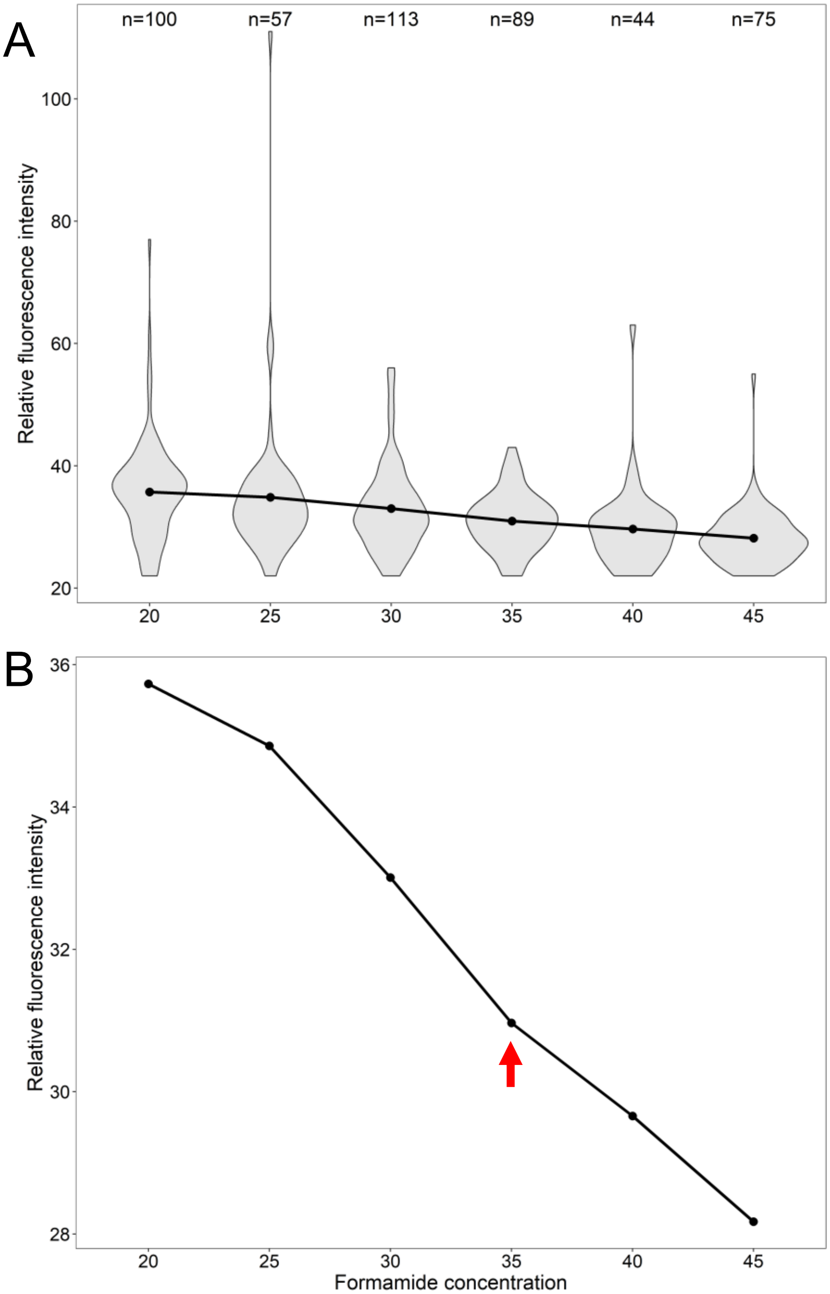


**Fig. S29.** Formamide dissociation curve for the Thio646-ST FISH probe. (**A**) Violin plots showing the distribution of relative fluorescence intensity of hybridized cells across a formamide concentration series. Black dots indicate mean values; the connecting line shows the trend across concentrations. Fluorescence decreased monotonically with increasing formamide stringency. (**B**) Mean relative fluorescence intensity as a function of formamide concentration. The probe showed a gradual decline in signal without an abrupt dissociation threshold, indicating stable hybridization across the range tested. A formamide concentration of 35% (red arrow) was selected for subsequent FISH experiments as it provided sufficient stringency to minimize nonspecific binding while retaining strong target signal.

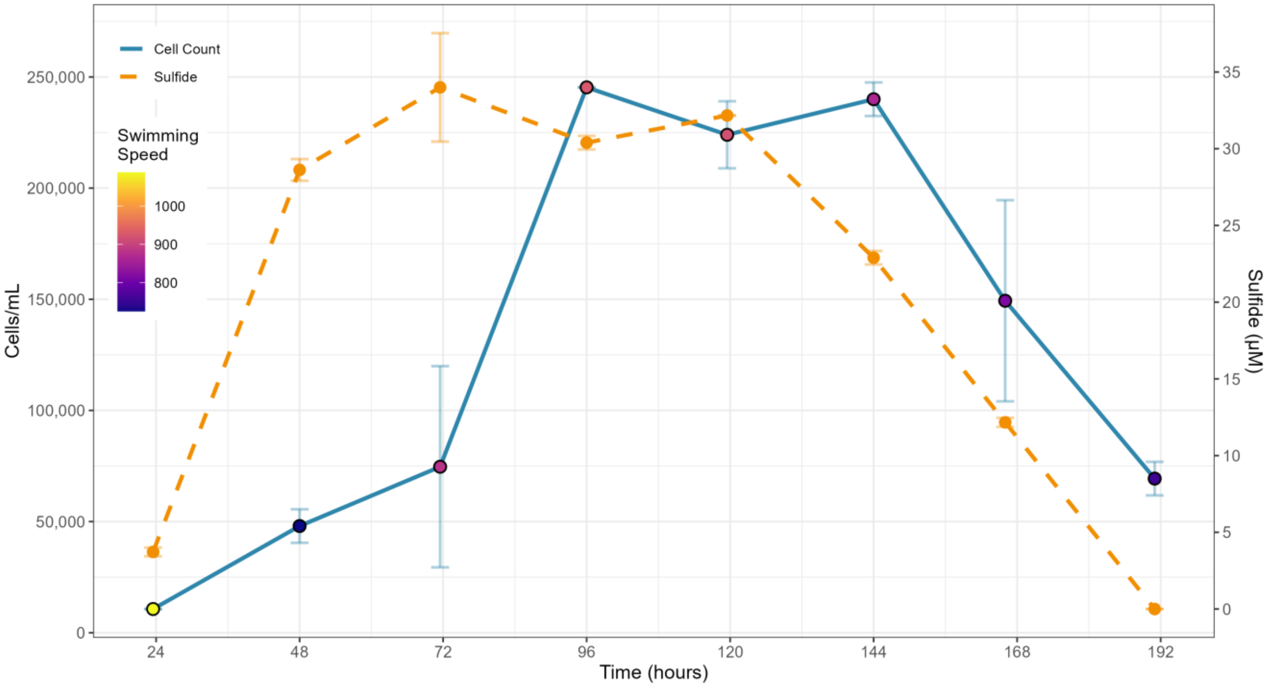


**Fig. S30.** Cell density, sulfide concentration, and average swimming speed over the course of an eight day cultivation of *Ca*. T. citatum ST-3. Cell growth lagged behind changes in sulfide concentration during exponential phase. Swimming speed was highest during early exponential growth and progressively declined as cultures entered stationary phase, coinciding with the depletion of sulfide, with the fastest swimming speeds occurring at 24 hours of inoculation, likely due to high oxygen concentrations which stimulate swimming speed in ST-3. Sulfide was measured using the Cline assay. Error bars denote standard deviations of biological replicates.
