## Supplemental text for "Fastest known bacterium powers emergent collective motility with internal respiratory membranes"

### Note 1: Historical characterization and observations of *Thiovulum*

The organism now known as *Thiovulum* was first described by Otto Müller in 1786 as *Volvox punctum*, a colorless, egg-shaped organism 10 to 25 µm in diameter (*1*). Müller mistook the intracellular sulfur globules for the daughter cell assemblages characteristic of *Volvox*, producing what is now recognized as the earliest record of intracellular sulfur globules in the literature (*2*). The organism was reclassified several times over the following century before Gustav Hinze established the genus *Thiovulum* in 1903 based on cells collected from the Gulf of Naples (*3-6*). Hinze designated two marine species on the basis of cell size and motility pattern, *Thiovulum majus* (9 to 18 µm) and *Thiovulum minus* (7 to 11 µm), noting that *T. minus* tends to lack sulfur inclusions at the pointed apical end of the cell (*7*). Hinze also noted that the movement of *Thiovulum* was extremely fast, so much so that close observation of live cells was impossible because of their rapid transit through the field of view. A small number of freshwater representatives have since been described, including *T. mülleri* and *T. hinzei*, and most recently *Candidatus* Thiovulum stygium from cave environments (*8-10*).

Early morphological work established several features of *Thiovulum* that remain central to current understanding. Hinze noted that the protoplasm sometimes extends in delicate strands throughout the cell and that *Thiovulum* possesses chromatin granules rather than a single nucleoid (*7*). Peritrichous flagellation was confirmed by staining (*11*) and later by freeze-etching (*12*) ), and elemental sulfur stored as intracytoplasmic granules was confirmed by energy-dispersive X-ray spectroscopy in cells from Caribbean mangrove sediment (*13*). Electron microscopy of *T. majus* revealed an extensive system of intracytoplasmic membranes which the author described as an “*...elaboration of the cytoplasmic membrane of the surface to form a cell membrane system with some characteristics of an endoplasmic reticulum*” (*14*). Subsequent work documented abundant membrane-bound invaginations throughout the cytoplasm and provided the most detailed physiological measurements to date on enrichment cultures, including carbon dioxide fixation rates that remain the primary quantitative data on *Thiovulum* metabolism (*15*). However, the molecular composition and physiological function of these membranes were never determined.

Swimming speeds of up to 615 µm $s^{-1}$ were recorded in swarming cells of *T. majus*, establishing *Thiovulum* as the fastest swimming bacterium known at that time (*16*). *Thiovulum* cells swim in helical paths and modulate their translational velocity by adjusting the pitch, radius, and tangential speed of the helix (*17*), and were among the first bacteria shown to orient directionally in a chemical gradient through helical klinotaxis rather than run-and-tumble chemotaxis (*18*). Microelectrode measurements within stationary veils showed that oxygen and sulfide overlap in a layer approximately 50 μm wide and that sulfide oxidation in this zone proceeds orders of magnitude faster than spontaneous chemical oxidation (*19*). The coordinated rotation of cells attached within mucous-tethered veils generates advective water flow, pulling oxygenated water downward at rates approximately 40 times greater than molecular diffusion (*20*). The honeycomb patterns observed in these veils can be explained by individual cell chemotaxis combined with the local flow fields each attached cell generates, without requiring cell-cell signaling (*21*). Other forms of collective behavior have been observed, including active dynamic veils in which coordinated cell populations appear to move in response to temporal changes in local chemical gradients (*17*). Bioconvection in *Thiovulum* was observed over a century ago, when the fountain-like circulation of cells at the surface of sulfidic cultures was described (*22*). Importantly, none of these collective behavior studies were associated with molecular identification of the organisms involved, leaving open the possibility of misattribution to *Thiovulum*.

Early molecular phylogenetic work used 5S and 16S ribosomal RNA sequences to position *Thiovulum* among the sulfur-oxidizing bacteria (*23-25*), though phylogenetic positions of the sequences used in these studies now fall outside of the *Thiovulum* genus (analysis not shown). The first genomic data for the genus were obtained through single-cell genome amplification of four individual cells collected from phototrophic mats at Elkhorn Slough, California, assembling a composite genome of approximately 2.08 Mbp covering 2,162 genes (*26*). This work confirmed the chemolithoautotrophic potential of the genus and revealed the genetic makeup for a standard flagellar apparatus, suggesting that extreme swimming speeds can be achieved using canonical flagella, though no electron microscopy was performed on these cells to observe the flagella. A partial 16S rRNA gene sequence obtained from *Thiovulum* sp. strain *karukerense* collected from Caribbean mangrove sediment showed only 93% identity to *Ca*. Thiovulum sp. ES and 88 to 96% identity across the three 16S rRNA gene sequences then available for the genus, distances that suggest the described strains may belong to at least two different genera (*13*). White veils of this strain were observed covering surfaces of several square meters on mangrove sediment at the oxic-anoxic interface near *Rhizophora mangle* roots, representing the first report of *Thiovulum* from Caribbean marine environments and demonstrating that epsilon-proteobacteria contribute alongside gamma-proteobacteria such as the *Beggiatoaceae* to sulfur-oxidizing microbial mat communities in tropical mangrove ecosystems (*13*). The cave species *Candidatus* Thiovulum stygium was more recently described from subterranean environments, revealing greater phylogenetic and metabolic diversity within the genus than previously recognized, including the first freshwater representative characterized genomically (*10*). Most recently, *Thiovulum* has been detected within an anoxic environment of the gastrovascular cavity of the reef coral *Lobophyllia hemprichii*, extending the known range of the genus to a host-associated microenvironment within an animal (*27*).

Although *Thiovulum* is among the well-studied uncultivated bacteria in terms of its ecology and behavior, all attempts to grow it on defined media have failed. The earliest successful enrichment used opposing gradients of oxygen and sulfide to support *Thiovulum* growth at 10 to 15°C for up to three weeks, though the cultures could not be maintained long-term (*28*). Subsequent efforts attempted several cultivation approaches in conjunction with physiological measurements (*15*), and later enrichments based on these methods provided DNA of closely related species for phylogenetic characterization (*24*). A comprehensive summary of historical cultivation attempts is provided by La Rivière and Schmidt (*29*). Despite these efforts spanning more than a century, no *Thiovulum* culture on defined media had been reported prior to this study.

### Note 2: Stepwise enrichment and purification of *Candidatus* Thiovulum citatum ST-3

The vast majority of microbial species have never been grown in the laboratory, leaving much of Earth’s biological and metabolic diversity inaccessible to experimental study (*30, 31*). *Thiovulum* has remained among the most conspicuous of these uncultivated organisms. Enrichment of *Candidatus* Thiovulum citatum ST-3 proceeded through four steps of progressive purification, each leveraging the distinctive biology of *Thiovulum* to separate it from contaminating organisms. In the first step, marine sediment from the campus lagoon at the University of California, Santa Barbara, USA was incubated with beef fat submerged into the sediment to simulate whale-fall conditions and stimulate microbial sulfide production (Fig. S2). White cloudy veils characteristic of *Thiovulum* colonization developed above the sediment surface within one week of the start of incubation. Lateral illumination with a flashlight greatly enhanced visualization and sampling of veils, as previously noted (*29*).

In the second step, sediment with beef fat was enclosed within 12 kDa molecular weight cutoff dialysis membrane and submerged in 0.22 µm filtered seawater (Fig. S2). This incubation design maintained *Thiovulum* growth while reducing the complexity of the open sediment system by allowing sulfide and low-molecular-weight nutrients to diffuse through the membrane while physically excluding sediment particles and larger eukaryotic organisms. *Thiovulum* cells from the first step were transferred into culture containing the sediment contained in dialysis membranes and veils of *Thiovulum* grew within 24 hours of incubation, though some protists and other small microbes remained present in the medium.

In the third step, the exceptional swimming speed, aerotaxis, and gravitaxis of *Thiovulum* was exploited to physically separate it from remaining eukaryotic contaminants. A small cotton plug was inserted into the narrowing portion of a glass Pasteur pipette. Oxic 0.22 µm filtered seawater was drawn up through the tip until the cotton was fully wetted and free of air bubbles, and the tip was sealed with petroleum jelly. Culture containing *Thiovulum* was loaded into the open end and sealed with paraffin wax film. The pipette was incubated tip-upward for 30 minutes, during which time *Thiovulum* cells swam upward through the cotton plug toward the higher oxygen concentration, driven by their gravitaxis and aerotaxis. The thin neck was then scored and broken to recover cells above the cotton, which were now free of larger organisms and substantially depleted of non-motile bacteria (Fig. S3).

In the fourth step, genome analysis of the enrichment strain and chemical characterization of the local seawater were used to transition from filtered seawater to fully defined artificial media. Cells recovered from the Pasteur pipette purification were sequenced using Illumina short-read sequencing, and the assembled draft metagenome was used to identify the metabolic capabilities and auxotrophies that guided medium design (the full reconstruction is described in Supplemental Note 3). The draft genome indicated an obligate autotroph with auxotrophies for asparagine and serine, as well as for the cofactors thiamine, folate, vitamin B6, and molybdenum cofactor. Although the genome encodes a SulP sulfate transporter, growth experiments showed that the culture does not grow without sulfate in the medium, identifying sulfate as a required component. To ensure that the artificial medium reflected the chemical environment in which ST-3 naturally grows, seawater was collected and analyzed for nitrite, nitrate, ammonium, and phosphate by flow injection analysis, and for cations and trace metals by inductively coupled plasma optical emission spectrometry (ICP-OES, Table S10). These measurements informed the formulation of an artificial seawater medium that matched local concentrations of major ions and nutrients, further supplemented with asparagine, serine, sodium bicarbonate, and sodium sulfate based on the genomic predictions (Table S4). Cells were inoculated into Griffin beakers containing 10 mM sodium sulfide in agarose plugs overlaid with the defined medium (Fig. S2), establishing opposing oxygen and sulfide gradients that supported sustained growth of *Candidatus* Thiovulum citatum ST-3 on fully defined media for the first time. The complete artificial seawater medium recipe is provided in Table S11.

A subsequent Illumina metagenome obtained from the artificial seawater culture at late exponential phase revealed that ST-3 grows in a stable community with at least six co-occurring bacterial species recovered as metagenome-assembled genomes (Table S1). These belong to the Bacteroidota (family UBA6680 and *Maribacter*), Bacillota (*Izemoplasma*), Campylobacterota (family *Arcobacteraceae*), Desulfobacterota (family JAAELO01), and Pseudomonadota (*Neptunomonas*). The culture is therefore not axenic. Mapping the reads to the seven bins assigned 11 percent of the summed read depth to ST-3, 44 percent to the *Arcobacteraceae* bin, and 38 percent to the *Neptunomonas* bin (Table S1). To confirm that the same strain was maintained through successive transfers of culture, a fluorescence *in situ* hybridization probe targeting the 16S rRNA of ST-3 was designed and validated (Thio646-ST, Fig. S29). The probe labeled only the large ovoid *Thiovulum* cells, with the co-occurring community members (Table S1) unlabeled (Fig. S4). The presence of a sulfate-reducing member of the Desulfobacterota in the culture is notable given the sulfate requirement observed in growth experiments and raises the possibility that sulfate supports the growth of this community member, which may in turn provide ST-3 with $HS^-$ and nutrients or cofactors it cannot synthesize. Whether the sulfate requirement reflects a direct biosynthetic need of ST-3 or a metabolic dependency mediated by one of the co-occurring species remains to be determined. Cultures are established with a sulfidic agarose plug that diffuses sulfide upward into the overlying medium, where it is simultaneously consumed by the community and abiotically oxidized, producing a sulfide concentration that rises during early incubation and declines as the culture matures. Cell density of ST-3, as determined by hemocytometer counts, peaked on day four at a sulfide concentration of 30 to 40 µM and declined after day six, for which reason cultures are transferred weekly (Fig. S30). ST-3 has been maintained in this way for nearly two years.

### Note 3: Genome and metabolic reconstruction of *Candidatus* Thiovulum citatum ST-3

A closed, circular genome of ST-3 was assembled from PacBio HiFi reads, comprising a single chromosome of 1,996,246 bp encoding 1,938 predicted genes (Fig. S5, Table S2). Four copies of the 16S rRNA gene and three copies of the 23S rRNA gene are consistent with a capacity for rapid ribosome synthesis (*32*). Phylogenetic analysis placed ST-3 within the genus *Thiovulum*, closely related to the single-cell assembly from Elkhorn Slough, California (Fig. S6, S7).

The genome encodes a complete reductive TCA cycle together with carbonic anhydrase for carbon fixation, consistent with autotrophic growth (Table S4). ST-3 is predicted to gain energy from the oxidation of $HS^-$ using sulfide:quinone oxidoreductase (Sqr) to feed electrons into the respiratory chain, generating the intracellular sulfur granules that give *Thiovulum* cells their characteristic white appearance (Fig. S9). As in other *Thiovulum* genomes, no known pathway for the further oxidation of elemental sulfur was identified (*10, 26*). The genome encodes a TauE sulfite exporter, consistent with the proposal that *Thiovulum* oxidizes sulfur to sulfite and exports it (*10*). Such a pathway would yield 6 electrons per $HS^-$ and forgo the approximately 274 kJ/mol of additional energy available from complete oxidation to sulfate (*33*). A high-affinity cbb3-type cytochrome c oxidase serves as the primary terminal electron sink, consistent with life under low oxygen (*34*). Nitrogen is assimilated as ammonium rather than nitrate, though a partial nitrate reductase complement parallels findings in freshwater cave *Thiovulum* (*10*). The genome further encodes transporters for ferrous iron and for the organic acids acetate, propionate, and citrate (Table S4), and predicts auxotrophies for several amino acids and cofactors that were correspondingly supplied in the defined medium (Note 2).

The genome retains every gene required for glycerophospholipid biosynthesis, fatty acid synthesis, outer membrane assembly, and the isoprenoid pathway that supplies quinone and lipid precursors for the respiratory chain (Table S4). Sec, Tat, and YidC translocation systems provide the machinery to insert proteins into a cytoplasmic membrane whose internal extensions far exceed those of a typical bacterium. The genome also encodes a layered antioxidant defense and a blue-light photosensor linked to flagellar regulation, both consistent with an organism navigating dynamic oxic-anoxic interfaces, together with luxS but no recognizable autoinducer receptor

(Table S4). The genome therefore offers no explanation for the fast motility of ST-3 in its flagellar genes, and it encodes the standard pathways for membrane lipid synthesis and protein insertion. Which genes direct the formation of the intracytoplasmic membranes remains to be determined.

### Materials and Methods

#### *Enrichment and cultivation of Candidatus Thiovulum citatum ST-3*

ST-3 was isolated from sulfidic marine sediments collected at the campus lagoon of the University of California, Santa Barbara, USA (34.4087951, -119.8464055). Cells were progressively purified through a four-stage enrichment strategy that exploited the exceptional swimming speed, aerotaxis, and gravitaxis of ST-3 to physically separate it from contaminating organisms (Note S2, Fig. S2). A defined artificial seawater medium was formulated with major ions matched to ICP-OES measurements of local seawater and organic supplements selected from metabolic reconstruction of the ST-3 genome, which lacked complete biosynthetic pathways for asparagine and serine (Table S4, S10, Note S2). Enrichment cultures were maintained at ambient room temperature (~21 °C) in 1000 mL Griffin beakers containing a sulfidic agarose plug (1% w/v agarose, 20 mM sodium sulfide nonahydrate in medium) overlaid with the defined medium, establishing opposing sulfide and oxygen gradients. The enrichment cultures were transferred weekly and have been maintained for nearly two years.

#### *Cryopreservation of cells*

Cells were cryopreserved in their native growth medium by adding dimethyl sulfoxide, bovine serum album, and trehalose directly to final concentrations of 5% (v/v), 1% (w/v), and 5% (w/v) in a final volume of 2 mL in cryovials. Samples were incubated with the cryoprotectants for 10 min at 4 °C and transferred directly to -80 °C. Vials were stored at -80 °C. For resuscitation, vials were thawed in a 28 °C water bath for 90 seconds after which cells were pelleted by spinning tubes at 4,000 x g for 3 min at 4 °C. The supernatant containing cryoprotectants was discarded, and the pellet was resuspended in fresh medium. Cultures were re-established in 400 mL Griffin beakers containing a 75 mL sulfidic agarose plug (1% w/v agarose, 5 mM sodium sulfide nonahydrate in medium) overlaid with 200 mL fresh medium supplemented with 50 mL cell-free spent medium. Spent medium was collected from a late exponential phase culture and filtered twice through 0.22 µm aPES membrane. Resuspended cells were added to the vessel and incubated at ambient temperature and cell growth was observed within 48 hours of inoculations.

#### *Extraction of high molecular weight DNA*

High molecular weight DNA for PacBio HiFi sequencing was extracted using a modified CTAB (cetyltrimethylammonium bromide) protocol (*35*). Briefly, cells from 200 mL of culture were pelleted at 5,000 rpm for 10 minutes and resuspended in CTAB extraction buffer (100 mM Na-EDTA, 100 mM sodium phosphate buffer, 100 mM Tris-HCl, 1.5 M NaCl, 1% CTAB, pH 8.0). Cells were lysed by three freeze-thaw cycles alternating between liquid nitrogen (3 min) and a 65°C water bath (10 min), followed by proteinase K digestion (0.1 mg/mL final, 37°C, 60 min) and SDS treatment (1.5% final, 65°C, 60 min with gentle inversions). Lysates were purified by two rounds of chloroform-isoamyl alcohol extraction (24:1, vol/vol), treated with RNase A (10 mg/mL, room temperature, 20 min), and subjected to a third chloroform-isoamyl alcohol extraction. DNA was precipitated with 0.7 volumes isopropanol and 0.1 volumes 3 M sodium acetate at -20°C overnight, pelleted at 16,000 RCF for 30 minutes at 4°C, washed twice with ice-cold 70% ethanol, dried by SpeedVac, and resuspended in TE buffer.

#### *Metagenome processing, binning, and genome annotation*

Genomic DNA from enrichment cultures was sequenced using two complementary approaches. Short-read sequencing was performed at SeqCenter (Pittsburgh, PA) on the Illumina NovaSeq platform, generating 2 x 151 bp paired-end reads from libraries prepared with the Illumina DNA Prep kit. Reads were quality filtered and adapter trimmed and assembled with metaSPAdes v3.15.3 (*36*). Long-read sequencing was performed at the Joint Genome Institute on the PacBio Revio platform using multiplexed libraries with >10-kb BluePippin size selection. Quality-controlled reads were assembled with metaFlye v2.9 (*37*) using the Meta and PacBio HiFi options. Binning and all downstream analyses were performed within the KBase platform (*38*). Assemblies were binned to recover metagenome-assembled genomes (MAGs) using MetaBAT2 v1.7 (*39*) for Illumina short-read assemblies and CONCOCT v1.1 (*40*) for the PacBio long-read assembly. Bins from the Illumina assembly were dereplicated and scored with DAS Tool v1.1.2 (*41*), which yielded a final set of seven bins, including ST-3. Relative abundances of the seven bins were estimated by mapping the Illumina reads to the binned contigs with CoverM in genome mode (*42*). The relative abundance of each bin was calculated as its mean read depth divided by the summed mean read depth of all seven bins, expressed as a percentage (Table S1). Reads that mapped to none of the bins (28.8 percent) were excluded from this calculation. Taxonomic assignment of all resulting bins was performed with GTDB-Tk v2.3.2 (*43*). Genome quality for both Illumina and PacBio sequencing was assessed using CheckM v1.0.18 (*44*) and QUAST v4.4 (*45*) and assigned according to the Minimum Information about a Metagenome-Assembled Genome (MIMAG) standards (*46*) (Tables S1 and S2). *Thiovulum* genomes were annotated with Prokka v1.14.5 (*47*) for gene prediction, and KEGG Orthology (KO) assignments for metabolic reconstruction were obtained with DRAM (*48*) (Table S4, Fig. S22). In the PacBio genome, ribosomal RNA genes were identified using barrnap v0.9 (*49*) with an e-value threshold of $1x10^{-3}$. The ST-3 genome contains four 16S rRNA genes (1,491 bp each), three 23S rRNA genes (2,815 bp each), and three 5S rRNA genes (110 bp each), arranged in three complete or partial operons.

#### *Genome circularization and verification*

Assembly of PacBio HiFi reads yielded a single-contig MAG for *Candidatus* Thiovulum citatum ST-3, suggesting that the genome is a closed, circular chromosome. To investigate this, PacBio HiFi reads were mapped to the draft metagenome-assembled genome of ST-3 (~1.996 Mbp, single contig) using minimap2 v2.28 (*50*) with the map-hifi preset. Unmapped reads were discarded and aligned reads were sorted and indexed using samtools v1.18 (*51*), yielding 490,755 bin-specific reads. Automated circularization with Circlator v1.5.5 (*52*) was attempted using default parameters, but the program was unable to close the contig because the draft assembly lacked the terminal redundancy, a requirement by Circlator. To test for circularity independent of overlap-based methods, we identified HiFi reads whose alignments span both termini of the linear contig using pysam v0.22.1 (https://github.com/pysam-developers/pysam). A total of 1,853 reads carried split alignments all with maximum mapping quality (MAPQ = 60). For each bridging read, the sum of the two aligned segments equaled the full read length to within ±16 bp (median difference of 0 bp), confirming that the reads tile the junction without gaps or overlapping redundancy. Pairwise comparison of the first and last 5-30 kb of the contig showed 27-28% nucleotide identity, indistinguishable from random expectation, further ruling out a duplicated terminal overlap. The genome was rotated to begin upstream of a 16S rRNA gene identified by barrnap v0.9 (*49*), and HiFi reads were remapped to the final assembly to verify coverage continuity. Per-base read depth was calculated using samtools depth for primary alignments filtered at MAPQ ≥ 20 and base quality ≥ 10; coverage was plotted genome-wide and across the circular junction (±10 kb flanking the contig boundary) with a 1-kb rolling median applied to the genome-wide trace. Coverage was continuous across the junction with no discontinuity, confirming a single closed circular chromosome of 1,996,246 bp (Fig. S5).

#### *Phylogenetic analysis*

A maximum-likelihood phylogenomic tree was built using 56 near-universal single-copy marker proteins (*53*). The marker sequences from representative genomes of Campylobacterota and outgroups (Pseudomonadota) were extracted using hmmsearch in HMMER v3.4 and aligned with MAFFT using the L-INS-i algorithm (*54*). Ambiguous alignment positions were removed with trimAl (-gt 0.1) (*55*). A phylogenetic tree was built from the concatenated alignment using IQ-TREE v2.2.6 (*56*) and the LG+F+I+R6 model, as selected by ModelFinder based on the Bayesian information criterion (*57*). SH-aLRT and ultrafast bootstrap support values were calculated from 1000 replicates.

Average nucleotide identity (ANI) was computed with FastANI (*58*) using the KBase app Compute ANI with FastANI v0.1.3 (*38*). FastANI estimates whole-genome ANI without alignment from MinHash-based orthologous mappings, and values near 95% are the accepted threshold for prokaryotic species demarcation (*58*). Pairwise ANI values were exported from KBase and visualized as a heatmap in R v4.4.2.

#### *Fluorescence in situ hybridization*

Double-labeled oligonucleotide probes for FISH (DOPE-FISH) (*59*) were purchased from Integrated DNA Technologies (Coralville, IA). To specifically target *Candidatus* Thiovulum citatum ST-3, a new probe (Thio646-ST, 5’-CCCTTCCGAACTCTAGACTA-3’) was designed targeting the 646 nt region of the 16S rRNA (per *E. coli* position). The probe was designed manually using ARB (*60*) and then evaluated *in silico* using DECIPHER v3 (*61*) in R and the TestProbe tool (v3.0) using the SSU r138.2 SILVA database (*62*). TestProbe showed a single hit to *Thiovulum* sp. ES, an organism with a species level similarity to ST-3 (Fig. S4). Optimal hybridization stringency was determined by formamide series (Fig. S29), with a final working concentration of 35% formamide. The general bacterial probe EUB338 (*63*) labeled with Cy3 at the 5’ and 3’ ends was used as a positive control, and the nonsense probe NON338 labeled with Cy5 was used as a negative control (*64*). The epsilon-proteobacterial probe EPS914 (*65*) labeled with Cy5 was used to confirm placement within the Campylobacterota. Thio646-ST was labeled with Cy5 at both the 5’ and 3’ ends.

Cells were fixed in 2% paraformaldehyde at room temperature for 60 minutes, pelleted at 15,000 x g for 5 minutes, and washed twice in 1x PBS. Fixed cells were applied to PTFE-coated glass slides (Electron Microscopy Sciences, Morgantown, PA) and dehydrated using an increasing ethanol series (3 min each in 50%, 80%, and 96% ethanol). Hybridization was carried out at 46°C for 3 hours in a humid chamber at 35% formamide with a final probe concentration of 50 µM. Slides were washed in pre-warmed buffer (0.70 mL 5 M NaCl, 1 mL 1 M Tris-HCl, 0.5 mL 0.5 M EDTA, to 50 mL with ultrapure water) at 48°C for 10 minutes, briefly dipped in ice-cold ultrapure water, and immediately air-dried. Cells were counterstained with DAPI in Citifluor mounting medium and imaged using a Leica DMi8 inverted microscope (Wetzlar, Germany) equipped with a Leica K8 sCMOS camera using a HC PL APO 63x/1.20 W CORR CS2 (water immersion) objective. DAPI was visualized with a 405 nm LED excitation and LED 405 filter cube, Cy3-labeled probes with a RHOD filter cube, and Cy5-labeled probes with a Y5 filter cube. Images were acquired and processed using Leica LAS X.

#### *Cell morphology*

Cell dimensions were measured manually from DIC microscopy images using Fiji (*66*). Scale calibration was applied automatically from the metadata embedded in the Leica .lif files. Individual cells were traced using the freehand selection tool, and Fiji’s built-in Feret diameter measurements were used to extract cell length (Feret, the longest caliper distance) and width (MinFeret, the shortest caliper distance), along with the enclosed area. All ROIs were stored in the ROI Manager for verification, and measurements were exported as a CSV file for downstream analysis. Outliers were removed using the interquartile range method (1.5 x IQR), and summary statistics were calculated for length, width, and area (Fig. S11).

#### *Motility measurements*

For speed measurements, 60 µL of cell culture was placed in an Ibidi µ-Slide VI 0.1 (Gräfelfing, Germany) and observations of cells made in the channels (100 µm channel height).

Swimming speeds were measured by transmitted-light microscopy on a Leica DMi8 inverted microscope fitted with either an HC PL FLUOTAR 5x/0.15 or an HC PL FLUOTAR L 20x/0.40, and a Leica K8 sCMOS camera (1 ms exposure, 16-bit, 2x2 binning), giving pixel sizes of 2.60 µm and 0.65 µm respectively. Time series were acquired in Leica LAS X and exported as calibrated 16-bit TIFF stacks. Stationary background was removed by subtracting each frame from the average intensity projection of the full series. Cells were detected and linked with TrackMate (*67*) in Fiji (*66*) using the Laplacian-of-Gaussian detector (radius 7.0 µm) and the Simple Sparse LAP tracker. The maximum linking distance was set to 60 µm, corresponding to 1.2x the displacement expected of the fastest cells, and gap closing was permitted across a single missed frame at half that distance (30 µm). Track splitting and merging were disabled. Tracks were filtered in Python to remove artefacts of false linking, such as tracks shorter than 10 frames, tracks with a speed skewness (mean − median)/mean above 0.75, tracks with a minimum-to-maximum speed ratio below 0.2, tracks with a mean turning angle above 45°, and tracks with a mean speed below 50 µm/s were excluded. Speeds were computed by TrackMate from frame-to-frame displacements in calibrated units. All analysis scripts, filtering parameters, and per-stage track counts are available at https://github.com/georgeschaible/swimming-speed-pipeline.

Swimming speed measurements of ST-3 cells under controlled atmospheres were imaged in Ibidi µ-Slides placed inside a custom 3D-printed gas-exchange chamber sealed with microscope slides and a rubber O-ring. Chamber design files are available at https://github.com/georgeschaible/swimming-speed-pipeline. For the oxic condition, 50 mL of culture was bubbled with air for 10 min before loading, and the chamber was maintained under continuous air flow throughout imaging. For the anoxic condition, sodium dithionite was added to the sample to a final concentration of 1 mM and the chamber was flushed with nitrogen for 10 min before imaging, with flow maintained during acquisition. Imaging began within 5 min after loading in both cases. Trajectories were extracted and filtered as described above, and mean track speeds were compared between conditions using a Wilcoxon rank-sum test in R (v4.4.2).

#### *Speed comparison across organisms*

To contextualize the swimming performance of *Candidatus* Thiovulum citatum ST-3, we compiled published swimming speeds for representative organisms spanning bacterial, archaeal, and eukaryotic microorganisms (Fig. 1). Body lengths per second were calculated by dividing the reported speed by the reported body length for each organism. The following values were used. *Mycoplasma mobile*, 4.5 µm/s, body length 0.6 µm, 7 BL/s (*68*). *Escherichia coli*, 66 µm/s, body length 2 µm, 33 BL/s (*69*). *Helicobacter pylori*, 27 µm/s, body length 3 µm, 9 BL/s (*70*). *Vibrio alginolyticus*, 150 µm/s, body length 2 µm, 75 BL/s (*71*). *Thiovulum majus*, 615 µm/s, body length 15 µm, 41 BL/s (*16*). *Candidatus* Ovobacter propellens, maximum 1,000 µm/s, body length 4.5 µm, 222 BL/s (*72*). *Ca*. T. citatum ST-3 maximum 1,861 µm/s, body length 13 µm, 143 BL/s (this study). *Halobacterium salinarum*, 10 µm/s, body length 10 µm, 1 BL/s (*69*). *Pyrococcus furiosus*, 110 µm/s, body length 2.5 µm, 44 BL/s (*69*). *Methanocaldococcus jannaschii*, 589 µm/s, body length 1.5 µm, 393 BL/s (*69*). *Methanocaldococcus villosus*, 468 µm/s, body length 1 µm, 468 BL/s (*69*). *Chlamydomonas reinhardtii*, 174 µm/s, body length 10 µm, 17 BL/s (*73*). *Paramecium caudatum*, 1,000 µm/s, body length 250 µm, 4 BL/s (*74, 75*). *Ca*. O. propellens is included although no molecular data are available to confirm its classification as a bacterium (*72, 76*).

#### *Scanning electron microscopy*

Cells were fixed in 2.5% glutaraldehyde and 4% paraformaldehyde in seawater for 60 minutes at room temperature. Fixed cells were rinsed twice with sterile 0.22 µm filtered 1x PBS and collected onto a 0.22 µm polycarbonate filter supported by 2.0 µm polycarbonate filter using a Wheaton 25 mm filtration apparatus (Millville, New Jersey). Cells on filters were rinsed with 10 mL of 0.22 µm filtered 1x PBS, followed by stepwise transition from PBS to water (1:1 and 1:2 PBS to water). Samples were dehydrated through a graded ethanol series (10%, 20%, 30%, 40%, 50%, 60%, 70%, 80%, 90%, 95%, 3 min each, then 100% ethanol three times for 5 min each), ensuring that samples remained submerged throughout. Ethanol was replaced by hexamethyldisilazane (HMDS) through a 1:1 ethanol to HMDS transition (5 min) followed by two changes of 100% HMDS (5 min each), with the final change allowed to evaporate at ambient pressure (*77*). Dried filters were mounted on aluminum stubs with carbon tape and sputter-coated with approximately 10 nm of gold. Samples were imaged on a Thermo Fisher Apreo C scanning electron microscope (Brno, Czech Republic) at 5 kV and 0.20 nA using the Everhart-Thornley detector (ETD) at a working distance of 4 mm.

Flagellar density and the cell surface area used to convert it to a per-cell count were both measured from SEM micrographs. Although cell size is otherwise reported from DIC microscopy of hydrated cells (Fig. S11), the flagella calculation requires a cell size measured in the same dehydrated state as the density, since cells shrink during SEM preparation and a density measured on a shrunken cell cannot be applied to a hydrated cell size (Fig. S21). Micrographs in which individual flagella could be resolved were analyzed in Fiji (*66*), and flagellar density was measured by manually marking the points at which flagella emerge from the cell surface within a defined region using the multipoint tool, with density calculated as the number of emergence points per unit area (flagella per $µm^2$). Density was measured across 9 cells and surface area measured separately on 10 non-dividing cells, whose length and width were obtained from Feret diameters and used to compute the surface area of a prolate spheroid. Per-cell flagellar totals were estimated as the product of the mean density and the mean interphase surface area, both in the SEM frame (Fig. S20, Table S7).

#### *Raman spectroscopy*

Fixed cells (2% paraformaldehyde) were deposited onto a mirrored stainless steel slide and rinsed with ultrapure water to remove residual salts. Slides were air-dried before analysis. Raman spectra were collected using a mIRage optical photothermal infrared (O-PTIR) microscope equipped with a Raman module (Photothermal Spectroscopy Corp., Santa Barbara, CA) with a 532 nm excitation laser through a 40x dry objective (NA = 0.78). Spectra were acquired over the range 180 to 3,300 $cm^{-1}$ with three accumulations of 10 seconds each at 3.5% laser power (5 mW). Spectral preprocessing was performed in R (v4.4.2) using the Alkahest package (*78*). Spectra were smoothed using the Savitzky-Golay algorithm (*79*), followed by background subtraction and baseline correction using the rolling ball method (*80*). Spectra were compared to an elemental sulfur reference standard (ID R040135) from the RRUFF database (*81*).

#### *Transmission electron microscopy*

Live cells were stained with saturated Safranin-O for visualization, concentrated by repeated low-speed centrifugation (500 x g, 2 min 30 s), and embedded in 2% low melting point agarose (EMS Super Fine Resolution). Agarose-embedded cells were fixed in 2.5% glutaraldehyde and 2% paraformaldehyde in native media for 60 minutes at room temperature. Fixed samples were rinsed three times for 5 minutes each in culture medium and post-fixed in 1% osmium tetroxide with 1.6% potassium ferricyanide for 60 minutes. Samples were dehydrated through a graded acetone series (35%, 50%, 70%, 80%, 95%, 100%, 100%, 100% acetone) and infiltrated with Epon resin containing BDMA accelerator through a graded series (2:1, 1:1, 1:2 acetone to resin), followed by three changes of pure resin over approximately 6 hours. Samples were flat embedded in molds and polymerized at 60°C for 48 hours. Thin sections of 70 nm were cut and mounted on formvar-coated slot grids and stained for 5 minutes in 2% uranyl acetate followed eight 1-minute rinses in ultrapure water, then a 1-minute lead citrate stain followed by four 1-minute rinses in ultrapure water and air dried. Grids were imaged using a JEOL 1230 TEM at 80 kV (NRI-MCDB Microscopy Facility) or a Thermo Scientific Talos F200X at 200 kV (MRL Facility), both located at the University of California, Santa Barbara.

#### *Expansion microscopy and immunohistochemistry*

Live cells were incubated with FM 1-43FX (10 µg/mL, Invitrogen) for 20 minutes and fixed in 1% paraformaldehyde at room temperature for 60 minutes. Fixed cells were washed three times in 1x PBS to remove residual fixative and mounted on 6 mm round coverslips coated with 0.1% poly-L-lysine. Expansion microscopy was performed by developing a protocol that combines methacrolein-based universal biomolecule anchoring from the Magnify method (*82*) with a mechanically robust gel formulation adapted from U-ExM (*83, 84*). The gel monomer solution consisted of 20% sodium acrylate, 10% acrylamide, 2% N,N-dimethylacrylamide, and 0.04% N,N’-methylenebisacrylamide in 1x PBS with 1% NaCl. Immediately before use, 4-hydroxy-TEMPO (0.001%), methacrolein (0.1%), TEMED (0.1%), and ammonium persulfate (0.2%) were added sequentially. Methacrolein served as a universal biomolecule anchor, enabling single-step retention of proteins, lipids, and nucleic acids without a separate anchoring incubation (Table S12). Ten microliters of the activated monomer solution was deposited onto parafilm over an ice-cold aluminum block, and coverslips were placed cell-side down onto the droplets. Gels were polymerized on ice for 30 minutes and then transferred to a humidity chamber at 37°C overnight (12 to 16 hours). Polymerized gels were denatured in buffer containing 200 mM SDS, 200 mM NaCl, and 50 mM Tris-HCl (pH 9.0) at 95°C for 1.5 hours. Gels were washed twice with 1x PBS and expanded by three rounds of incubation in ultrapure water with intermediate PBS washes, followed by a final expansion in ultrapure water for 30 minutes or overnight at 4°C.

For immunostaining, expanded gels were shrunk by washing three times in 1x PBS (10 min each). Gels were incubated with primary antibody in antibody incubation buffer (3% BSA, 0.1% Tween-20 in 1x PBS) for 48 to 72 hours at 4 °C with agitation in the dark. ATP synthase was labeled with a mouse IgG1 monoclonal antibody against ATP synthase subunit beta (clone 3D5, Invitrogen) diluted 1:500 from a 2 mg/mL stock to a final concentration of 4 µg/mL, and ribosomes were labeled with a rabbit polyclonal antibody against *Escherichia coli* rpsB (PA5-117501, ThermoFisher) diluted 1:500 from a 1 mg/mL stock to a final concentration of 2 µg/mL. Gels were washed three times with 1x PBS containing 0.1% Tween-20 (10 min each) and incubated overnight at 4 °C with agitation in the dark with the appropriate secondary antibody in antibody incubation buffer, goat anti-mouse IgG (H+L) conjugated to Cy5 for ATP synthase and goat anti-rabbit IgG (H+L) conjugated to Cy5 for ribosomes, each diluted 1:500 from a 2 mg/mL stock to a final concentration of 4 µg/mL. ATP synthase and ribosomes were labeled in separate gels because both secondary antibodies carried the same fluorophore. Controls were processed identically except that the primary antibody incubation was omitted, and these secondary-only gels confirmed that the observed signal required the primary antibody. After three additional washes, gels were re-expanded in ultrapure water containing Hoechst (2 µg/mL) and FM 1-43FX (10 µg/mL). Expanded gels were mounted in Ibidi µ-Slide 2-well chambers coated with 0.1% poly-L-lysine. All samples were imaged on an Abberior Instruments STED microscope in confocal mode at the NRI-MCDB Microscopy Facility, University of California, Santa Barbara. Expanded gels were imaged with a 63x oil objective (NA 1.42). Channels were acquired sequentially using the instrument dye presets, with Hoechst excited at 405 nm, FM 1-43FX excited at 485 nm using the FITC configuration, and Cy5 excited at 640 nm. The linear expansion factor was approximately 4-5x, estimated by comparing the dimensions of expanded cells with the mean dimensions of unexpanded cells measured by DIC microscopy (Fig. S11). Scale bars on images of expanded cells show the imaged size and are not corrected for expansion.

#### *Three-dimensional reconstruction and membrane surface area*

Confocal z-stacks of expanded cells stained with FM 1-43FX were acquired as described above. One non-dividing cell and one dividing cell were reconstructed, and each stack contained the whole cell. The cell envelope, the ICM, and the dye-free voids interpreted as sulfur granules were segmented manually in Dragonfly 3D World v2025.1 (Comet Technologies Canada Inc., Montreal, Canada) under a non-commercial license. Surface areas of the segmented envelope and ICM were calculated in Dragonfly with both the Lindblad and the Lorensen methods (*85, 86*), which gave enlargement values of 4.77 and 4.73 for the non-dividing cell (Table S5). Enlargement of the membrane surface was calculated as the combined area of the envelope and the ICM divided by the area of the envelope. Because this is a ratio of areas measured in the same expanded cell, it does not depend on the expansion factor, assuming isotropic expansion. The areas in Table S5 are in expanded units.

#### *Respiratory activity staining with CTC*

Respiratory activity was localized using 5-cyano-2,3-ditolyl tetrazolium chloride (CTC), which is reduced to insoluble fluorescent formazan by active electron transport. ST-3 cells were incubated with 0.1 mM CTC, 1 µg/mL Hoechst, and 10 µg/mL FM 1-43FX for 30 min at ambient temperature (~21 °C) in the dark, fixed with 1% paraformaldehyde for 10 min, washed twice in 1x PBS, and applied to slides coated with 0.1% poly-L-lysine. Kill controls were prepared by pre-incubating cells with 1% paraformaldehyde for 20 min before addition of CTC and were processed identically. Images were acquired on the Abberior Instruments STED microscope in confocal mode at the NRI-MCDB Microscopy Facility, University of California, Santa Barbara using a 561 nm excitation and a 63x oil objective (NA 1.42).

#### *Bioenergetics calculations*

Cellular energetics were estimated from the oxygen uptake rate of a *Thiovulum* veil, $2.6 \times 10^{-16}$ mol $O_2$ $cell^{-1}$ $s^{-1}$ (*19*). All parameters, values, and derivations are given in Table S6. Oxygen uptake was converted to electron, sulfide oxidation, proton, and ATP fluxes assuming 4 electrons per $O_2$, 6 electrons per sulfide oxidized to sulfite, 3 protons translocated per electron, and 4 protons per ATP, with half of the proton flux assigned to ATP synthesis. Available power was calculated from the sulfide oxidation rate and the standard free energy of sulfide oxidation to sulfite, −523 kJ $mol^{-1}$ (*33*). As an independent cross-check, the $CO_2$ fixation rate of *Thiovulum sp.* was converted to electron demand via the reductive TCA cycle (*15*). Cells were modeled as prolate ellipsoids with the average dimensions of ST-3 (Fig. S11) and a density of 1.1 g $cm^{-3}$. Total respiratory membrane area was calculated by applying the ICM expansion factor (Table S5) to the outer surface area. Per-gene values were calculated from the number of protein-coding genes in a single genome copy. These values are upper bounds because the ploidy of ST-3 is unknown. Swimming power was estimated from Stokes drag ($P = 6\pi\mu rv^2$) on a sphere of equal volume, divided by a propulsion efficiency of 2 to 10% (*87*). Reference values for average bacteria and eukaryotes (protist) were taken from the literature (*88*).

#### *Light-sheet imaging and surface-area quantification of ST-3 veils*

Three replicate ST-3 cultures were grown in 1,800 mL rectangular (110 x 130 x 150 mm) glass aquaria containing 1 percent (w/v) agarose made with 20 mM sodium sulfide, overlaid with defined seawater medium (Table S11) supplemented with 1 µM resazurin. A biotic control was inoculated with medium from a dead ST-3 culture to enrich co-occurring microbes without ST-3 (Table S1). A ST-3 kill control was prepared by adding glutaraldehyde to a final concentration of 1% w/v. Vessels were imaged daily for seven days in a darkened room on a custom light-sheet macroscope consisting of a Canon R100 camera (Melville, NY) with 450 nm and 532 nm plane lasers (Laserland, Besram Technology Inc., Wuhan, China) on a motorized stage. The laser was moved 150 mm at 6 mm per second while the camera recorded 4K video at 24 frames per second, giving a 25 second scan. Frames were extracted in Fiji (*66*) and axial scan aberrations were corrected with BigWarp (*89*). Segmentations were performed in Dragonfly 3D World v2025.1 (Comet Technologies Canada Inc., Montreal, Canada) and cropped by intersection with a fixed box of 60 x 60 x 100 mm centered on the oxic-anoxic interface. Surface area was computed by both the Lindblad and the Lorensen methods (*85, 86*). Comparisons are drawn from day 4 for ST-3 cultures, when veil area was greatest, and from day 2 and day 5 for the biotic and kill controls, respectively.

#### *Oxygen microsensor measurements*

Dissolved oxygen was measured using a PreSens Microx 4 fiber-optic oxygen meter fitted with a PSt7 oxygen microsensor (PreSens Precision Sensing GmbH, Regensburg, Germany). The sensor was calibrated according to the manufacturer instructions using a two-point calibration at 0 and 100 percent atmospheric saturation (% a.s.) in artificial seawater at 21°C. For veil passage measurements, a subculture of ST-3 from an ongoing enrichment incubation over sulfidic agarose was transferred to a shallow petri dish (3 cm diameter) and allowed to form a dynamic veil. The microsensor tip was positioned approximately 1 mm below the air-water interface using a micromanipulator and held stationary while the veil moved freely past the probe. Measurements were made at 1-second intervals across 7 independent recordings.

#### *Phototaxis experiments*

Custom chambers and mounting hardware for phototaxis experiments were designed and 3D-printed in black PLA to minimize internal light reflection. Each chamber was fitted with 2.5 by 2.5 cm glass coverslips sealed with aquarium silicone at both ends to allow light transmission. An LED flashlight with peak emission at 458 nm (ULTRAFIRE, Shenzhen, China) was used as the light source and mounted at each end of the chamber. To characterize the decrease in light intensity through the culture medium, peak irradiance was measured at the far end of 1, 2, 3, 5, 10, and 15 cm length chambers filled with the artificial seawater medium used for cultivation, using a calibrated spectrometer (HR-2XR500-25, calibrated using HL-3P-CAL light source; Ocean Optics) in absolute irradiance mode (Fig. S26). Five replicate measurements were taken at each length. Peak emission was at 458 nm at every chamber length, and peak irradiance at the 10 cm length used for the assays was 2,894 $\mu W/cm^2/nm$. Cultures were incubated at room temperature in the dark for two days prior to the experiment. For the 10 cm chamber, 60 mL of culture was added and the light source at one end was switched on while video was recorded from directly above with an iPhone X (Apple, Cupertino, California, iOS 16.7.10). The first source remained on for 5 min, after which it was switched off and the source at the opposite end was switched on for a further 10 min. The position of the active source is indicated in each video (Video S9). A negative control was recorded with the same chamber and setup, in which the chamber was imaged with with white light at the starting time point, held in darkness for 10 min, then imaged again with white light at the end time point, confirming that no directional movement occurred without a sustained directional stimulus (data not shown). All experiments were performed at ambient temperature in a dark room.

Videos (1920 x 1080 px, 30 fps) were accelerated 10x with the elapsed time burned in using ffmpeg (v6.1.1) (Video S9). The stills in Fig. 5E were taken from the same file at approximately 0, 5 and 15 min. For the kymograph (Fig. 5F), frames were extracted at 1 second intervals, converted to grayscale, and cropped to a fixed region covering the chamber interior between the coverslips. Intensity was averaged across the chamber width for each pixel column and binned into 200 segments (0.5 mm) along the chamber axis. Pixel intensity served as a proxy for cell density owing to the high reflectance of the intracellular sulfur granules. It also includes scattered light from the active source, whose position is indicated on the kymograph. The full kymograph was min–max scaled once across all frames and positions and clipped at the 0.5th and 99.5th percentiles for display. The single dark frame recorded during the switch between sources was replaced by the mean of its neighbors. Kymographs were generated in R (v4.4.2) with the png (v0.1.9) and ggplot2 (v4.0.3) packages.

#### *Gravitaxis experiments*

Thin-gap chambers were assembled from two 50 x 70 x 1 mm glass slides (Fisher Scientific) separated by a gasket cut from 1 mm thick natural black rubber sheet (McMaster-Carr, Elmhurst, Illinois) leaving one edge open. The assembly was clamped with two 3D-printed PLA clamps and M3 bolts. The open edge served as the sole source of oxygen. Chambers were filled with ST-3 culture sampled from dense plumes at approximately $1.0 \times 10^5$ cells per mL, determined by hemocytometer counts. All experiments were performed at ambient temperature (~21 °C) with no imposed thermal gradient. Chambers were recorded from directly in front with an iPhone X (Apple, iOS 16.7.10) at 60 frames per second under illumination from above using an AmScope (Irvine, California) gooseneck white LED light. Cells appear bright against the medium owing to the high reflectance of intracellular sulfur granules. Plume formation and dissipation were assessed qualitatively from the recordings.

For the kymograph in Fig. 5I, a chamber with developed plumes was recorded for 22 min, laid flat by hand at 2.5 min so that gravity was perpendicular to the chamber plane and the oxygen gradient, and stood upright again after 12.5 min. Frames were analyzed at 2 s intervals in Python (v3.13.5) with OpenCV (v5.0.0) after conversion with ffmpeg (v6.1.1). In each position the window was perspective-warped to a common rectangle with the open edge at the top, frames were normalized to a fixed patch of the illuminated background to cancel automatic exposure changes, and the plume signal was isolated from the background seen through the chamber with a white top-hat transform (7 mm square element after a 2 px Gaussian blur), averaged across the window width and binned into 120 depth bins (0.4 mm), omitting the 3 mm next to the bottom bar. Handling intervals (4 and 6 s) were excluded and filled from adjacent frames for display, and the kymograph was scaled between its 1st and 99.5th percentiles.

#### *Global distribution of Thiovulum lineages*

The environmental distribution of the three *Thiovulum* genus-level lineages (GTDB clades g__Thiovulum_A, g__Thiovulum_B, and g__Thiovulum_C) was assessed using Sandpiper (v2.1.1; https://sandpiper.qut.edu.au/), which provides SingleM-based community profiles for publicly available metagenomes deposited in the NCBI Sequence Read Archive (*90*). For each clade, the per-sample coverage table was retrieved, and the three tables were merged, retaining the clade assignment of every detection. All detections reported by Sandpiper were included, without abundance- or coverage-based filtering (n = 204; clade A = 74, B = 84, C = 46). For mapping, detections lacking geographic coordinates in the associated SRA/BioSample metadata were omitted (198 of 204 retained; clade A = 73, B = 83, C = 42), aggregated to unique sampling coordinates per clade, and plotted with point size scaled to the number of metagenomes recovered at each site. Data processing and visualization were performed in R (v4.4.2) using the rnaturalearth package.

#### *Use of artificial intelligence*

The large language model Claude (Anthropic, San Francisco, CA) was used in the preparation of this manuscript, accessed through the Claude application. The model versions were Claude Opus 5 and Claude Fable 5.2. Claude was used to improve and revise text, to improve code, and to check the bioenergetic calculations. Claude was not used to generate data, images, or figures. The work was done conversationally over several sessions, not with a single prompt. All text, calculations, code, and citations produced with Claude were reviewed and verified by the authors, who take full responsibility for the content of this article.

### **Data and materials availability**

The complete genome of Candidatus Thiovulum citatum ST-3 has been deposited in GenBank under accession [TBD], and the PacBio HiFi and Illumina sequencing reads in the Sequence Read Archive under BioProject [TBD]. The PacBio metagenome assembly is available through the JGI Integrated Microbial Genomes and Microbiomes system (IMG/M) under taxon ID 3300087495. Metagenome-assembled genomes of the co-occurring bacteria are available under BioProject [TBD]. The Python code used to analyze swimming speed data is available at https://github.com/georgeschaible/swimming-speed-pipeline. All other data are available in the main text or the supplementary materials. The ST-3 enrichment culture is available from the corresponding authors upon request.

### Acknowledgements


The MRL Shared Experimental Facilities are supported by the MRSEC Program of the NSF under Award No. DMR - 2308708; a member of the NSF-funded Materials Research Facilities Network (www.mrfn.org). We acknowledge the use of the NRI-MCDB Microscopy Facility and the STED Microscope supported by the NIH Shared Instrumentation Grant S10OD026792. The work (proposal: 10.46936/10.25585/60001074) conducted by the U.S. Department of Energy Joint Genome Institute (https://ror.org/04xm1d337), a DOE Office of Science User Facility, is supported by the Office of Science of the U.S. Department of Energy operated under Contract No. DE-AC02-05CH11231.


### Author contributions

GAS and JMV conceived the project. GAS designed and performed all experiments, including the enrichment and cultivation of ST-3, swimming speed measurements, aerotaxis, phototaxis, and gravitaxis experiments, oxygen microsensor profiling, electron and expansion microscopy, and membrane surface area quantification. OG provided insight on cultivation. EB assisted with light-sheet macroscope imaging. DN assisted with phototaxis experiments. TL assisted with cryopreservation. DMJ assisted with resin embedding for transmission electron microscopy. JPE assisted with Python scripts for analysis of swimming speed data. GAS processed metagenomic data and performed genome binning, circularization, and annotation. GS constructed phylogenies and determined species abundances from Illumina metagenomic data. GAS performed the bioenergetics calculations with input from FB. GAS performed all statistical analyses and made all figures. JMV and TW were responsible for funding. JMV supervised the project. GAS wrote the manuscript draft with guidance from JMV. The manuscript was then edited by all authors.

### Competing interests

The authors declare no competing interests.

### Declaration of AI in scientific writing

During the preparation of this work the authors used Claude Opus 5 and Claude Fable 5.2 (Anthropic, San Francisco, CA) to assist with improving code, text, and calculations. After using this tool/service, the authors reviewed and edited the content as needed and took full responsibility for the content of the published article.


### Video Legends

**Video S1**. Single-cell tracking of the *Ca*. Thiovulum citatum ST-3 trajectory with the highest instantaneous speed. Brightfield video microscopy of an individual ST-3 cell reaching a maximum instantaneous speed of 1,861 $\mu m\ s^{-1}$ (Table S3). The trajectory is overlaid on the brightfield image and the frame number, elapsed time, and instantaneous speed are displayed throughout the track. The adjacent panel plots instantaneous speed in $\mu m\ s^{-1}$ against frame interval along the track.

**Video S2**. Emergent collective behavior of *Ca*. Thiovulum citatum ST-3 in a laboratory microcosm. Paired time lapse recordings of the same microcosm viewed from above and from the side, containing sediment and overlying water from the University of California, Santa Barbara campus lagoon from which ST-3 was enriched. The water column was homogenized immediately before recording. Over 31 minutes cells reorganize into veils at the oxic-anoxic interface and initiate bioconvection. Elapsed time in minutes and seconds is displayed in the upper right corner of each view.

**Video S3**. Three-dimensional architecture of a *Ca*. Thiovulum citatum ST-3 veil imaged by light sheet macroscopy. Volumetric scan through an ST-3 culture in which the redox indicator resazurin fluoresces pink in oxygenated water and cells appear in white and green. The folded topology of the veil is resolved through the depth of the culture.

**Video S4**. Collective structures form in response to oxygen depletion. Ten minute time lapse of *Ca*. Thiovulum citatum ST-3 in a Petri dish. Cells are initially distributed evenly throughout fully oxic medium. At the five minute mark sodium dithionite is added to a final concentration of 1 mM to scavenge oxygen, and collective structures emerge within seconds at the newly formed oxic-anoxic interfaces.

**Video S5**. Oxygenated water is continuously redistributed in an established culture. Time lapse viewed from above of a *Ca*. Thiovulum citatum ST-3 culture over 8 minutes and 40 seconds. The redox indicator resazurin fluoresces pink in oxygenated water. The culture remains in constant motion, and the distribution of oxygenated water shifts continuously with the collectively swimming cells.

**Video S6**. Cells track the oxygen gradient within collective structures. Time lapse image stack of *Ca*. Thiovulum citatum ST-3 collective structures acquired on a Leica DMi8 microscope. The left panel shows the brightfield channel in which individual cells appear as black points against a white background. The center panel shows resazurin fluorescence in yellow acquired with a RHOD filter set, marking oxygenated water. The right panel shows the overlay of both channels with elapsed time in minutes and seconds displayed in the upper right corner.

**Video S7**. Oxygen dynamics recorded as a veil passes an oxygen microsensor. The left panel shows a color recording of a *Ca*. Thiovulum citatum ST-3 veil in a Petri dish in which individual swimming cells appear as white points. The tip of the oxygen microsensor extends into the field of view from the supporting needle and is visible as a white orb at which oxygen is measured. The right panel shows the simultaneous oxygen trace in percent atmospheric saturation plotted against elapsed time in minutes. Oxygen rises as the veil departs from the sensor and declines as the veil returns.

**Video S8**. Oxygen dynamics recorded as a veil passes an oxygen microsensor, replicate recording. Panels, annotations, and acquisition settings are as described for Video S7.

**Video S9**. Negative phototaxis reorients collective structures. Time lapse of *Ca*. Thiovulum citatum ST-3 in a 10 cm long chamber illuminated unidirectionally from the left with a 458 nm light, indicated by the yellow label. Cells migrate to the right side of the chamber away from the light. At the five minute mark the left source is switched off and the right source is switched on, and the collective structure migrates to the opposite side. Elapsed time in minutes and seconds is displayed in the upper left corner.

**Video S10**. Bioconvection in a vertical chamber. Time lapse of *Ca*. Thiovulum citatum ST-3 in a thin chamber oriented with gravity parallel to the direction of oxygen diffusion. Oxygen enters from the open top of the chamber. Distinct plumes of cells descend from the upper surface to the base of the chamber, while clouds of cells swim upward toward the oxygenated surface, establishing sustained bioconvective circulation. Elapsed time in minutes and seconds is displayed in the upper left corner.

**Video S11**. Bioconvection is absent when gravity is perpendicular to the oxygen gradient. Magnified real-time recording of the chamber shown in Video S10, oriented horizontally with gravity perpendicular to the direction of oxygen diffusion. Cells swim throughout the chamber and no bioconvective structures form. A persistent band of cells forms within the liquid, consistent with continued aerotaxis along the oxygen gradient extending from the opening.

**Video S12**. Reversible loss of bioconvection with chamber reorientation. Time lapse of *Ca*. Thiovulum citatum ST-3 in a chamber that begins upright with active bioconvection. At 2 minutes and 30 seconds the chamber is tilted onto its side so that gravity is perpendicular to the length of the chamber, and the bioconvective structures disappear as cells accumulate at the opening. Returning the chamber to vertical (15 minutes) restores bioconvection. Elapsed time in minutes and seconds is displayed in the upper left corner.
